# Naturally occurring defective viral genomes of H5N1 avian influenza are highly diverse and encode signatures of host origins

**DOI:** 10.64898/2026.12.08.772091

**Authors:** Rowan Green, Praneeth Gangavarapu, Kristian G. Andersen, Samuel L. Díaz-Muñoz, Asher Leeks, Andrew L. Routh

## Abstract

Viral replication requires gene products that can be shared among multiple coinfecting viral genomes. In viral infections, including Influenza A virus (IAV), defective viral genomes (DVGs) emerge as a component of the intrahost diversity and can interfere with viral replication cycles and modulate innate immune responses. However, our knowledge of DVGs is almost exclusively from laboratory infections in a narrow range of viral genotypes and hosts. To study DVGs in natural infections, we analysed 10,704 public Next-Generation Sequencing datasets from the current H5N1 avian influenza panzootic. We discovered deletion-containing DVGs (DelVGs) in 99.85% of samples, with a total of >213,920 unique DelVGs found across the cohort, which accumulated differently according to viral genotype and host taxonomy. Our findings suggest that evolutionary conflict is pervasive, shaping H5N1 infections in a host- and genotype-specific manner, revealing a treasure trove of natural diversity for understanding influenza transmission, pathogenesis, and host origins.

## Introduction

Rapid evolution underpins the pandemic threat posed by viruses. Viral evolution can in turn depend on virus-virus interactions occurring at the molecular level within coinfected cells^1,2^. For example, interactions among minority variants can lead to new collective viral phenotypes, such as improved cell attachment through phenotype mixing in Influenza A virus^3^, or collective fusogenicity proteins that allow measles virus to infect neurons, causing lethal subacute sclerosing panencephalitis (SSPE)^4^. By enabling trans-acting gene products to be shared among coinfecting viruses, within-cell interactions can also enable otherwise defective viral mutants to persist through complementation by wildtype viruses. In particular, Defective Viral Genomes (DVGs) are formed from large-effect mutations such as large deletions or genomic rearrangements that create phenotypically distinct viral lineages with non-standard viral genome organisation. DVGs are formed *in vitro* in almost all known viruses and can encode novel phenotypes with wide-ranging consequences for viral infections, including host immune stimulation, suppression of viral load, and the expression of novel protein products^5,6^.

DVGs can come with the cost of evolutionary conflict. Defective Interfering genomes (DIs) are a special class of DVG that out-compete wild-type genomes for limited cellular resources in coinfected cells, interfering with the accumulation of the wild-type virus^7^. DIs’ fitness advantage therefore stems from evolutionary conflict within a viral infection, making DIs a type of evolutionary cheat^8^. Unlike the wildtype virus or most minority variants, natural selection drives DIs not to better infect host cells, but to better exploit shared resources provided by wildtype viruses^9–12^.

Evolutionary conflict through DIs emerges commonly *in vitro*, with far-reaching consequences for how we understand viral populations. DIs were first noted in the 1940s, when periodic fluctuations in influenza virus titres were noticed, caused by DIs formed by large deletions in the polymerase segments^13^. Subsequently, DIs have been identified in most known animal and plant viruses, presenting a persistent problem for industrial applications such as vaccine manufacturing because they can spread from rarity to dominate viral populations within just a few passages^5^. Clinically, influenza variants that produce Dis at a higher rate have been associated with less severe infections^14^, while higher DI loads earlier in infections are associated with less severe clinical outcomes in respiratory syncytial virus^15^. More recently, DIs have drawn growing interest as a novel therapeutic avenue known as therapeutic interfering particles (TIPs), which have now shown efficacy *in vivo* in at least ten different viruses including influenza A virus^16–20^.

However, existing knowledge of DI biology comes primarily from laboratory infections. In contrast, the role of DIs and other DVGs in natural infections is unclear. Due to their ubiquity and potency *in vitro* and *in vivo*, DIs could play an important role in the pathology, disease progression, and evolution of natural infections. Moreover, natural infections offer a tremendous novel resource for studying defective viruses. The broad range of host backgrounds and genotypes offers new avenues to discovering therapeutic candidates, while offering new insights into aspects of viral biology that are difficult to ascertain from laboratory work, such as viral replication and packaging requirements^21^. More fundamentally, DI prevalence suggests that evolutionary conflict shapes the genetic make-up of natural viral infections.

We developed a computational pipeline for detecting DVGs (FluDVG) and deployed it across 10,704 publicly available sequenced infections from the ongoing H5N1 avian influenza panzootic^22,23^. This dataset spans multiple genotypes of H5N1 influenza virus, including subtypes B3.13 and D1.1, plus numerous different host taxa including cattle, poultry, wild birds, and peridomestic animals. We comprehensively detected DVGs throughout the cohort, characterising DVG abundance and diversity across different H5N1 genotypes and host taxa, as well as influenza genome features associated with DVG formation. Overall, our results provide the first large-scale analysis of the defective component of natural viral populations across multiple host species and viral genetic backgrounds.

## Results

### FluDVG pipeline efficiently characterizes DelVGs in NGS cohorts

To study DVGs in large NGS databases, we built an analysis pipeline (FluDVG) that detects and quantifies a wide range of possible non-standard viral genomes (**Fig. 1**). FluDVG detects DVGs using Virus Recombination Mapper (*ViReMa*)^24–26^. *ViReMa* is a gapped-alignment pipeline previously validated for quantifying Defective Viral Genomes (DVGs) in virus NGS datasets, including for influenza virus^27^. We analysed 10,704 NGS short-read sequenced infections of H5N1 avian influenza clade 2.3.4.4b collected by the USDA between June 2023 and September 2025^23^, deposited in NCBI Sequence Read Archive (SRA) and curated by the FluSRA repository (https://github.com/andersen-lab/flusra) (**Fig. 1**). Viral samples were prepared for short-read, paired-end, unstranded Next-Generation Sequencing (NGS) using established protocols with primers targeting the conserved terminal untranslated 3’/5’ regions of each segment and undergoing 31 cycles of PCR amplification^28^. These data thus primarily reflect viral genomic RNA rather than cellular viral mRNA. This cohort includes a broad range of hosts, including samples obtained from dairy cattle, poultry, wildlife, and in multiple environments across agricultural, domestic and wild settings^23,29^ (**Fig 1B**), and substantial viral genetic diversity that tracks H5N1’s ongoing evolution in mammals, including lineages B3.13, D1.1 & D1.3^22^ (**Fig 1A, SFig1**).

**Figure 1:**
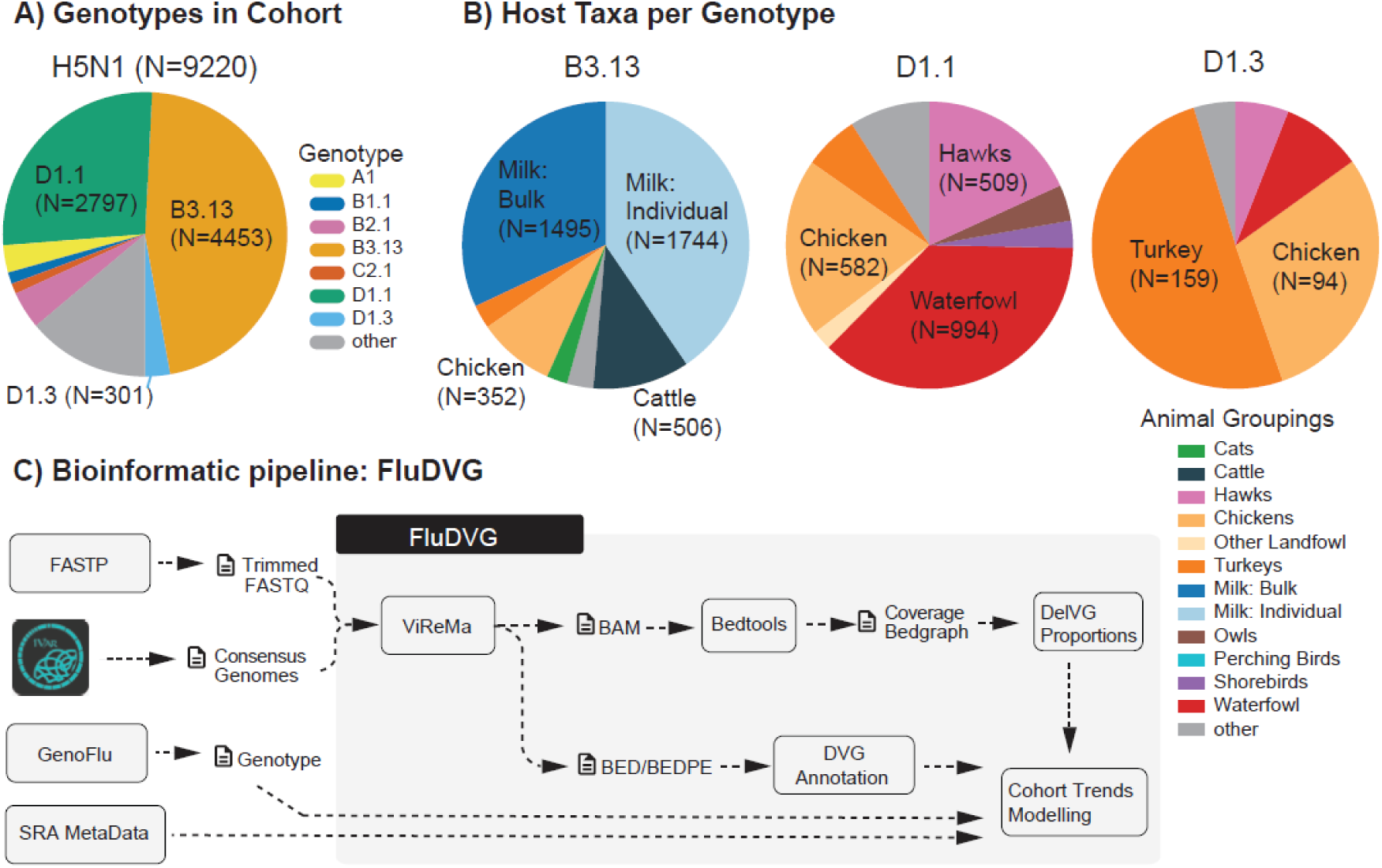
Overview of Cohort and FluDVG pipeline: **A)** Viral genotypes present in the cohort: 9220 samples of H5N1 (with read depth >100x in each segment), sequenced by targeted NGS and deposited in NCBI SRA. **B)** Host taxa are displayed for each of the three most frequent genotypes. **C)** Overview of the FluDVG analysis pipeline. Adaptor/quality filtered FASTQ files and consensus viral genomes were provided by iVar as part of the FluSRA pipeline. H5N1 genotyping was performed by Genoflu. Additional sample metadata were obtained from the NCBI SRA sample tables. FluDVG runs Virus Recombination Mapper (ViReMa) for each sample and generates numerous output BED/BAM files. These are curated and compiled by FluDVG to provide an output report and supporting files of the entire cohort.

FluDVG collates genotypic information provided by FluSRA and GenoFlu^30^ and reports intrahost diversity including intrahost single nucleotide variants (iSNVs), micro insertions and deletions (uInDels) and both inter- and intra-segment recombination events found in single NGS reads that characterize DVGs, including Deletion-type DVGs (DelVGs), and copy-back DVGs (cpDVGs). Combined with host and sample metadata, these data can reveal the natural diversity, distributions and abundance of DVGs in natural influenza virus infections in large cohorts (**Fig 1C**). The bioinformatic pipeline for all 10,704 samples from raw FASTQ data to a final curated report ready for downstream analyses took <2 days compute time on a standard high-performance workstation. A collated output report is in **SData 1** and all scripts and pipelines are available at (https://github.com/andrewrouth/FluDVG_H5N1_2026).

In our downstream analyses, to ensure that we only included samples with high sequencing quality and sufficient coverage to detect low frequency variants, we excluded samples with <100x average read depth in ≥1 segment, retaining 9220 samples (>86%) from the total cohort (**Fig 1**, **SFigs 2** and **3**). To assess the false positive rate of DelVG detection we reanalyzed a prior study of H1N1 rescued from DVG-free plasmid controls using 25 PCR cycles for library amplification^27^. We identified no individual deletion events supported by >2 reads when using the same ViReMa pipeline and parameters as used by FluDVG (**SData 2**). We therefore applied a conservative filter to remove potential false positives by removing all DVGs supported by <5 reads. To exclude small structural variants, we retained only DelVGs that deleted at least 30 nucleotides^31^. We estimate DVG abundance at 3 scales; per unique DVG sequence, per segment and per sample. Abundance of each unique DVG in each sample (Junction Frequency or ‘JFreq’) was calculated by normalising the number of junction mapping reads to the number of reads mapping to the entire segment^32,33^.

### H5N1 DelVGs are diverse and consistent with known Defective Interfering Genomes

With FluDVG, we identified at least 213,920 unique DelVGs across the entire cohort. DelVGs were by far the most abundant type of DVG accounting for 87% of total DVG abundance (**Fig 2A**). DelVGs were found primarily in the three polymerase segments (PB1, PB2 and PA) with deletions that removed >75% of the coding region accounting for 66.8% of total DelVG abundance, rising to 76% DelVG abundance among high frequency deletions (JFreq>100) (**Fig. 2B, SFig. 4** and **5**). This pattern is highly consistent with sequencing from *in vitro* influenza infections dominated by defective interfering genomes^6,14,16,27,34–38^ and is not consistent with PCR-amplified DVG-free influenza segments transcribed *in vitro* (**SData 2**).

**Figure 2:**
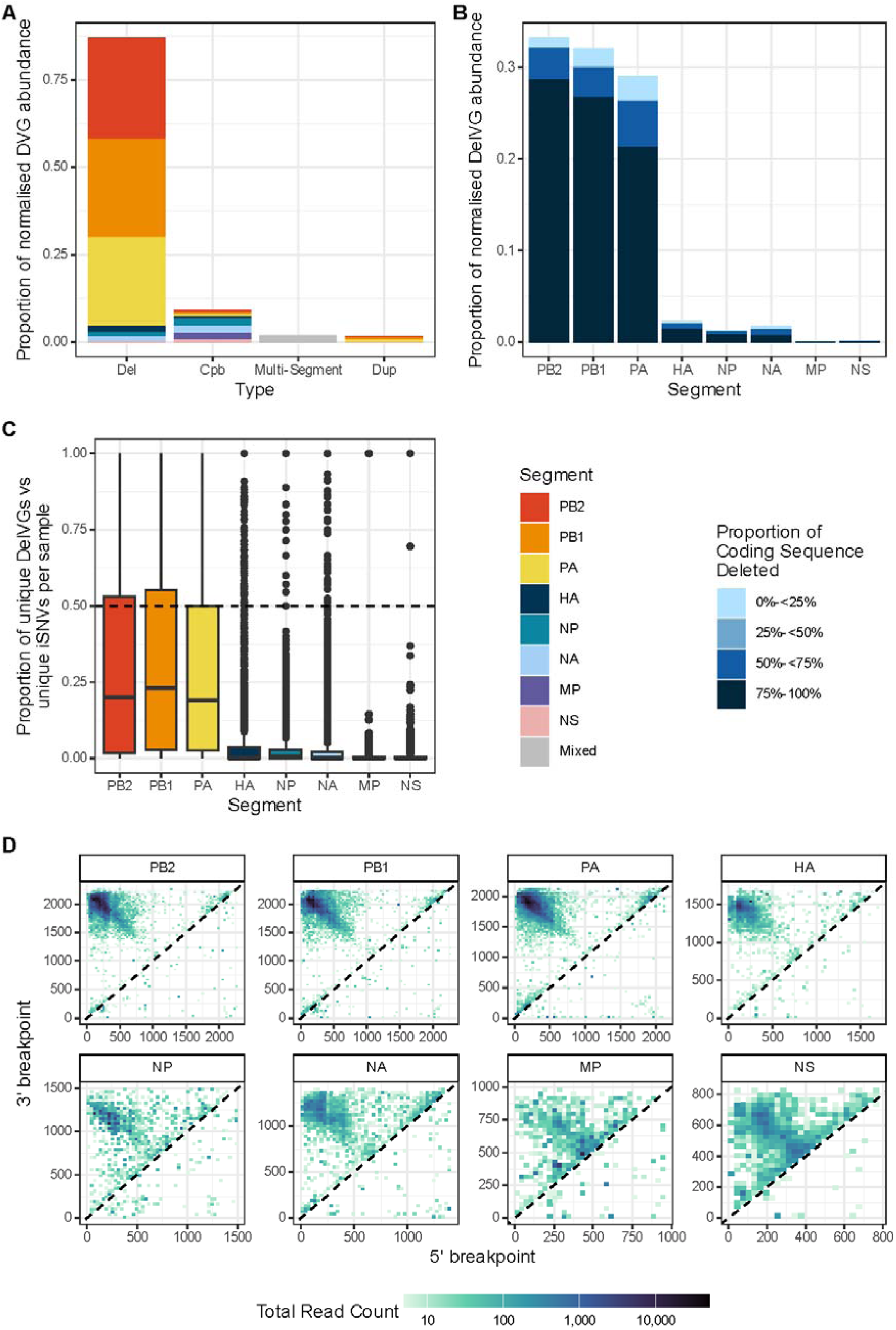
The abundance of defective viral genomes (DVGs), deletion-containing viral genomes (DelVGs) and genetic variants across the H5N1 epizootic. A) DVG abundance. The proportion of total DVG abundance made up by >30bp deletions (Del), copyback DVGs (Cpb), multi-segment recombination events and >30bp duplications (Dup). Bars are coloured by genome segment. Total DVG abundance is the sum of JFreq values for all DVGs identified in all samples. **B) DelVG abundance.** The proportion of total DelVG abundance is shown by segment and coloured by the proportion of the coding sequence deleted. Genome segments are ordered on the x-axis from longest to shortest. Abundances for all individual DelVGs as a function of deletion size are shown in **Fig.S4**. **C) DelVG vs intrahost single nucleotide variant (iSNV) diversity.** DelVG proportion among variants per sample per segment (N unique DelVGs / (N unique DelVGs + N unique iSNVs)). Unique DelVGs outnumbered iSNVs in 26, 28 & 24% of samples for the polymerase segments PB2, PB1 & PA respectively. This is a conservative estimate as DelVG detection and false positive rates are both lower than for iSNVs. Panel C uses a >5 read depth cutoff for both iSNVs and DelVGs: results for >2, 5, 10 & 20 read cutoffs are also shown in **SFig 5. D) DelVG breakpoints.** Heatmap showing 5’ and 3’ breakpoints, relative to the positive-sense antigenome, for all identified deletions (upper left) and switch-backs/insertions (lower right) in each segment. Colour indicates total read count across all samples within each 30bp window. Note log-transformed colour scale. Recombination events found in linkage, at least one read supports >1 event, are filtered out of panel 2D on a per sample basis. **SFig 7** shows all linked and unlinked recombination events. In panels A, B & D, DVGs or DelVGs are subset for those supported by >4 reads. Data underlying this figure can be found in **SData 3**

DelVGs in the polymerase segments comprised a substantial fraction of the total viral genetic diversity within hosts, with the polymerase segments containing more unique DelVGs than iSNVs in 25% of all samples (**Fig. 2C, SFig. 6**). The junction breakpoints of all detected DelVGs are shown in heatmaps (**Fig 2D, SFig. 7**), revealing clear enrichment at the 5’ and 3’ ends of genomic segments, consistent with the properties of known DIs of H1N1^27^. The trends along the x=-y axis seen in PB1, PB2 and PA are consistent with mechanisms of template switching across the major groove of viral RNP complexes for each segment or with positive selection for maintenance of equal sized sections of the 3’ and 5’ terminal regions^36^.

### 5’ Uracil and micro-homology are enriched at DelVGs junctions, with breakpoint motifs differing between host groups

To investigate whether features of the influenza genome influenced DelVG accumulation, we tested whether specific bases were enriched or depleted at deletion junctions. We calculated the frequency of each base 10 nucleotides upstream and downstream of all DelVG breakpoints across all samples (**SFigs 8-13**). Uracil bases were enriched by 1.4x and 1.3x at 1 and 2nts upstream and depleted 0.6x at 1nt downstream (**Fig. 3A**). We also found substantial variation in base composition at breakpoints between host groups, with these differences being greatest within 2 bases of the breakpoint (**Fig. 3 B,C**). For example, within DelVGs of PB1 formed from D1.1 virus, guanines were the most prevalent base found 1nt upstream of 3’ recombination junctions in waterfowl (1.6x enrichment over expected); in contrast guanines were substantially depleted (3.7x depletion) at the same site in samples obtained from domestic cats (**Fig. 3B**). Segment, virus genotype and 5’ vs 3’ junctions also have significant effects on breakpoint motifs (**SFig 14**). DelVGs with microhomology at the 5’ and 3’ breakpoints were substantially overrepresented (**SFig 15**), as we’ve previously observed in DelVGs of other RNA viruses^32,39^. In contrast, we found no evidence that DelVGs preferentially maintained intact open reading frames, consistent with prior studies in IAV^36^, in all but the NP and MP segments (**SFigs 16,17**).

**Figure 3:**
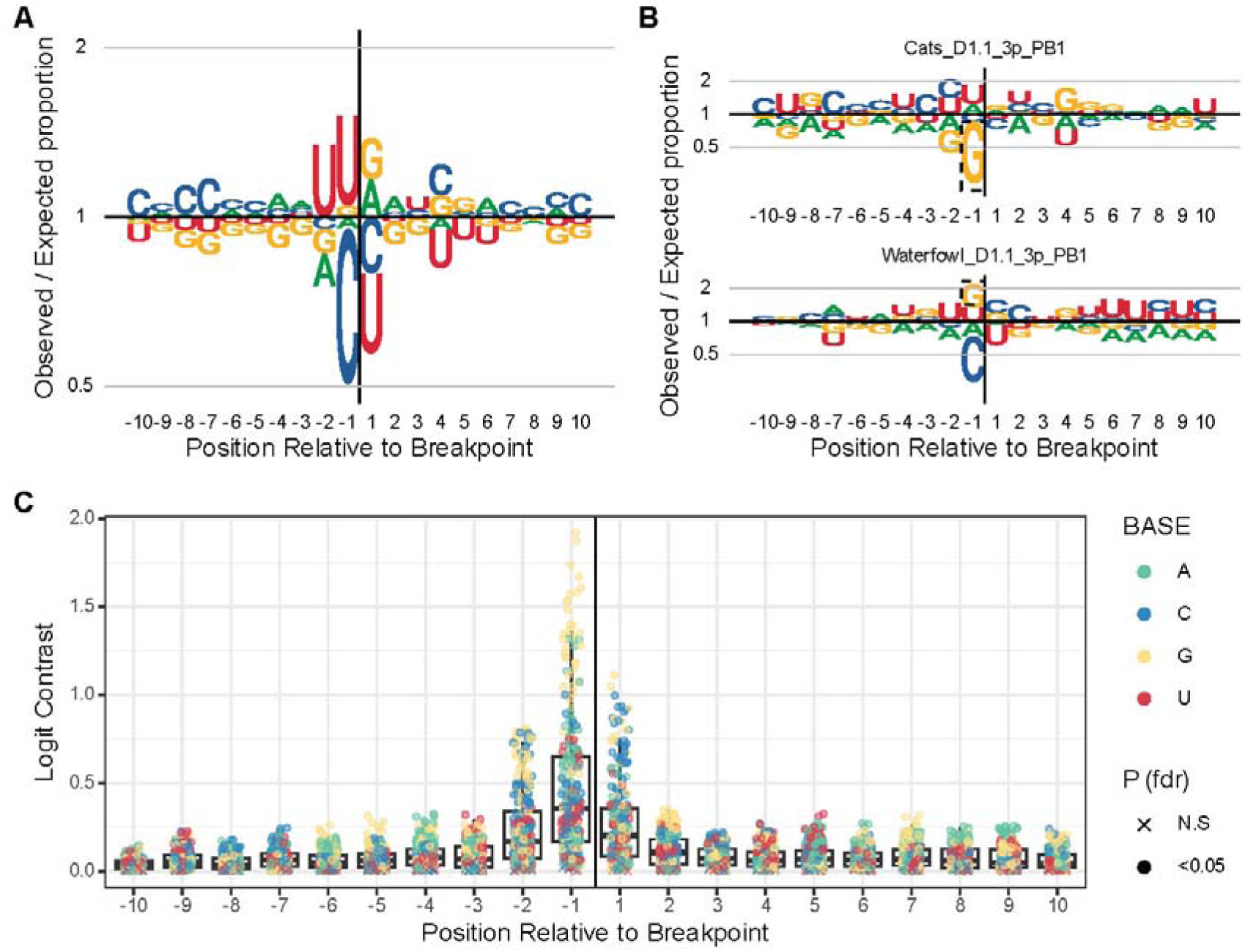
Nucleotide enrichment at DelVG breakpoints. **A)** Enrichment for each base within 10nts of polymerase DelVG breakpoints across all host/segment/virus groups in which >100 DelVG events were found. Sequences are shown as in the positive sense antigenome. Only virus genotypes D1.1, B3.13 and D1.3 are included. Total number of events = 812,796. Enrichment is relative to average nucleotide content across PA, PB1 and PB2. **B)** Example of a host vs host contrast in breakpoint motifs. Nucleotide enrichment around 3’ PB1 DelVG breakpoints in D1.1 samples is shown for cats (top) and waterfowl (bottom). At 1nt upstream of a DelVG breakpoint, Gs are depleted in cats but enriched in waterfowl. Accounting for effects of segment, virus genotype and 5’ vs 3’ junctions we find that waterfowl DelVGs are >4x more likely to have a G at 1nt upstream than cats (logit contrast = -1.92, Std.Err = 0.015, z ratio = -128, *P* < 0.001, Statistical Model 5C). **C)** For each base we constructed a separate binomial model accounting for the effects of host, segment, virus genotype and 5’ vs 3’ junctions on breakpoint motifs. Within each model we carried out all host v host contrasts at each position, 12 host groups were included totalling 66 contrasts per base per position, *P* values were jointly fdr-corrected across all 4 models. Significant contrasts are shown by circles and non-significant contrasts by crosses, contrasts are coloured by the base being compared. Boxplots show the distribution of host vs host contrast magnitudes at each position. Greater between host differences in breakpoint motifs are found within 2nts of the breakpoint. Larger logit-scale contrasts in G and C may result from their low frequency in the genome. Data underlying this figure can be found in **SData 3.**

### Total DelVG Abundance was Substantial and Variable Across Individual Samples

We next calculated the ratio of all DelVGs to full-length genomes within each individual sample to provide an estimate of DelVG abundance or ‘defectiveness’ in each sample (**SFig 18**). We developed both ‘raw’ and ‘adjusted’ DVG abundance metrics normalising DVG read counts either to wildtype reads at the deleted locus or to read depth in the NS segment respectively. Normalising DelVG read depth to the sequencing depth of the shorter NS segment, which is of similar length to the majority of DelVGs in the polymerase segments detected in this cohort, is a conservative way to control for over-representation of shorter cDNA fragments due to PCR amplification bias. The adjusted DVG abundance metric also accounts for the limit of sensitivity in ViReMa introduced by seed length parameter selection (see **Methods**). Here, we report the more conservative ‘adjusted’ measure throughout.

We found DelVGs at >10% estimated abundance in 34% of samples and DelVGs at >3% estimated abundance in 61% of samples (**Fig. 4A**). Furthermore, the defectiveness of each of the PB1, PB2 and PA segments were highly positively correlated within individual isolates (Pearson >0.8, **SFig 19**). DelVG abundance varied widely between hosts and viral groups with the proportion of samples exceeding 10% DelVG abundance varying from 10-86% among all viral genotypes and host taxonomic groups with >30 samples (**Fig S20**). In a substantial minority of samples, DelVGs outnumbered wild-type genomes (Raw: 49.3% of the samples, 95% CI 48.3-50.3%; Adjusted: 6.6% of infections, 95% CI 6.1-7.1%). We found that rank order comparisons among different host/genotype combinations were consistently preserved between raw and adjusted estimates (**Fig. 4B, SFig 21**).

**Figure 4:**
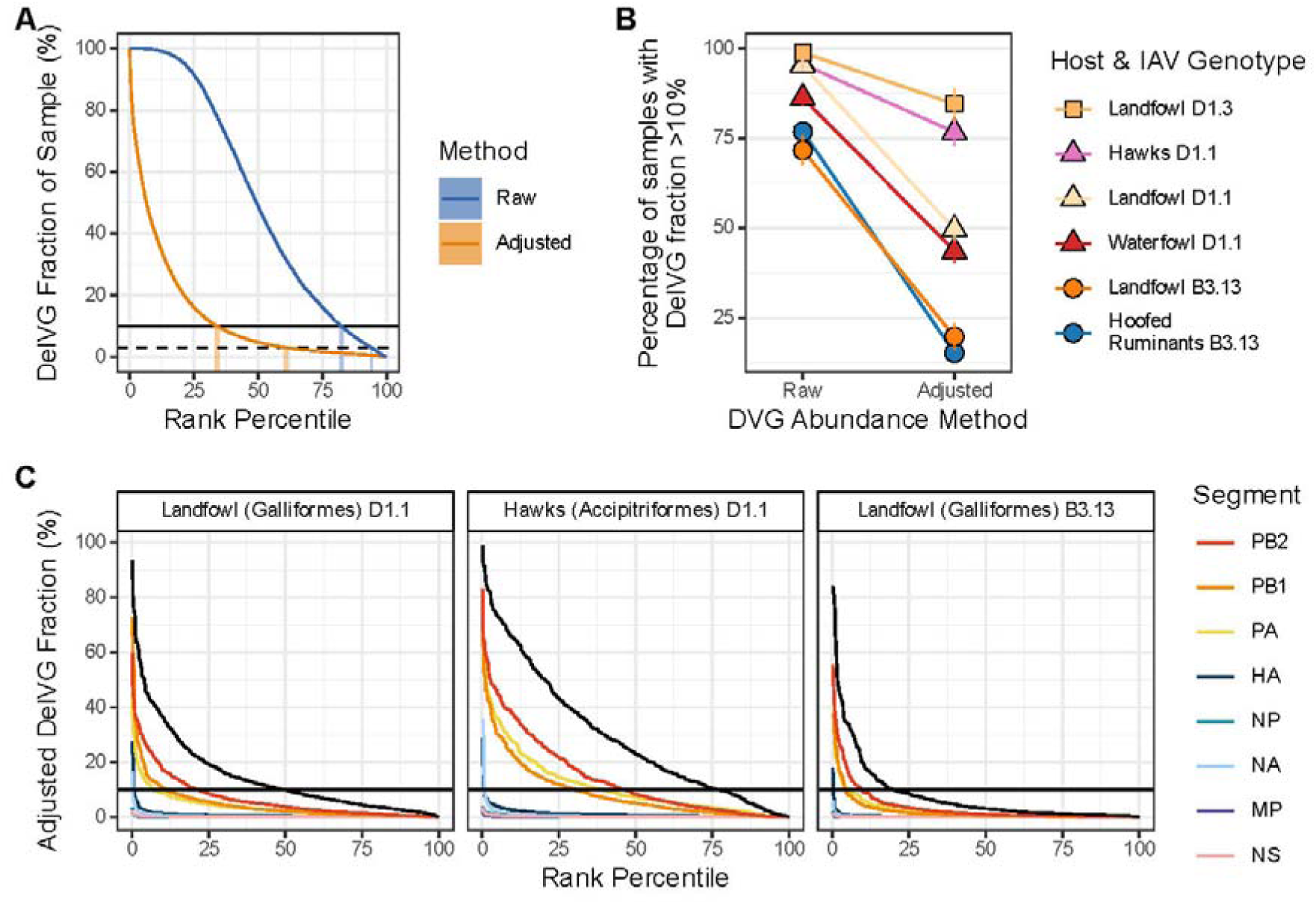
DelVG abundances within individual avian influenza infections. In panels A and C samples are ranked by DelVG abundance (x-axis) with DVG abundance (%) given on the y-axis. In panel A total DelVG abundance is shown while in panel C segment-level DelVG abundance is shown by coloured lines alongside total DelVG abundance in black. **A) Total DelVG abundances across all samples** (N = 9,220) are shown as calculated by 2 methods: Raw (blue) and Adjusted (orange). Horizontal lines mark 3% and 10% DelVG abundance. For each method the proportion of samples in which DVG abundance exceeds 3% and 10% is shown as a coloured rectangle on the x-axis representing the 95% confidence interval. **B) Consistency in the rank order of DelVG abundances across methods** is illustrated by plotting the proportion of samples in which DelVG abundance exceeds 10% (y-axis) as estimated by each method (x-axis) for the 6 largest host/virus groups. Colours indicate the sample group with Hoofed Ruminants (Bovidae) B3.13 samples shown in blue (N=3,735), Waterfowl (Anseriformes) D1.1 in red (N=985), Landfowl (Galliformes) D1.1, B3.13 and D1.3 in beige, dark orange and pale orange respectively (N=830, 462, 253) and Hawks (Accipitriformes) D1.1 in pink (N=506). Shapes indicate viral lineage with circles for B3.13, triangles for D1.1 and squares for D1.3. Error bars show 95% confidence intervals. **C) DelVG abundance varies by segment within each host/virus group.** DelVG abundance for each segment within each sample is shown for Landfowl (Galliformes) B3.13 and D1.1 and Hawks (Accipitriformes) D1.1. The x-axis value at which each coloured line crosses the horizontal black line indicates the proportion of samples in which >10% of genomes for the given segment carry deletions of >30bp. Segments are shown from longest to shortest with colours matching those in **Fig 2A,C**. Total DelVG abundance is shown in black. Samples are ranked on the x-axis independently for each segment. All confidence intervals across all panels are calculated with 10^4^ bootstrap replicates (see methods). Data underlying this figure can be found in **SData 3.**

### DelVG Abundance Depends on Viral Genotype and Host Taxonomy

We next estimated the magnitude and significance of the apparent differences in DelVG abundance between host groups and viral taxonomy. We fitted a beta regression to test the effect of virus genotype, host group, and their interaction on differences in mean DelVG abundance, among all host groups for which >1 sample was collected for both viral genotypes B3.13 and D1.1. Both host taxonomy and viral genotype influenced DelVG abundance (beta regression model: x²_8 & 1_ = 425 & 119, *P* <0.001, see **Supplementary Stats, SFig 22**). DelVG abundance further depended on the specific host/genotype combination, indicated by the presence of a significant statistical interaction (x²_8_ = 47, *P* <0.001). The D1.1 influenza lineage typically had higher DelVG abundances than B3.13: D1.1 infections were 8.4% more DelVG-rich than B3.13 infections in waterfowl (95% CI: 6.3 – 10.7%) and 6.3% more in landfowl (95% CI: 5.2 -7.4%) (**Fig. 5C**). Among host groups, cats and canids typically had higher DelVG abundances than other host groups for both genotypes, while waterfowl typically had lower DelVG abundances than other host groups (**Fig. 5B**). We find the same overall pattern, and the same directions of comparisons, when using the non-adjusted DelVG abundance estimates: host and virus contrasts maintaining the direction of effect in 73/81 contrasts (**Fig. 5D,E**). DelVG abundance again varies significantly with host group, viral lineage and their interaction (see **Supplementary Stats**).

**Figure 5:**
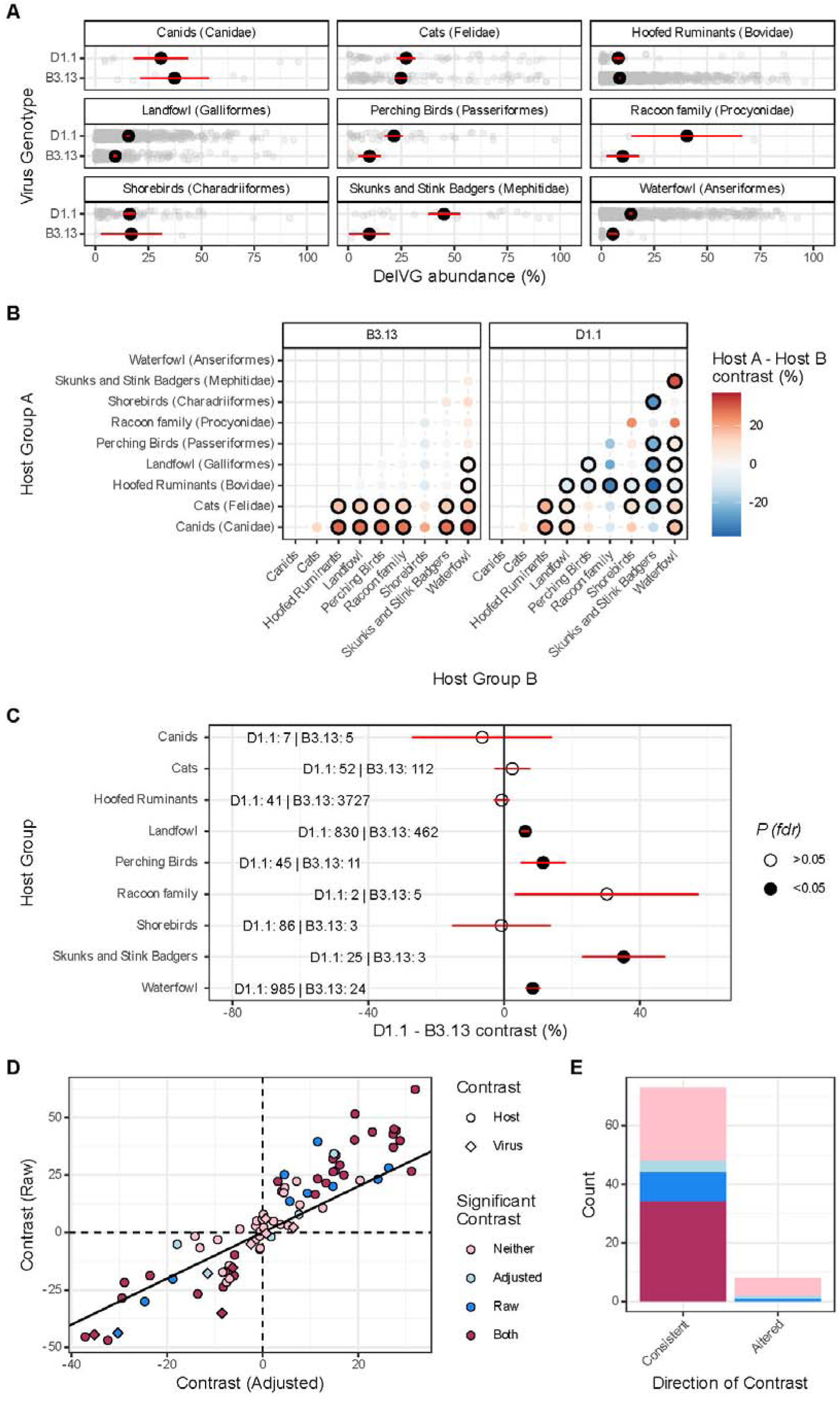
DelVG abundances across host groups and viral genotypes. Coefficients and contrasts in all panels are fitted by beta-regression as DelVG abundance values are bounded between 0-100%, model details and all coefficients and contrast values can be found in the Supplementary Statistics, fit of model to data is shown in **SFig 22**. Adjusted DelVG abundance values are used in panels A-C. **A) DelVG abundance for individual samples** are shown by faded grey points, with fitted mean and 95% CI of the mean shown by black circles and red bars respectively. **B) Host vs host contrasts in DelVG abundance.** Each point is coloured by the difference in mean DelVG abundance between host group A (y-axis) and host group B (x-axis). Red points indicate that host group A has higher DelVG abundance while blue points indicate that host group B has higher DelVG abundance. Statistically significant comparisons are indicated by black borders (fdr-adjusted *P* < .05). **C) Virus vs virus contrasts in DelVG abundance.** For each host group the difference between DelVG abundance in D1.1 samples vs B3.13 samples is shown, with the number of samples from each genotype given on the lefthand-side (D1.1 | B3.13). The vertical line at x=0 indicates no difference, with points to the right showing DelVG abundance to be higher in D1.1 samples and vice versa. Filled points indicate a statistically significant comparison (fdr-adjusted *P* < .05). **D) Host and Virus contrasts are insensitive to DelVG abundance method.** For each host vs host (circles) or virus vs virus (diamonds) contrast the values fitted using Adjusted DelVG abundances (x-axis) are plotted against the same contrast using Raw DelVG abundances (y-axis). Points falling in the top right or bottom left quadrant show comparisons for which the direction of the contrast is the same for both DelVG abundance methods. The solid black line shows a 1:1, X=Y, relationship. **E) Contrasts are largely in the same direction regardless of adjustment method.** Barplot shows the number of contrasts for which the direction is consistent vs altered. As with the shapes in panel D, bars are coloured by whether this comparison is significant under neither adjustment method (light pink), Adjusted only (light blue), Raw only (blue) or both adjustment methods (dark pink). Data underlying this figure can be found in **SData 3.**

### DelVGs accumulate in different segments across viral genotypes and host taxonomy

We then tested whether different host/virus combinations led to DelVG populations dominated by deletions in different genome segments. Using a multinomial model, we revealed consistent and significant differences among both viral genotypes and hosts in the most defective genome segment (LR x²_56 & 49_ = 498 and 1455, P<0.001, see **Supplementary Stats, SFigs. 23** and **24**). In particular, D1.3 infections were very rarely most defective in segment PA while B3.13 infections were equally likely to be most defective in any polymerase segment. Illustrating this, of 462 landfowl infected by B3.13, DelVGs of PA dominated in 145 samples while only 3 of 253 landfowl infected by D1.3 were dominated by DelVGs of PA (fitted odds ratio = 40.3, z ratio = 6.3, *P* < 0.001). Between-host differences were also substantial. For example, PB2 was rarely the most defective segment in hoofed ruminants infected by B3.13 (7%, 95% CI: 6.2-7.9%), whereas for landfowl infected by B3.13 this probability was 58% (95% CI: 52.9-62.1%; fitted odds ratio = 0.06, z ratio = -25.9, *P* < 0.001).

### Different host taxonomic groups and viral genotypes had distinct DelVG communities

We next compared the communities of specific DelVG sequences within each host/genotype combination. Across all samples, we found clear separation among viral genotypes and host groups via uniform manifold approximation (UMAP) of large sparse matrices enumerating read counts for all DelVGs species across the entire cohort and when subsetted to only B3.13, D1.1 or D1.3 genotypes or to only chickens (**SFig. 25**).

To test whether this separation was driven by specific DelVGs, we next conducted pairwise comparisons (Mann-Whitney U) of the individual frequencies of specific DelVG sequences found in different host/genotype combinations, which revealed hundreds of specific DelVGs enriched in different host/genotype groups (**SData 4**). Within the three viral genotypes that most commonly infect chickens, we found >100 specific DelVGs that were >1.5x and significantly (Mann-Whitney U padj<0.05) over-represented in specific genotypes (B3.13_vs_D1.1 = 32; B3.13_vs_D1.3 = 36, D1.1_vs_D1.3 = 48, **Fig 6 A,B**). The vast majority of over-represented DelVGs were in the polymerase segments (PB1, PB2 and PA) while none were identified in NA, MP or NS. Among the top three most enriched DelVGs, all DelVGs more highly represented in one host/genotype combination were also more likely to be detected in that combination (**Fig. 6C**). For example, the DelVG “205-210^2003-2008” in PB1 (D1.1 vs B3.13 fold change = 11.0, MWU padj=2.03e-12) was detected in 9.6% of chickens with B3.13 genotype, but 78.3% of chickens with D1.1 genotype.

**Figure 6:**
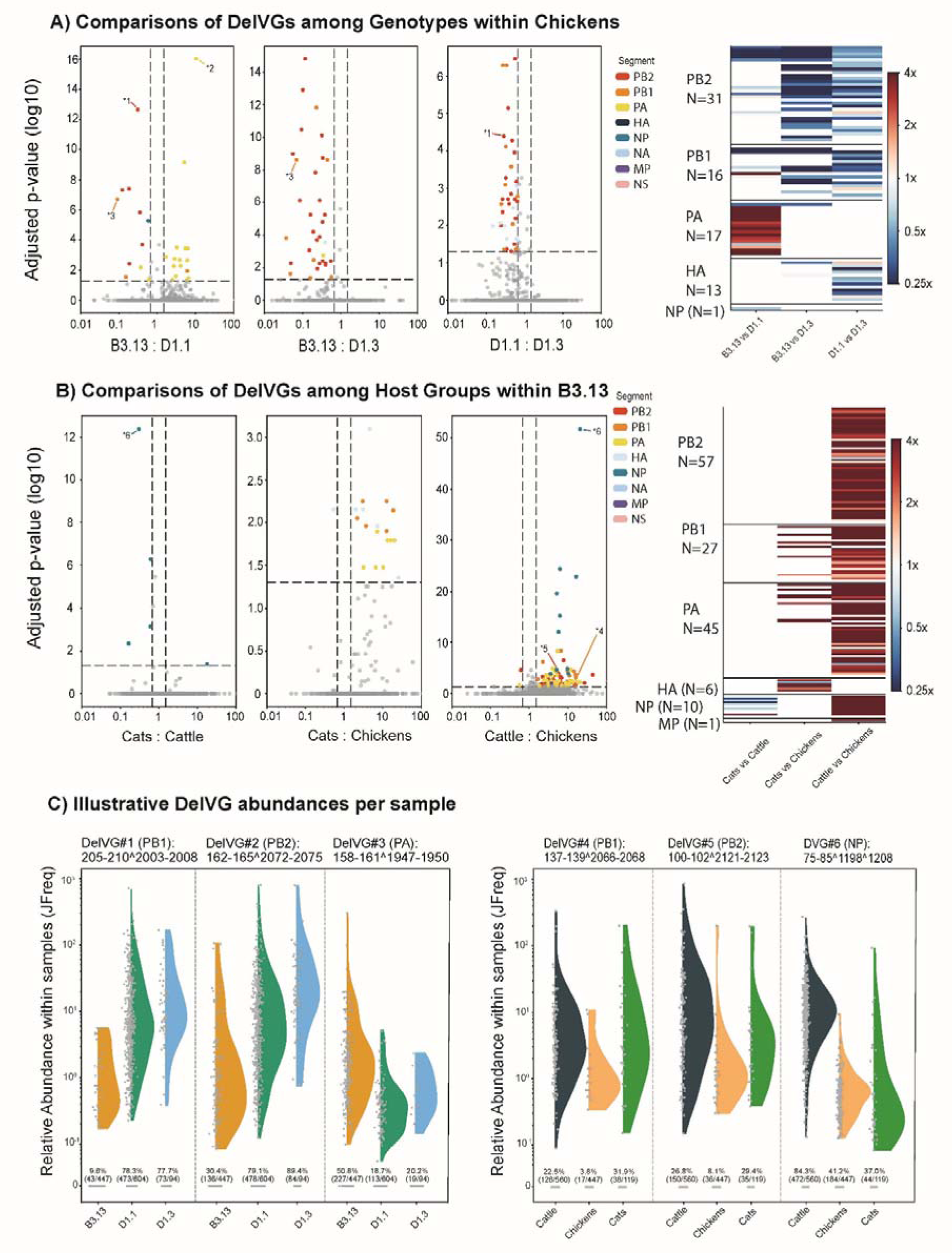
Differential DelVG representation analyses: The representation of unique DelVGs is compared amongst different host taxa and virus genotype. **A)** DelVGs were compared among all samples derived from chickens. **Left panels**: Volcano plots depict relative fold change between the three predominant genotypes (B3.13, D1.1 and D1.3) and FDR adjusted p-values (Mann-Whitney U). Each point corresponds to a specific DelVG, coloured by segment origin. Three DelVGs annotated with a “*” are the same DelVGs represented in **C, left panel**. **Right Panel:** Heat map shows the relative fold change for each unique DelVG (one per row) found to be significantly (p-adj <0.05) enriched or depleted in ≥1 pairwise comparisons. **B)** DelVGs were compared among all samples from the B3.13 genotype. **Left panels**: Volcano plots depict relative fold change between three predominant host taxa (Cattle, Chickens and Cats) and FDR adjusted p-values (Mann-Whitney U). Each point corresponds to a specific DelVG, coloured by segment origin. Three DelVGs annotated with a “*” are the same DelVGs represented in **C, right panel**. **Right Panel**: Heat map shows the relative fold change for each unique DelVG (one per row) found to be significantly (p-adj <0.05) enriched or depleted in ≥1 pairwise contrast. C) The measured JFreq value for selected representative DelVGs are shown for the three predominant genotypes found in chickens (**left panel**) and the three predominant host taxa within genotype B3.13 (**right panel**). Each point corresponds to the measured JFreq value for each sample and the ridgeline plots illustrates the population distribution. Values beneath the ridgeline report the frequency of each unique DelVG was detected in each condition (percentage, and detections/sample number).

We found higher numbers of differentially represented DelVGs when comparing taxonomically distant host groups infected with the same H5N1 genotype. For D1.1 samples, we observed hundreds of over-represented DelVGs distinguishing chickens from waterfowl or hawks (299 and 191 respectively, **SData 4**), but just nine DelVGs distinguishing waterfowl from hawks. For B3.13 samples, we identified 200 DelVGs separating chicken from cattle, but only 28 separating chicken from cats and 5 separating cattle from cats (**Fig 6B**). In contrast, we found few DelVGs distinguishing samples that came from cattle versus those found in individually sourced samples of milk (i.e. from a single cow) and mixtures of milk stored in bulk (Cattle vs Individual Milk = 12, Cattle vs Bulk Milk = 15, vs Individual Milk vs Bulk Milk = 4). Together, these results suggest that different host environments greatly impact the diversity and identity of DelVG species present in H5N1 samples, even among the same viral genotype.

## Discussion

Deletion-containing viral genomes (DelVGs) were present in the overwhelming majority of natural avian H5N1 influenza infections (9,206 of 9,220 samples). DelVGs often reached high abundances, out-numbering full-length viral genomes in at least 6.6% of infections (**Fig. 4**). The DelVG population was dominated by large deletions removing more than 75% of the coding region of the three polymerase segments PA, PB1, and PB2 (**Fig. 2**), thus bearing characteristic hallmarks of defective interfering (DI) genomes known from *in vitro* influenza infections^6,14,16,27,34–38^. DelVG populations varied in both abundance and genetic identity depending on viral genotype and host taxonomic group, with genotype D1.1, cats, canids, and skunks exhibiting particularly high DelVG loads, and waterfowl and hoofed ruminants exhibiting lower DelVG loads (**Fig. 5**). We similarly identified hundreds of individual DelVGs enriched in specific viral genotypes and host groups, offering a potential biomarker of host origin in environmental samples (**Fig. 6**). Our findings establish that deletion-containing viral genomes (DelVGs) are a core component of the natural diversity of H5N1 avian influenza infections.

We characterised over 200,000 DelVG sequences across dozens of unique host/genotype infections. The vast majority of these defective viral genomes (DVGs) closely resemble defective interfering genomes (DIs) (**Fig. 2**). Since DIs, by definition, lack the ability to productively infect host cells autonomously, their fitness depends on their ability to exploit wild-type viruses; i.e. they are a type of evolutionary cheat^8^. Our findings therefore suggest that conflicting selection pressures act *within* natural influenza infections, with a substantial portion of the genetic variants selected to better exploit other variants within the viral population, not to better exploit the host^8–13^. Given the strongly interfering effect of DIs on viral population growth, understanding these dynamics could open a new window into the pathogenicity, immune dynamics, and epidemiology of natural influenza infections^9,40–42^.

The natural diversity of DelVGs in this dataset far exceeds that described in laboratory studies, which study a small number of viral genotypes and host cell lines. Consequently, this diverse natural reservoir could provide a rich source of candidates to inform the development of therapeutic interfering particles (TIPs). Similarly, understanding the natural patterns of DI accumulation and abundance may provide a new way of testing key questions about the activity of TIPs, such as their reliability in influencing infection outcomes, their potential to transmit between hosts, or their impacts upon infection duration and epidemiology.

DelVG abundances also depended on genetic properties of circulating influenza lineages. Across multiple host taxa, different influenza genotypes had both distinct DelVG communities and consistent differences in overall DelVG abundances. We further found enrichment of specific nucleotides around DelVG breakpoints, which often varied among viral genotypes and host species. These results suggest the existence of standing genetic variation within circulating influenza lineages for DelVG generation and/or spread within hosts. Given the far-reaching impacts of DelVGs on viral population dynamics, as well as their potential role influencing the likelihood of reassortment ^43^, DelVG accumulation could be an important marker for the epidemiological risk and evolutionary success of influenza lineages.

The existence of host-specific DelVG communities immediately suggests a potential role for DelVGs in genomic surveillance. If DelVGs associated with specific host species are found in environmental samples, this could identify which host species are shedding the virus, without requiring direct surveillance of infected animals. Unlocking this potential requires understanding the biological mechanisms underpinning differences in DelVG communities. One possibility is that they reflect differences in host factors or metabolism^44,45^ that influence the generation or selection of DelVGs, consistent with our observation that different nucleotides were enriched before/after DelVG junctions in different host/genotype combinations (**Fig. 3B,C**). For example, many of our informative DelVGs in cattle infected with B3.13 came from the NP segment, for which DelVGs have not previously been characterized. This observation highlights the need for experimental work on a broader range of host backgrounds to fully categorise the range of DelVGs possible in influenza.

DelVG community differences could alternatively reflect different durations of infection, arising from certain host or genotype groups being sampled later during the course of an infection in our dataset, potentially unlocking DelVGs as a biomarker of the length of time since infection.

Altogether, our results establish natural influenza infections as a rich system for studying the repeated origins and dynamics of evolutionary conflict. These findings establish that DelVGs are abundant in natural infections of H5N1 influenza virus, opening new ways of understanding viral disease severity, transmission and viral evolution.

## Methods

### FluSRA pipeline

FluSRA is a NextFlow pipeline that monitors 6 bioprojects (included in this manuscript: PRJNA1102327, PRJNA1122849, PRJNA1219588, PRJNA1207547, PRJNA980729; not included: PRJNA1134696) on NCBI for new Sequence Read Archive (SRA) data associated with the H5N1 outbreak. Sequencing reads are processed by first aligning them with BWA to A/cattle/Texas/24-008749-003/2024, after which iVar^46^ generates a consensus genome using a 75% frequency threshold and a minimum coverage depth of 5. The resulting alignment file and consensus genome are supplied to ViReMa^24–26^ for identifying and annotating recombination events. Additionally, the consensus genome was supplied to GenoFLU^30^ to assign a genotype for each individual segment and each isolate. In cases where one or more single segments that were not genotyped due to low or partial coverage, sample genotypes were classified as ‘*other*’ and not included in analyses that require sample-level genotyping. A total of 653 samples had one or more segments that could not unambiguously be genotyped, and so are referred to as ‘*other*’ here. Visual inspection of mapped reads reveals even coverage across viral segments with little evidence of overt PCR or coverage bias except for a minority of samples (**SFig 26**).

### ViReMa – Virus Recombination Mapper

*ViReMa*^24–26^ (https://github.com/andrewrouth/ViReMa) is a python script that utilizes the ‘*local’* rather than ‘*end-to-end’* mode of short NGS read alignment tools (*bowtie*^47^ or *bwa*^48^) to identify and annotate recombination events or other sequence chimeras in NGS data. We previously described a number of updates and validations of ViReMa for the mapping of recombination and fusion events in a range of situations, including for the detection of insertion and deletion type recombination events in RNA viruses; inter-segment fusions/chimeras; copy-back recombination events, and virus-to-host chimeras. Here, we have further updated the core *ViReMa* logic to automatically generate sorted BAM files (using *samtools*^49^), bedgraph files of read coverage over the viral genome (using BEDTools^50^), summary read mapping statistics (using samtools) (either strand-specifically or not, as specified by the user). We updated *ViReMa* to include streamlined protocols for automated compilation of >1000’s of samples and provide automated compilation and analysis of the output data. All scripts and pipelines are available at (https://github.com/andrewrouth/FluDVG_H5N1_2026).

To map recombination events including DVGs, quality-filtered and adaptor-trimmed FASTQ files were mapped using the recombination aware mapper, *ViReMa* (0.31) (-BAM -BED12 --Seed 20 --X 3 --MicroInDel_Length 30 --Defuzz 0 --MaxIters 50 --Coverage_Offset 10 -FuzzEntry). This outputs a BAM file containing the aligned or split-read data and a series of BED files that annotate the recombination events found. The MicroInDel_Length was set to 30 to tag any insertions or deletions with an ‘D’ rather than an ‘N’ in the CIGAR string and to output these MicroInDels to a specific BED file. A ‘Defuzz’ of ‘0’ means that recombination junction positions are reported in the middle of any microhomology (defaulting to the 3’ side in the case of odd numbers of bases) that might be found between the donor and acceptor sites of the detected recombination event.

Each of the paired read data FASTQ files were mapped in a separate *ViReMa* instance, and the output BED files were then combined with a custom python script (*Combine_unstranded_annotations.py*). Since the original read data were not strand-specific, reads that mapped in either the negative or positive frame were also combined using the same script. Since the original strandedness of the viral RNA is thus lost, the BED files contain a “+/-” in the direction field. As per the standard *ViReMa* settings, additional columns in the BED files contain the read depth adjacent to each recombination junction site, and the nucleotides flanking both donor and acceptor sites.

### DVG abundance -Total

Since the population of unique DelVGs in each isolate is highly diverse, with some isolates having evidence for 1000’s of unique recombinant species each with different recombination junction sites, and since the short-read coverage across the genome is variable, calculating the total abundance of DelVGs in a given sample cannot straight-forwardly be derived from recombination junction read counts alone. Therefore, to estimate the total DVG abundance (‘defectiveness’) for each segment, we extracted the number of times each nucleotide in a given sample is deleted due to a DelVGs and normalized this value to the total number of reads (deletion or not) mapping over that coordinate. A rolling average is then taken across windows of 250bp to reduce the effect of small regions of high or low coverage. The window with the highest ratio of deletion to read coverage is used to estimate the overall DVG abundance of the segment as a percentage. The read depth and deletion depths were obtained using *bedtools* (v2.31.1) (*genomeCoverageBed -bga -ibam*) and (*genomeCoverageBed -bga -ibam -split*). These coverage files were passed to a custom python script (*DVGFreq_Freq_Calc.py*) that smoothed the coverage with a moving average with a window of 250nts (over twice the average read length). Illustrative examples of this are provided in **SFig 18**. This is referred to as DVG abundance ‘Raw’ in the manuscript.

This raw value may be biased both by overamplification of short DelVGs during PCR and by the limits of ViReMa sensitivity, where our seed length parameter choice prevents deletion junctions in the terminal 20nt of any read from being identified. We calculated the number reads carrying deletions mapping across each nucleotide in each sample, defining *MaxDelvgReads* as the greatest average number of deletion containing reads found within a 250bp rolling window (*BatchJob_Ndel.sh & DVGness_MP_template.R). MaxDelvgReads* was then multiplied by *mean_read_length_segment/(mean_read_length_segment -40)* to account for sensitivity loss producing *MaxDelvgReads_upweight*. Finally, we calculated adjusted DelVG abundance as the percentage *100 * MaxDelvgReads_upweight / (NS_mean_depth + MaxDelvgReads_upweight)* using custom script *Prep_DVGabundance_measures.qmd*.

The NS-adjustment is a conservative control for the possibility that DelVGs were preferentially amplified over full-length genomes during PCR amplification because NS is a similar length to the majority of polymerase DelVGs (**Fig. 2**) and has on average 10 to 20-fold higher coverage than the polymerase segments across all samples in our dataset (**Fig. S3**). This bias is consistent with length-dependent PCR amplification biases of DelVGs measured *in vitro*^51^. Both raw and adjusted DVG abundance is on a per segment scale. To calculate a single DelVG abundance metric for each sample we assumed random packaging of wildtype and DelVG segments calculating Total DelVG abundance as *100*(1-*∏*(1-DelVG_fraction_NS,MP,NP,NA,HA,PA,PB1,PB2_))* in custom R script *H5N1_DVG_abundance.qmd*.

### DVG abundance -Individual

To estimate the relative abundance of specific defective viral genomes, we use the frequency of junctions found in a dataset (JFreq), which is defined as the number of individual sequence reads mapping over any recombination event in a given genomic segment, as reported by *ViReMa*, per 10,000 sequence reads mapping to the given genomic segment (with or without any recombination event detected)^26^. This allows normalization of recombination frequency between unique samples for comparison and provides a conservative estimate of the relative abundance of a specific DVG within a sample.

### FluDVG: Data Compilation

FluDVG collates the output files from the multiple mapping/annotations steps described above and together with the cohort metadata compiles all the results for each individual sample into a single large dataset for downstream analysis. The compilation process also generates a master dataframe containing information on specific recombination junctions found in each sample within the entire cohort. Required inputs include: Estimation of DVG abundance derived from *DVGFreq_Freq_Calc.py;* read coverage stats derived from *ViReMa;* SNV/variant information (vcf format) from *iVar;* combined recombination junction data derived from *ViReMa* (BED/BEDPE format); genotyping information from GenoFlu; and sample metadata from SRA Run tables from FluSRA (https://github.com/andersen-lab/flusra). Altogether, the compilation script organizes these data into a single dataframe and further calculates Junction Frequency (JFreq) and Entropy for all detected recombination events including copybacks, inter-segment fusion events. The output compiled dataset thus allows correlation and comparisons both within individual samples and between different groups of samples metadata features and sequencing results.

For samples and their corresponding consensus genomes that contained small insertions and deletions (<3% of the samples in the cohort), the compilation script standardizes the annotation of recombination events reported by *ViReMa* by adjusting the nucleotide coordinates to be equivalent to the original ‘base’ reference genome used in original FluSRA alignments (A/cattle/Texas/24-008749-003/2024).

Since most recombination junctions have microhomology at the donor and acceptor sites, the precise nucleotide of the junction boundary is ambiguous. Further, due to the genetic diversity of the cohort, single-nucleotide variants (SNVs) within a single sample might alter the length of apparent fuzz relative to other samples with SNVs in the same region. This would result in a different DelVG junction annotation, despite the possibility that the exact nucleotide coordinates of the original recombination event being the same (see **SFig 27** for examples). To reflect this, the recombination junctions that define DelVGs were notated as “*[Donor1]-[Donor2]^[Acceptor1]-[Acceptor2]:[GapSize]*”. For example, a junction with no microhomology is annotated as “104-104^1558-1558:1453”. A junction with three nucleotides of ‘fuzz’ or microhomology would be annotated as “*127-129^1532-1534:1404*”. Thereafter, recombination junctions with overlapping ‘fuzzy’ regions were combined into a single annotation. For example, “*127-129^1532-1534:1404*” found in Sample A and *127-130^1532-1535:1404*” found in Sample B would be considered the same recombination event, and each annotated as *127-130^1532-1535:1404*”. Note that this does not change the length of the gap between the junctions.

### Nucleotide Context at DelVG Junctions

In order to compare nucleotide context flanking deletion junctions (± 20bp) across segments, host groups and virus genotypes (B3.13, D1.1 & D1.3) we produced summary tables (Github folder: JunctionMotifs) listing the number of times each base (in cDNA -uracil converted to thymine) was observed at each position relative to the 5’ ‘donor’ and 3’ ‘acceptor’ sites of the deletion. Each unique DelVG supported by ≥5 reads in a sample was counted once, junctions are therefore only counted multiple times where they are observed in multiple separate samples as these are likely to reflect unique mutational events. In **SData 3**, Positions are numbered such that for the 5’ site positions 0 -19 are retained and 20-39 deleted and for the 3’ junction 0-19 are deleted and 20-39 retained. DNA logo plots compare nucleotide composition to the wildtype base composition across the whole segment or averaged across all 3 polymerase segments for combined plots. We fitted a multinomial model describing the influence of various factors on base composition around DelVG junctions (see **Supplementary Stats, Model 4**)

### Statistical Modelling of Host and Genotype-level DelVG abundances

To enable comparisons among different viral genotypes and host groups, we used the viral lineage system established by GenoFlu^30^, and curated samples on NCBI-SRA to cluster animal species by the same order (if birds) or family (if mammals). We created a full factorial dataset by filtering for all host groups in which ≥2 samples were found for both viral genotypes B3.13 and D1.1 and removing 12 samples with DVG abundance of 0 or 100 as these prevent beta distribution fitting. This filter retained 9 host groups representing 76% (6986 of 9220) of all high-quality samples (**Figure 4A**).

To test the extent to which DVG accumulation differed among different infected host species and influenza lineages, we fitted a generalised linear model using the beta distribution to describe data bounded between 0-100% using R package betareg (*H5N1_DVG_abundance.qmd*). We model DVG abundance as a function of the independent effects of both host group and viral genotype as well as their interaction. For all statistical significance comparisons in **Figure 4 panels C** and **D**, we used false discovery rate (fdr) to correct for multiple comparisons. Model details and diagnostic plots in **Supplementary Stats, Model 1**.

### Visualising Taxon- and Genotype-Specific DVG Profiles with UMAP

To explore how the DVG community varied among viral genotypes and host taxonomic groups, we compiled large sparse matrices comprising normalized read count data for each unique recombination junction (JFreq) in each isolate for each viral genomic segment. We performed principal component analysis (PCA) and visualized the multi-dimensional data using uniform manifold approximation (UMAP). The matrices were large (10,704 columns denoting samples, and between 36,631 and 225,757 rows corresponding to unique DVGs for each segment. Since many DVGs were found in only a small number of samples, these matrices are extremely ‘sparse’, akin to single-cell sequencing transcriptomics data. We therefore used Uniform Manifold Approximation and Projection (UMAP) to visualize these matrices in two-dimensional space. We generated UMAP plots for the entire cohort including every segment with coverage >100x and a total of >2 for JFreqs summed across all detected DelVGs to remove very low defective samples since these would have very low read counts and thus not be informative. Since the genotype alone might be driving this separation, we generated UMAP plots for samples only from the B3.13, D1.1 or D1.3 genotypes to assay host-driven effects, and UMAP plots for all ‘Chicken: landfowl’ samples, regardless of their genotype (N=1342), to assay for genotype-driven effects.

### Statistical Enrichment Analysis of Taxon- and Genotype-Specific DVGs

To identify specific individual DVG species with statistically significant differential abundance between groups, the sparse data frames were filtered into subgroups and categorized accordingly to the desired analysis. For example, the large sparse data frame for all samples was filtered to only contain samples collected from “Landfowl: Chicken” and either B3.13, D1.1, or D1.3 viral genotypes. We performed both Krustal-Wallis (KW) tests on the entire group (3 or more conditions) and pairwise Mann-Whitney U (MWU) tests for each pairs of conditions. For both test, Bonferroni-Hochberg multiple hypotheses testing was employed to return p-adjusted values. Results were output to csv files containing rows for each specific DVG for each segment, and with columns reporting the number of samples in which each specific DVG was detected in each group, the mean normalized read count, MWU U values, MWU p value, fold change, and BH-corrected p-adj values for each pairwise comparison between groups. These data are reported in **SData 4**.

## Supporting information

Supplementary Figures and Stats

## Data Availability and source code

Publicly available H5N1 sequencing data were obtained from SRA NCBI with project numbers: PRJNA1102327, PRJNA1122849, PRJNA1219588, PRJNA1207547, PRJNA980729. Each of the output files from the FluDVG pipeline were retained for downstream analysis and compiled into a master datasheet for the entire cohort using a custom python script (https://github.com/andrewrouth/FluDVG_H5N1_2026). This datasheet is saved as a tsv file (**SData 1**).

## Acknowledgements

This work was supported by NIH (NIAID) R00 grant AI119401 and R01 grant AI17987 to SDM; NIH (NIAID) R21 grant AI199873 to SDM and ALR; and NIH U19AI135995 to KGA. AL and RG were supported by NSERC Discovery Grant 06843. RG was supported by a Killam postdoctoral fellowship and the Biodiversity Research Centre Biodiversity Fellowship. We would like to thank Dr. Tavis Andersen and the ‘flu crew’ at USDA and the National Veterinary Services Laboratories (NVSL) for providing public access to the H5N1 raw data as well as their helpful support.

