## Supplementary Figures and Stats for "Naturally occurring defective viral genomes of H5N1 avian influenza are highly diverse and encode signatures of host origins"

rowan.green@ubc.ca

asher.leeks@ubc.ca

arouth@scripps.edu



H5N1; influenza virus; Defective Viral Genomes; Recombination; Zoonosis; Genomic surveillance; viral cheat

Running head: H5N1 DVGs

### Supplemental Figure Legends:

**Supplementary Figure 1):** Host origin for each sample within each viral genotype. For each host type within a genotype, the proportion (%) and the number of samples (in parentheses) are shown.

**Supplementary Figure 2**): Frequencies of read count for each sample are displayed as a histogram (bin size= 2000) for each segment. Read counts are plotted on the x-axis and number of samples populating each bin are indicated by the y-axis. Number of samples with greater than 100x or 1000x read coverage are indicated for each segment.

**Supplementary Figure 3**): Average read depth for all 10,704 samples. Left panel (‘FALSE’) shows samples excluded because ≥1 segment has <100x coverage, right panel (‘TRUE’) shows samples included in further analyses. Black lines fit a log-linear regression between depth and segment length for all segments and blue lines do this excluding polymerase segments. Note log-scale y-axes.

**Supplementary Figure 4**) For every unique DelVG in every sample the DelVG abundance (‘Jfreq’ - N DelVG junction reads / total segment reads) is plotted as a function of the proportion of the coding sequence deleted. Within the polymerase segments (PB2, PB1 & PA) higher abundance and a greater number of DelVGs are apparent for both very small and very large deletions as compared to mid-sized deletions.

**Supplementary Figure 5**) All DelVGs are filtered for those with abundance (Jfreq - N DelVG junction reads / total segment reads) >10-6, -5, -4, -3 & -2. Filter values are shown on the x-axis and the proportion of unique DelVGs meeting the filter which are DI-like (>75% deletions in the polymerase segments) is shown on the y-axis. The total number of DelVGs meeting each filter is shown below each point and the percentage of these which are DI-like is shown above each point. In this figure unique DelVGs are defined by each unique start, end, segment and sample combination. In contrast, the stat quoted in main text of 213,920 unique DelVGs defines unique DelVGs by just deletion start, end and segment. Including sample in the definition of unique DelVGs likely measures unique evolutionary lineages, as DelVGs of influenza are not thought to naturally transmit, while excluding sample in the definition allows a measure of population-wide diversity in DelVG sequences without double counting the same deletion when observed in >1 samples.

**Supplementary Figure 6**) The proportion of unique DelVGs vs unique iSNVs as in Fig.2C with additional cutoffs for required read count of >2, >10 & >20 alongside the initial >5 cutoff. The y-axis is calculated for each sample as $N_{uniqueDelVGs}/(N_{uniqueDelVGs}+N_{uniqueSNPs})$, therefore a value of 0.5 indicates that there are equal numbers of unique DelVGs and iSNVs. Solid lines show the median value across all samples and dashed lines show the upper and lower quartiles. Stricter read cutoffs increase representation of DelVGs demonstrating that, on average, iSNVs are more likely to be supported by very few reads than DelVGs.

**Supplementary Figure 7**) **Columns 1-2:** A single point is plotted for every read supporting a deletion (top left) or duplication (bottom right) event. Events are only included if supported by >4 reads. If any reads supporting an event also support another recombination event (deletion, duplication, copyback or multi-segment fusion) then all reads for this event are included in column 2 (‘Linked’), otherwise they are included in column 1 (‘Unlinked’). **Column 3:** The total number of deletion or duplication events in each segment are plotted and coloured either red, if they are in linkage with another event, or blue, if they are unlinked. Linkage is defined as in columns 1-2. **Column 4:** As in column 3 but all bars are normalised to a height of 1 to allow direction comparison of the proportions of deletions and duplications which and linked vs unlinked in each segment. **Column 5:** The total number of reads supporting deletions or duplications in each segment are plotted and coloured either red, if they support >1 recombination event which are therefore ‘linked’, or blue, if they support only one recombination event which is therefore ‘unlinked’. **Column 6:** As in column 5 but all bars are normalised to a height of 1 to allow direction comparison of the proportions of deletion and duplication supporting reads which and linked vs unlinked in each segment.

**Supplementary Figure 8**) Nucleotide enrichment for each base within 10bp of acceptor/3’ DelVG breakpoints in polymerase segment PA, across host/segment/virus groups in which >100 DelVG events were found. Sequences are shown as in the positive sense antigenome. Enrichment is relative to average nucleotide content across the whole PA segment.

**Supplementary Figure 9**) Nucleotide enrichment for each base within 10bp of donor/5’ DelVG breakpoints in polymerase segment PA, across host/segment/virus groups in which >100 DelVG events were found. Sequences are shown as in the positive sense antigenome. Enrichment is relative to average nucleotide content across the whole PA segment.

**Supplementary Figure 10**) Nucleotide enrichment for each base within 10bp of acceptor/3’ DelVG breakpoints in polymerase segment PB1, across host/segment/virus groups in which

>100 DelVG events were found. Sequences are shown as in the positive sense antigenome. Enrichment is relative to average nucleotide content across the whole PB1 segment.

**Supplementary Figure 11**) Nucleotide enrichment for each base within 10bp of donor/5’ DelVG breakpoints in polymerase segment PB1, across host/segment/virus groups in which >100 DelVG events were found. Sequences are shown as in the positive sense antigenome. Enrichment is relative to average nucleotide content across the whole PB1segment.

**Supplementary Figure 12**) Nucleotide enrichment for each base within 10bp of acceptor/3’ DelVG breakpoints in polymerase segment PB2, across host/segment/virus groups in which >100 DelVG events were found. Sequences are shown as in the positive sense antigenome. Enrichment is relative to average nucleotide content across the whole PB2 segment.

**Supplementary Figure 13**) Nucleotide enrichment for each base within 10bp of donor/5’ DelVG breakpoints in polymerase segment PB2 across host/segment/virus groups in which >100 DelVG events were found. Sequences are shown as in the positive sense antigenome. Enrichment is relative to average nucleotide content across the whole PB2 segment.

**Supplementary Figure 14**) The relative proportion of variation explained by each effect on Statistical Model 4 is tested by removing each effect, or pair of effects, individually from the model and comparing the reduction in Pseudo-Rsquared. Virus genotype has very little effect on breakpoint motifs while segment identity has a substantial effect on both nucleotide enrichment between positions (‘- Segment x position’) and overall nucleotide content within 10bp of DelVG breakpoints (‘- Segment’). Host has a substantial impact on nucleotide enrichment between positions (‘- Host x position’) but little effect on overall nucleotide content within 10bp of DelVG breakpoints (‘- Host’).

**Supplementary Figure 15**): Microhomology at junction sites is depicted for each segment. Histogram indicate the number of event (y-axis) with a different numbers of nucleotides of microhomology (x-axis) between start and stop sites of mapped recombination junctions. The red plots depict the expect trends if start and stop sites are selected from within each segment randomly to illustration over representation of events with microhomology >=2 nts and paucity of events with no microhomology (0 nts).

**Supplementary Figure 16**): Open reading frame (ORF) maintenance is illustrated for each genotype within each segment. Deletions of exact multiples of 3 (“3n+0”) are considered in-frame deletions. Each recombination event is weighted by the number of reads mapping to that event.

**Supplementary Figure 17**): Open reading frame (ORF) maintenance is illustrated for each genotype within each segment. Deletions of exact multiples of 3 (“3n+0”) are considered in-frame deletions. Each recombination event is unweighted and counted only once per sample in which it is present.

**Supplementary Figure 18**): ‘Defectiveness’ due to DelVGs is calculated by comparing read depth in the presence or absence of internal deletions. Read coverage over PB1 without gaps (blue) or with gaps (purple) is plotted for each sample. The ratio of coverage with gaps to coverage without gaps provides an estimate of ‘defectiveness’: =(b-a)/a.

**Supplementary Figure 19**): Defectiveness is correlated between polymerase segments of the same sample. Defectiveness of either PB1, PB2, or PA are scatter-plotted. Point color denote genotype.

**Supplementary Figure 20):** Variation in DelVG abundance distributions between host/virus groups with >30 samples. As in main text figure 3 the proportion of samples with >10% DelVG abundance is shown by a coloured window on the x-axis representing a 95% confidence interval. The number of samples belonging to each host/virus group is shown in the upper right corner of each facet.

**Supplementary Figure 21**) DelVG abundances estimation by both ‘raw’ and ‘adjusted’ methods are in strong agreement. A sample with a high raw DelVG abundance is likely to have a high adjusted abundance and vice versa for low values. Spearman’s rho rank correlation coefficient is given for each panel. Test statistics are calculated using **stat_cor** in R package ggpubr.

**Supplementary Figure 22**) Histograms of observed DelVG abundance distributions for each host/virus group in **Fig. 4** are shown alongside model fitted beta distributions (red lines - Adjusted DelVG abundance). For details on model see Supplementary Stats.

**Supplementary Figure 23**) Heatmap of the proportion of samples within each host/virus group (rows) by their most defective segment (columns). Host/virus groups are split into numbered clusters with similar DelVG signatures using hierarchical clustering implemented in R with ComplexHeatmap::Heatmap. Coloured markers on the far left show virus genotype and host group allowing host or virus groupings within clusters to be visually discerned e.g. cluster 7 contains only waterfowl groups while cluster 4 includes two Bovidae groups.

**Supplementary Figure 24**) Fitted probabilities and 95% confidence intervals for the probability of each segment being the most defective by host group (left) and viral genotype (right). In each column all 8 blue points will sum to one. See Supplementary Stats for details.

**Supplementary Figure 25):** UMAP plots of DelVG frequencies across H5N1 samples. **Top row**: DelVG profiles of PB2 segment from all 11092 samples from the cohort were clustered together. Points are either coloured by genotype, by host or by total JFreq (colour keys on right). **Middle row**: Only samples identified by GenoFlu as B3.13 were clustered for each of the polymerase segments (PB2, PB1 and PA). Each point is coloured by host origin (predominantly cattle/milk and chickens. **Bottom row**: Only samples identified by GenoFlu as D1.1 were clustered for each of the polymerase segments (PB2, PB1 and PA). Each point is coloured by host origin (predominantly waterfowl and landfowl.

**Supplementary Figure 26)**: Read coverage over Segment PB1 after mapping with ViReMa for a random selection of 100 samples from the whole cohort. Each color denotes an individual sample.

**Supplementary Figure 27)**: Illustrative example of how single nucleotide variations between different samples can impact annotation of ViReMa-detected recombination events despite generating the same resultant recombinant sequence due to the presence of microhomology and thus ambiguity at the junction site.

**Supplemental Datafile 1**: Collated outputs of FluDVG pipeline

**Supplemental Datafile 2**: Table of recombination events in DVG free control

**Supplemental Datafile 3:** Excel sheet with a tab for each panel in figures 2-5 containing raw data used for plotting. Coefficients for statistical model 4 are also included as a separate tab.

**Supplemental Datafile 4**: Mann-Whitney U results

**Supplemental Statistics:** Details including ANOVA tables, coefficients and diagnostic plots for generalised linear models shown in Figs 3 & 5 as well as supplementary figures.

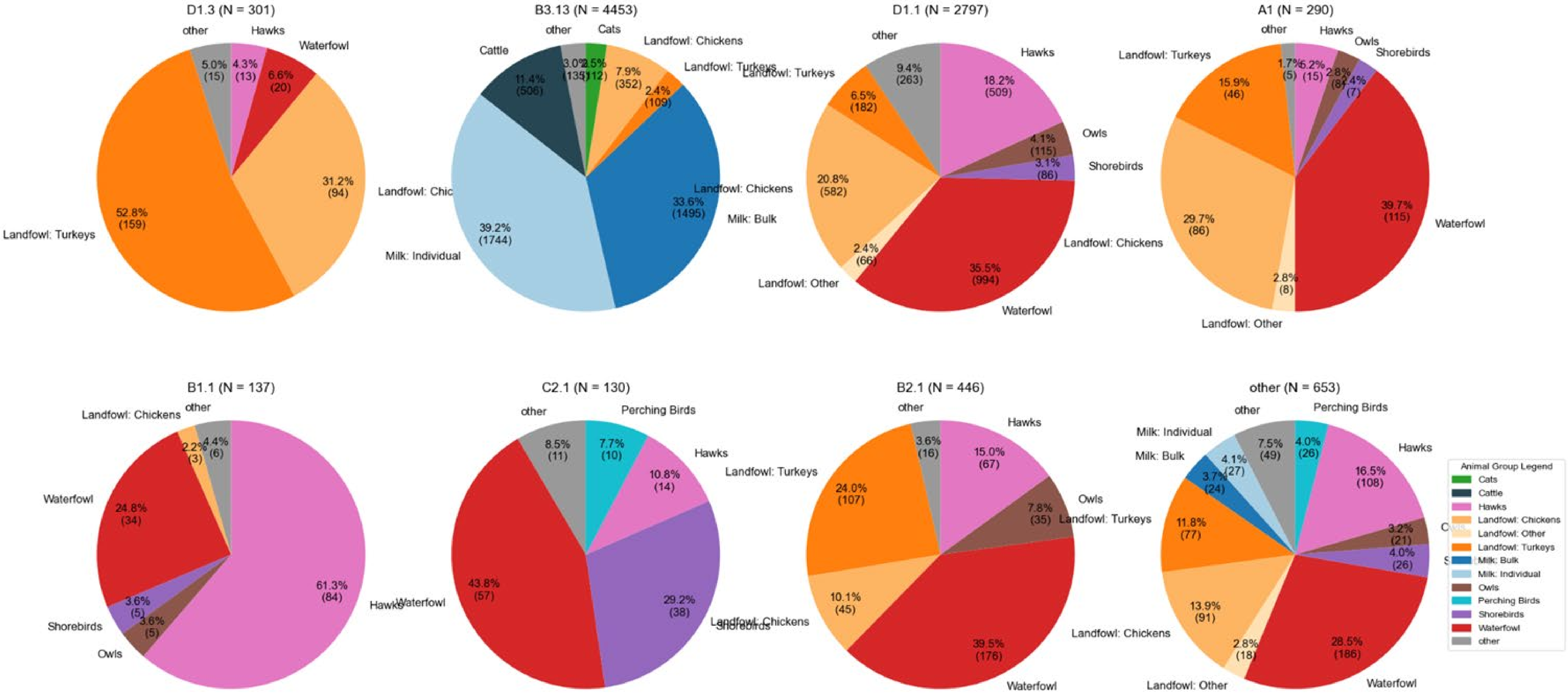


**Supplementary Figure 1):** Host origin for each sample within each viral genotype. For each host type within a genotype, the proportion (%) and the number of samples (in parentheses) are shown.

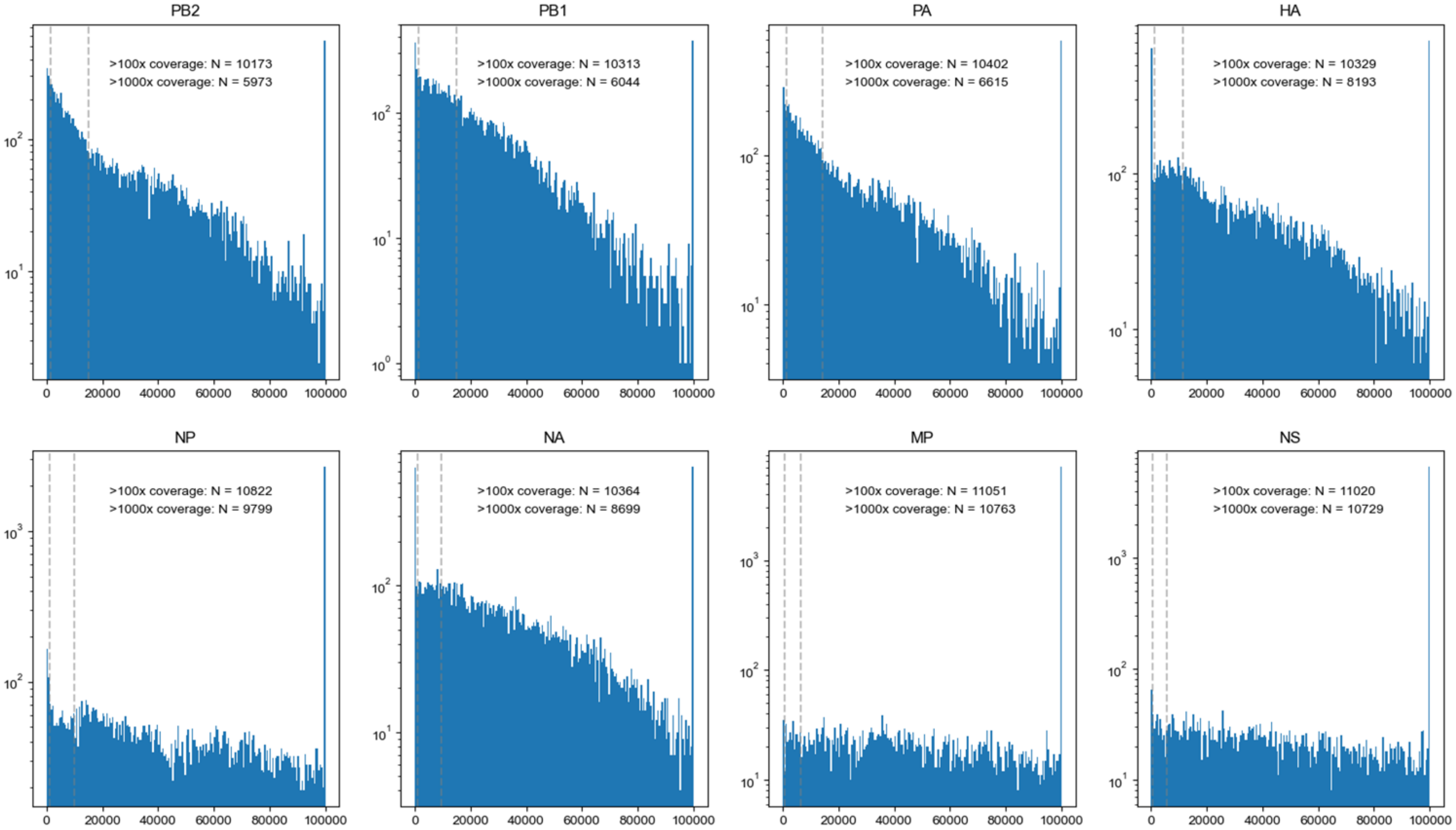



**Supplementary Figure 2**): Frequencies of read count for each sample are displayed as a histogram (bin size= 2000) for each segment. Read counts are plotted on the x-axis and number of samples populating each bin are indicated by the y-axis. Number of samples with greater than 100x or 1000x read coverage are indicated for each segment.

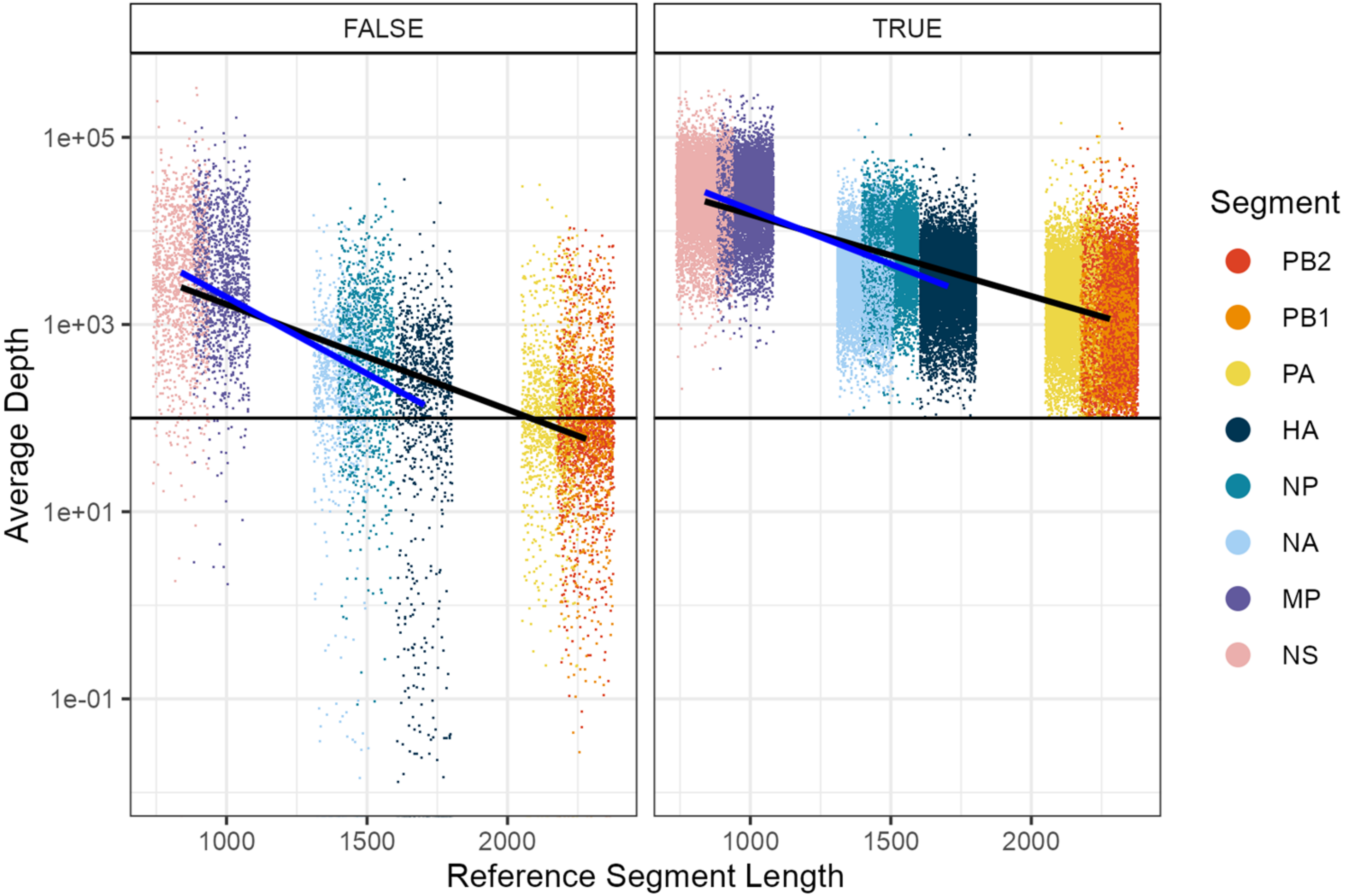


**Supplementary Figure 3**): Average read depth for all 10,704 samples. Left panel (‘FALSE’) shows samples excluded because ≥1 segment has <100x coverage, right panel (‘TRUE’) shows samples included in further analyses. Black lines fit a log-linear regression between depth and segment length for all segments and blue lines do this excluding polymerase segments. Note log-scale y-axes.

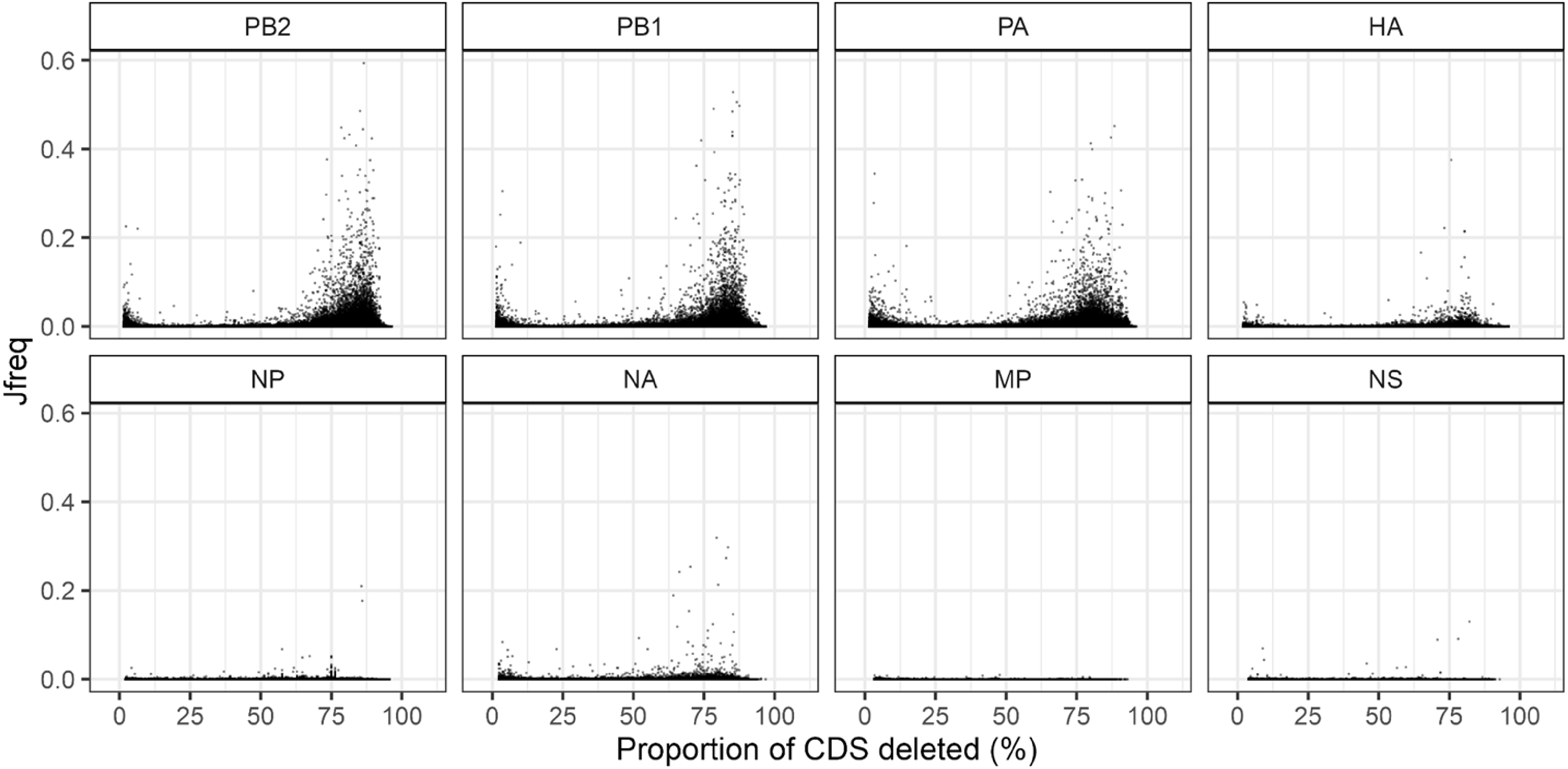


**Supplementary Figure 4**) For every unique DelVG in every sample the DelVG abundance (‘Jfreq’ - N DelVG junction reads / total segment reads) is plotted as a function of the proportion of the CDS deleted. Within the polymerase segments (PB2, PB1 & PA) higher abundance and a greater number of DelVGs are apparent for both very small and very large deletions as compared to mid-sized deletions.

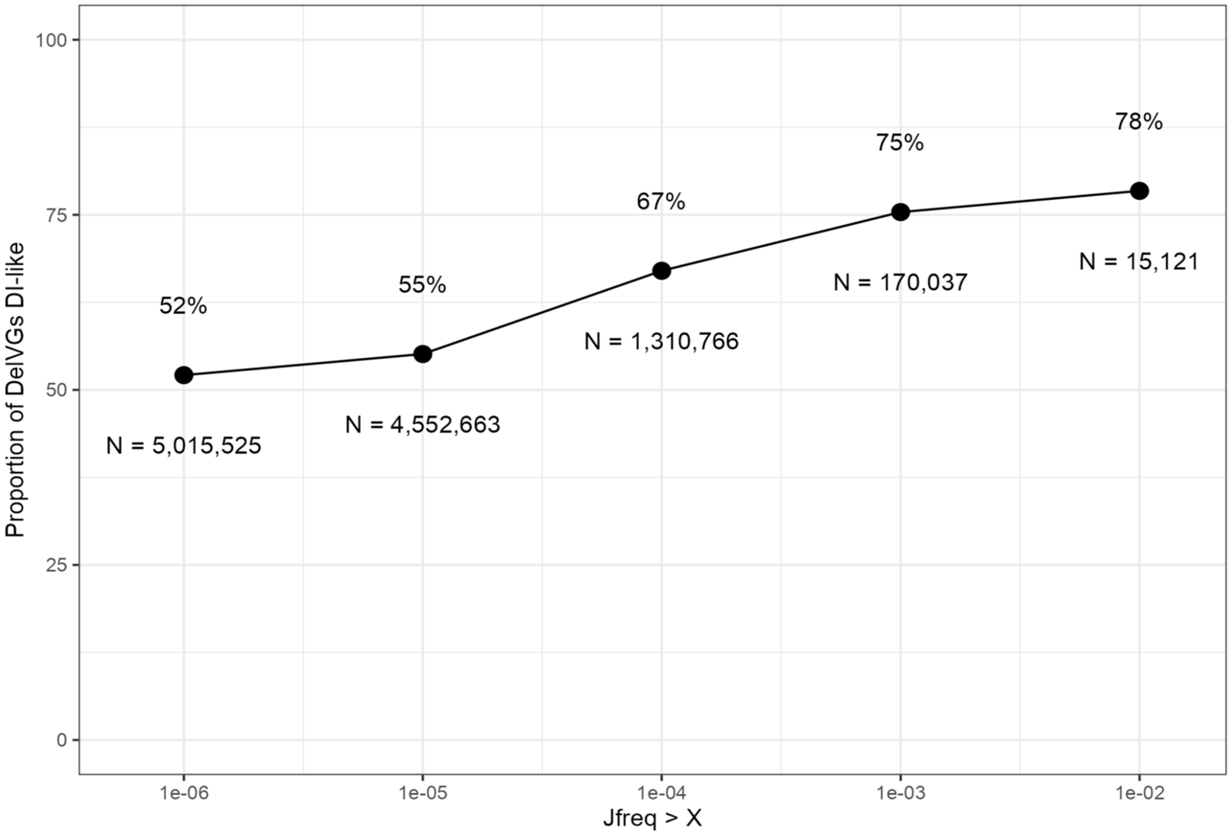


**Supplementary Figure 5**) All DelVGs are filtered for those with abundance (Jfreq - N DelVG junction reads / total segment reads) >10-6, -5, -4, -3 & -2. Filter values are shown on the x-axis and the proportion of unique DelVGs meeting the filter which are DI-like (>75% deletions in the polymerase segments) is shown on the y-axis. The total number of DelVGs meeting each filter is shown below each point and the percentage of these which are DI-like is shown above each point. In this figure unique DelVGs are defined by each unique start, end, segment and sample combination. In contrast, the stat quoted in main text of 213,920 unique DelVGs defines unique DelVGs by just deletion start, end and segment. Including sample in the definition of unique DelVGs likely measures unique evolutionary lineages, as DelVGs of influenza are not thought to naturally transmit, while excluding sample in the definition allows a measure of population-wide diversity in DelVG sequences without double counting the same deletion when observed in >1 samples.

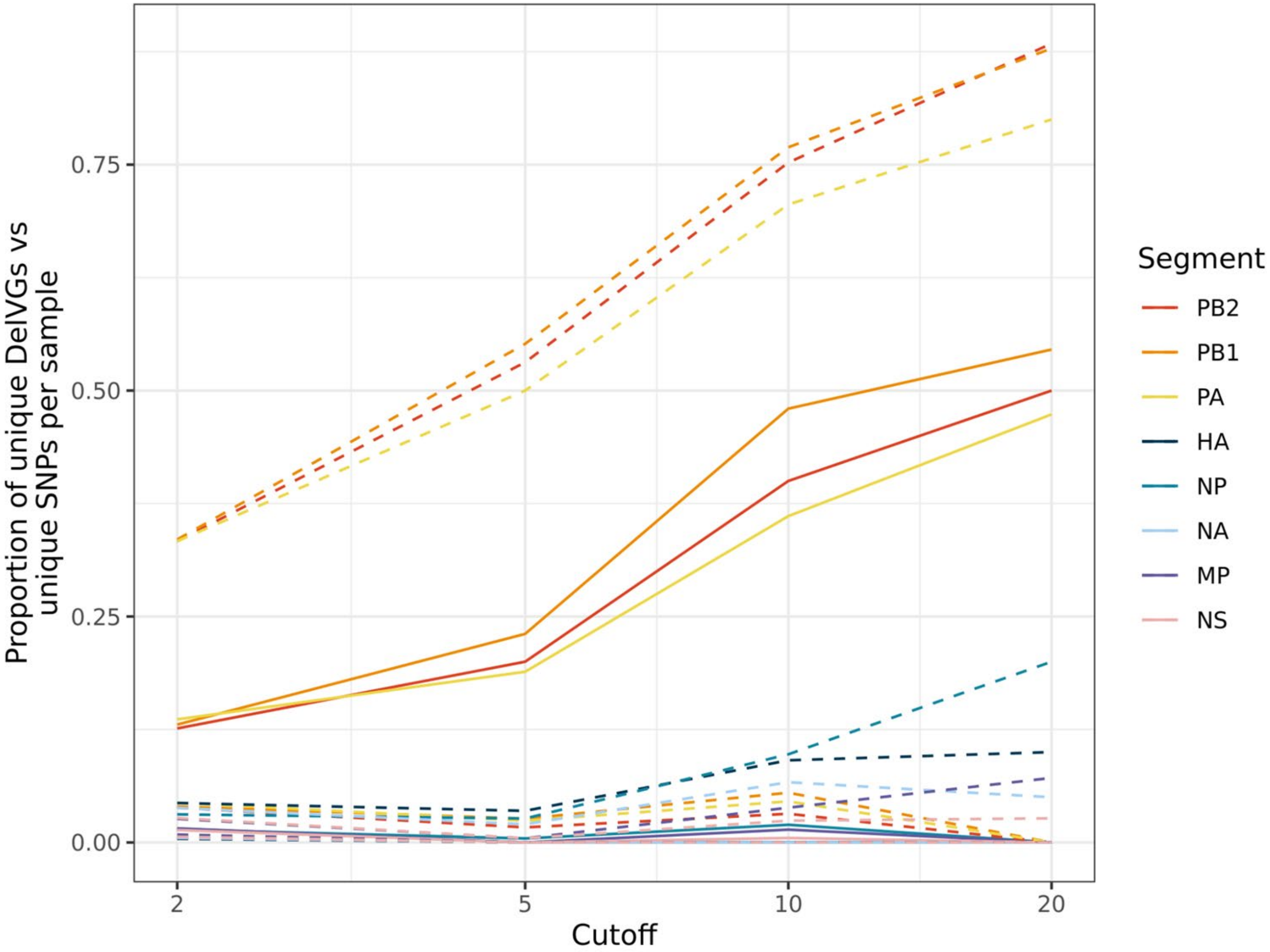


**Supplementary Figure 6**) The proportion of unique DelVGs vs unique iSNVs as in Fig.2C with additional cutoffs for required read count of >2, >10 & >20 alongside the initial >5 cutoff. The y-axis is calculated for each sample as $N_{uniqueDelVGs}/(N_{uniqueDelVGs}+N_{uniqueSNPs})$, therefore a value of 0.5 indicates that there are equal numbers of unique DelVGs and iSNVs. Solid lines show the median value across all samples and dashed lines show the upper and lower quartiles. Stricter read cutoffs increase representation of DelVGs demonstrating that, on average, iSNVs are more likely to be supported by very few reads than DelVGs.

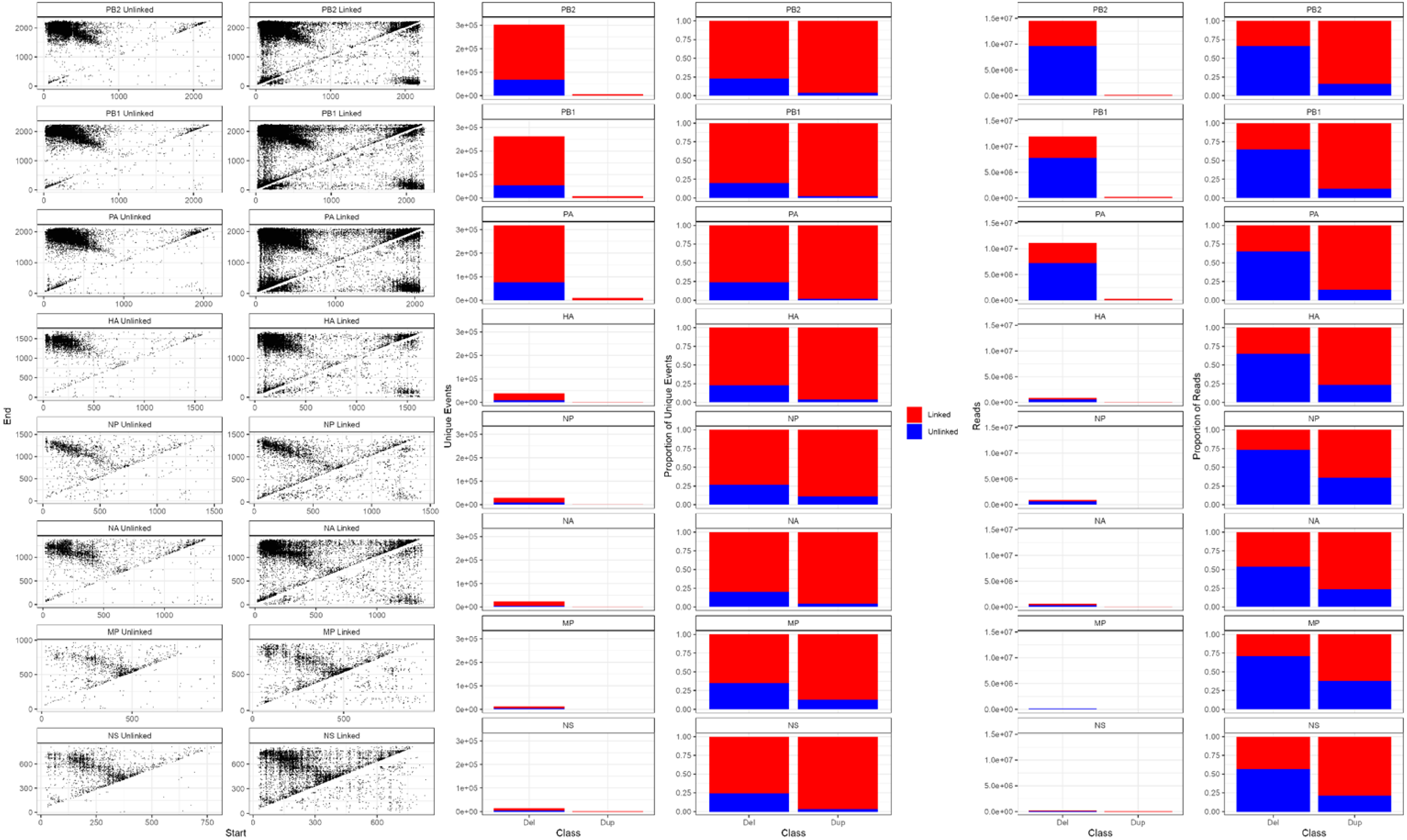


**Caption on following page**

**Supplementary Figure 7**) **Columns 1-2:** A single point is plotted for every read supporting a deletion (top left) or duplication (bottom right) event. Events are only included if supported by >4 reads. If any reads supporting an event also support another recombination event (deletion, duplication, copyback or multi-segment fusion) then all reads for this event are included in column 2 (‘Linked’), otherwise they are included in column 1 (‘Unlinked’). **Column 3:** The total number of deletion or duplication events in each segment are plotted and coloured either red, if they are in linkage with another event, or blue, if they are unlinked. Linkage is defined as in columns 1-2. **Column 4:** As in column 3 but all bars are normalised to a height of 1 to allow direction comparison of the proportions of deletions and duplications which and linked vs unlinked in each segment. **Column 5:** The total number of reads supporting deletions or duplications in each segment are plotted and coloured either red, if they support >1 recombination event which are therefore ‘linked’, or blue, if they support only one recombination event which is therefore ‘unlinked’. **Column 6:** As in column 5 but all bars are normalised to a height of 1 to allow direction comparison of the proportions of deletion and duplication supporting reads which and linked vs unlinked in each segment.

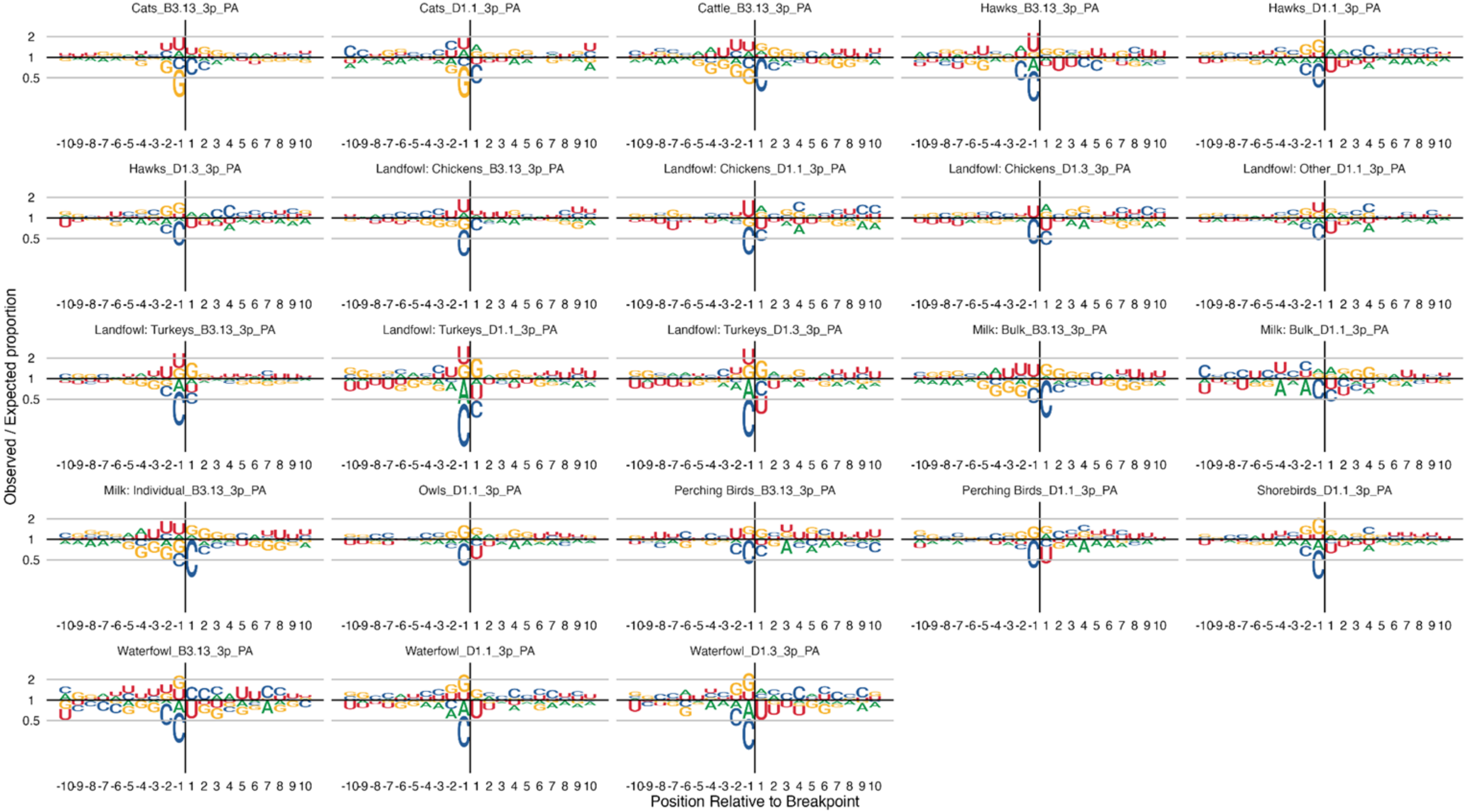


**Supplementary Figure 8**) Nucleotide enrichment for each base within 10bp of acceptor/3’ DelVG breakpoints in polymerase segment PA, across host/segment/virus groups in which >100 DelVG events were found. Sequences are shown as in the positive sense antigenome. Enrichment is relative to average nucleotide content across the whole segment.

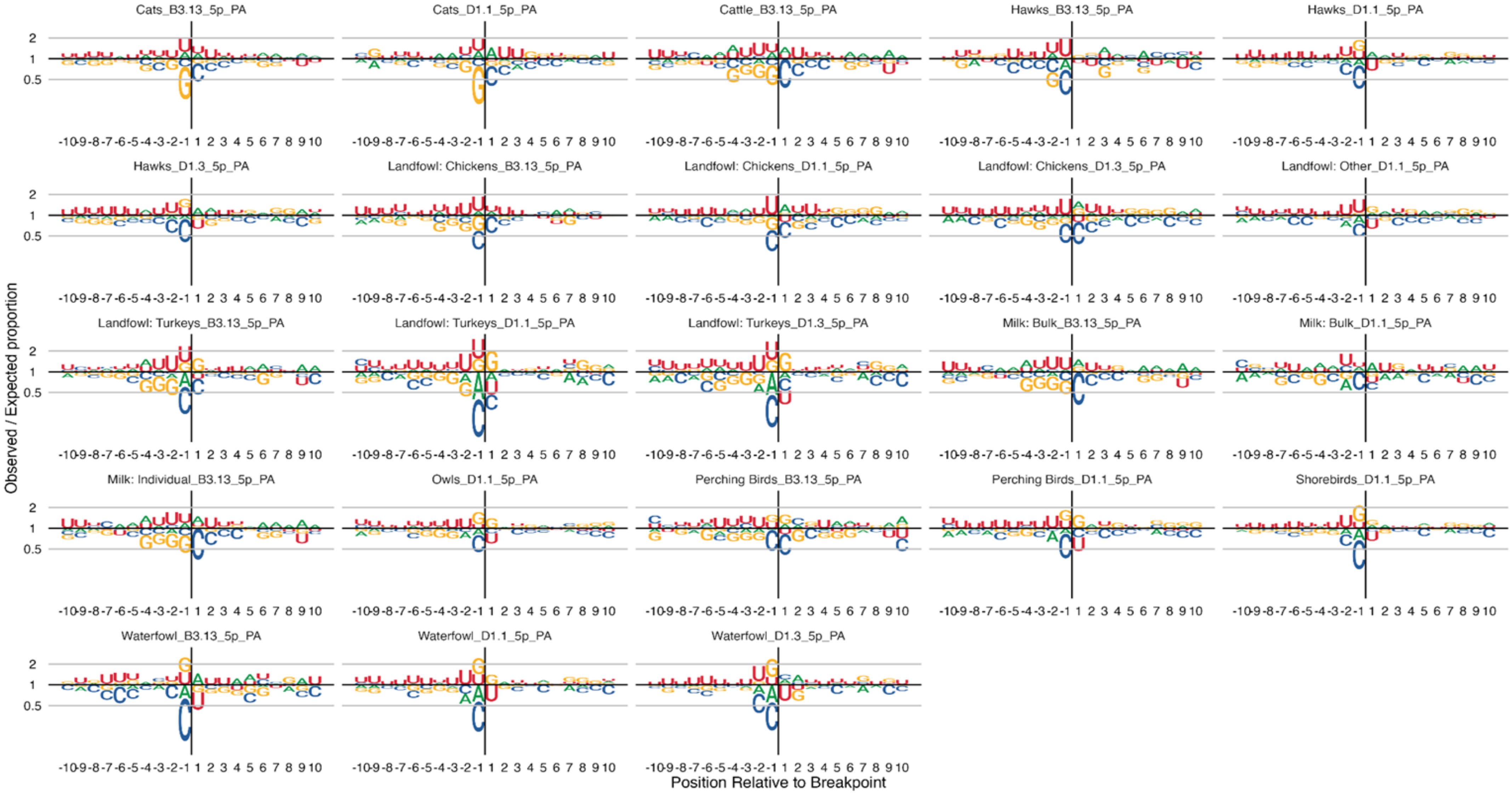


**Supplementary Figure 9**) Nucleotide enrichment for each base within 10bp of donor/5’ DelVG breakpoints in polymerase segment PA, across host/segment/virus groups in which >100 DelVG events were found. Sequences are shown as in the positive sense antigenome. Enrichment is relative to average nucleotide content across the whole segment.

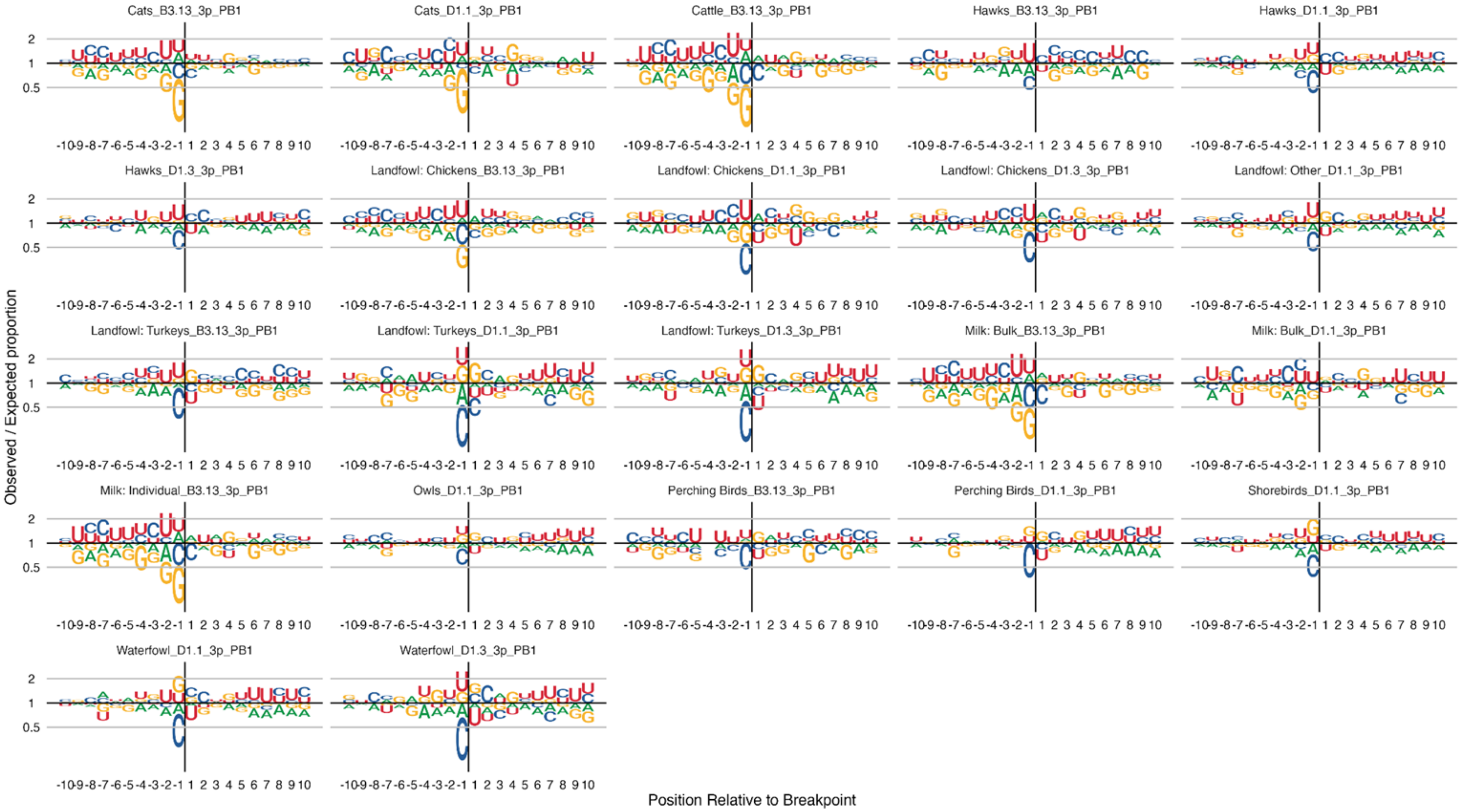


**Supplementary Figure 10**) Nucleotide enrichment for each base within 10bp of acceptor/3’ DelVG breakpoints in polymerase segment PB1, across host/segment/virus groups in which >100 DelVG events were found. Sequences are shown as in the positive sense antigenome. Enrichment is relative to average nucleotide content across the whole segment.

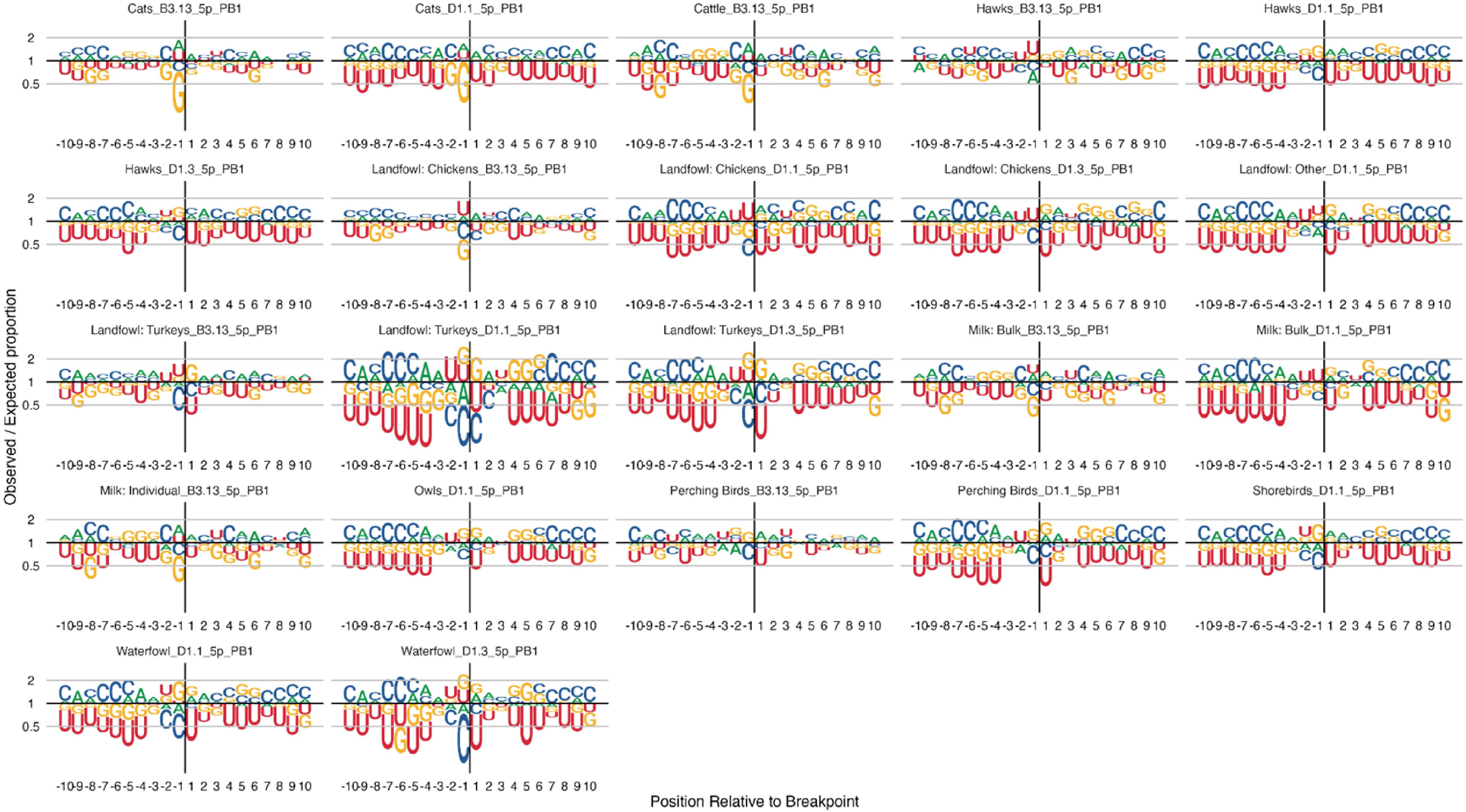


**Supplementary Figure 11**) Nucleotide enrichment for each base within 10bp of donor/5’ DelVG breakpoints in polymerase segment PB1, across host/segment/virus groups in which >100 DelVG events were found. Sequences are shown as in the positive sense antigenome. Enrichment is relative to average nucleotide content across the whole segment.

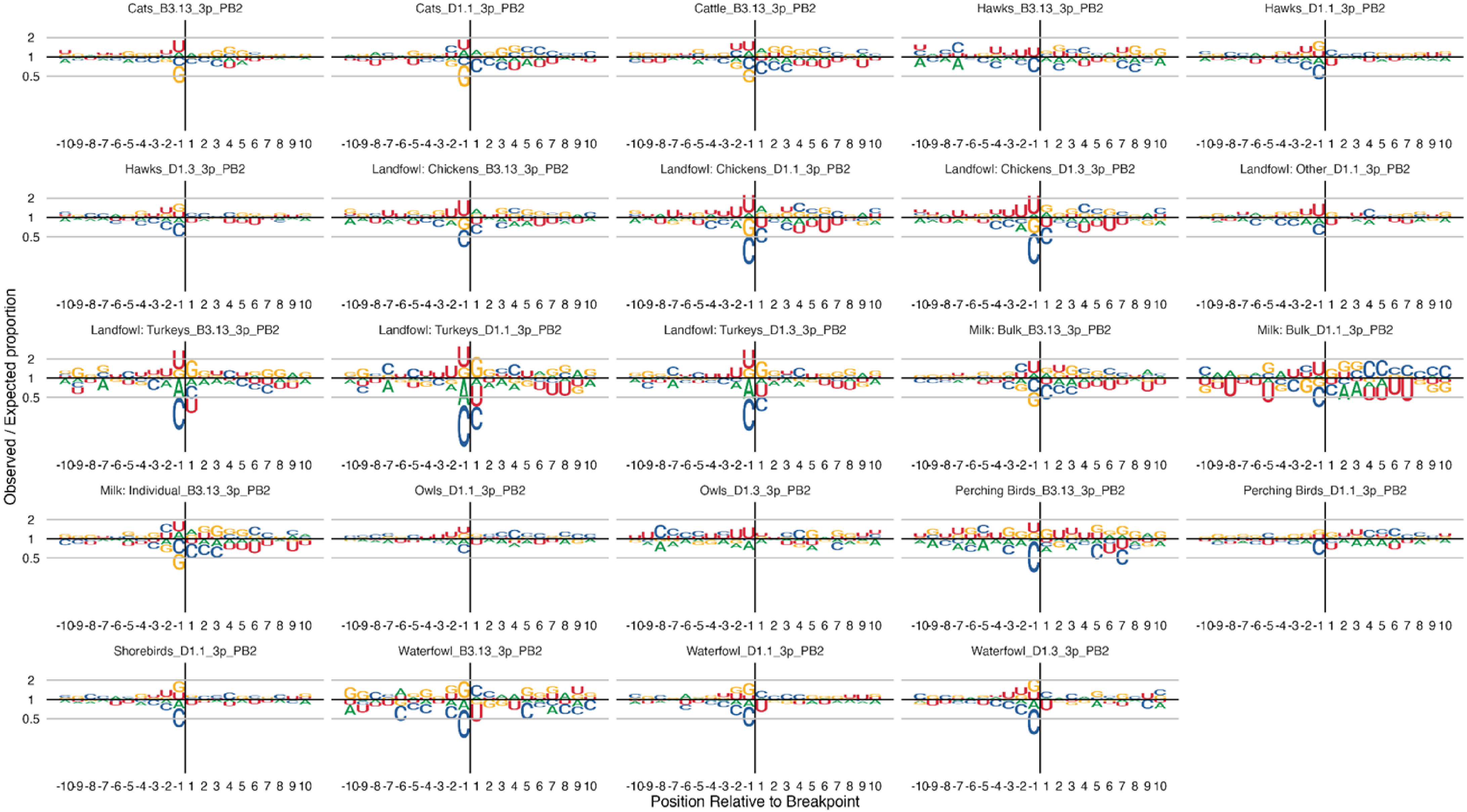


**Supplementary Figure 12**) Nucleotide enrichment for each base within 10bp of acceptor/3’ DelVG breakpoints in polymerase segment PB2, across host/segment/virus groups in which >100 DelVG events were found. Sequences are shown as in the positive sense antigenome. Enrichment is relative to average nucleotide content across the whole segment.

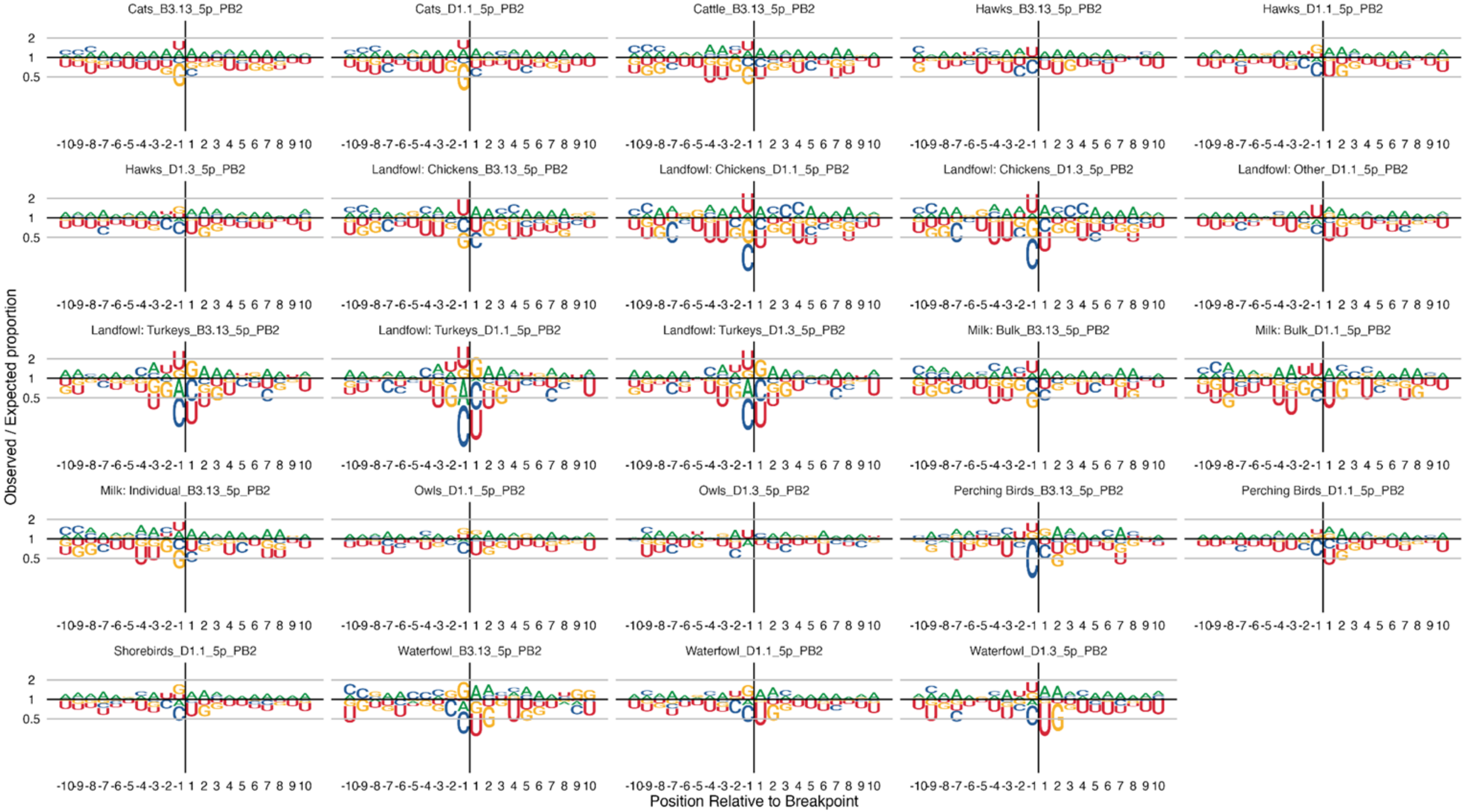


**Supplementary Figure 13**) Nucleotide enrichment for each base within 10bp of donor/5’ DelVG breakpoints in polymerase segment PB2, across host/segment/virus groups in which >100 DelVG events were found. Sequences are shown as in the positive sense antigenome. Enrichment is relative to average nucleotide content across the whole segment.

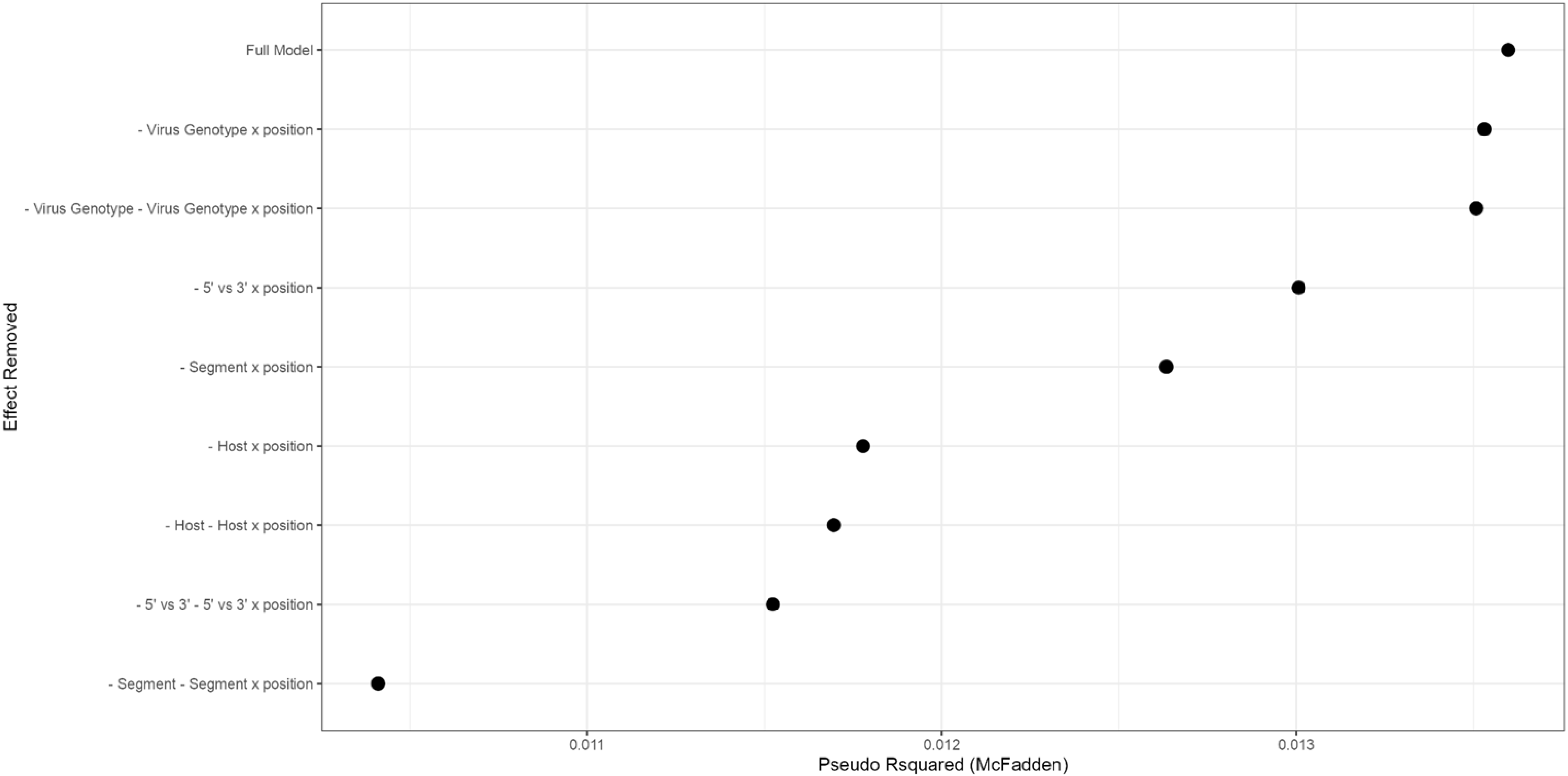


**Supplementary Figure 14**) The relative proportion of variation explained by each effect on Statistical Model 4 is tested by removing each effect, or pair of effects, individually from the model and comparing the reduction in Pseudo-Rsquared. Virus genotype has very little effect on breakpoint motifs while segment identity has a substantial effect on both nucleotide enrichment between positions (‘- Segment x position’) and overall nucleotide content within 10bp of DelVG breakpoints (‘- Segment’). Host has a substantial impact on nucleotide enrichment between positions (‘- Host x position’) but little effect on overall nucleotide content within 10bp of DelVG breakpoints (‘- Host’).

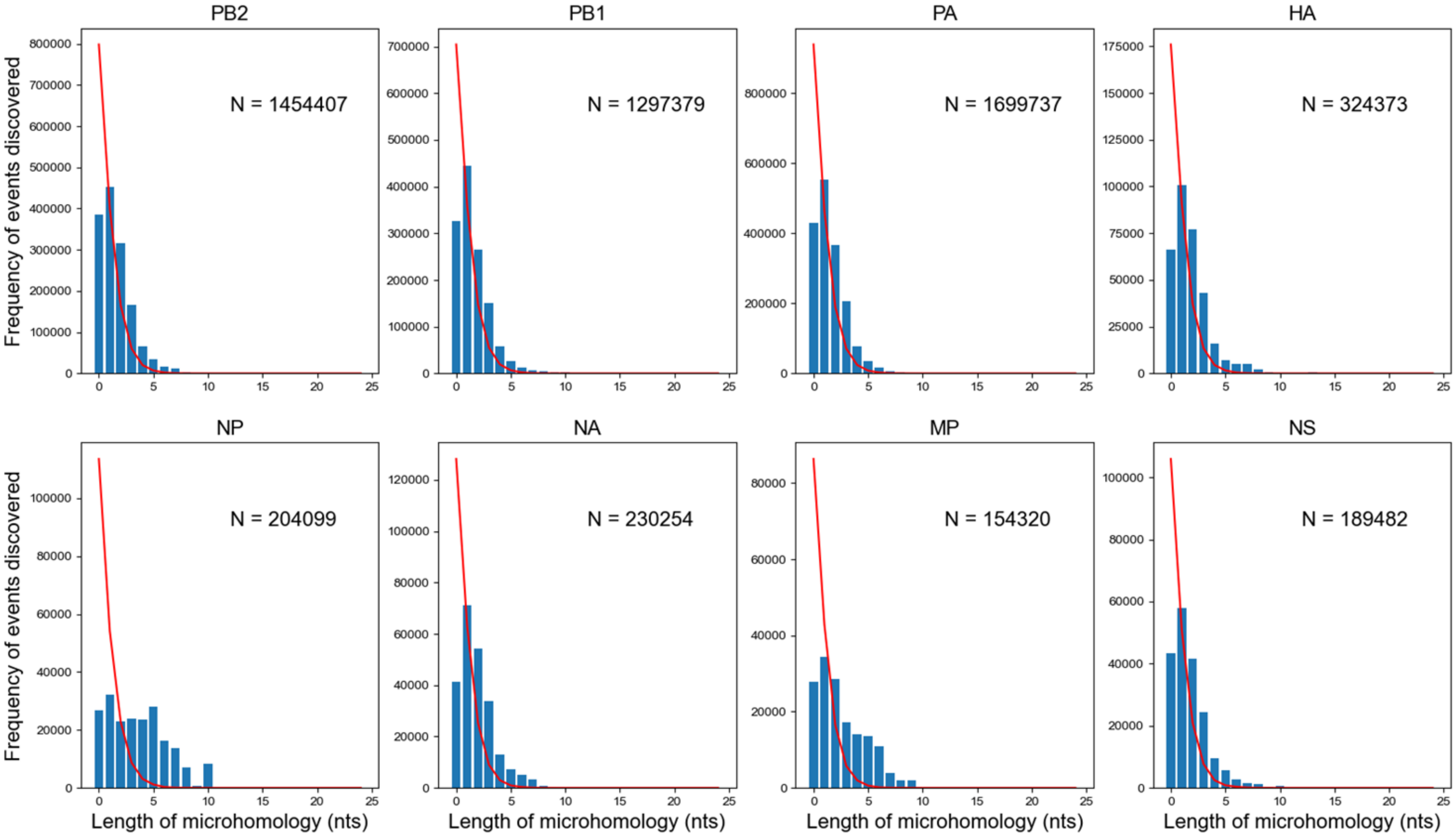


**Supplementary Figure 15**): Microhomology at junction sites is depicted for each segment. Histogram indicate the number of event (y-axis) with a different numbers of nucleotides of microhomology (x-axis) between start and stop sites of mapped recombination junctions. The red plots depict the expect trends if start and stop sites are selected from within each segment randomly to illustration over representation of events with microhomology >=2 nts and paucity of events with no microhomology (0 nts).

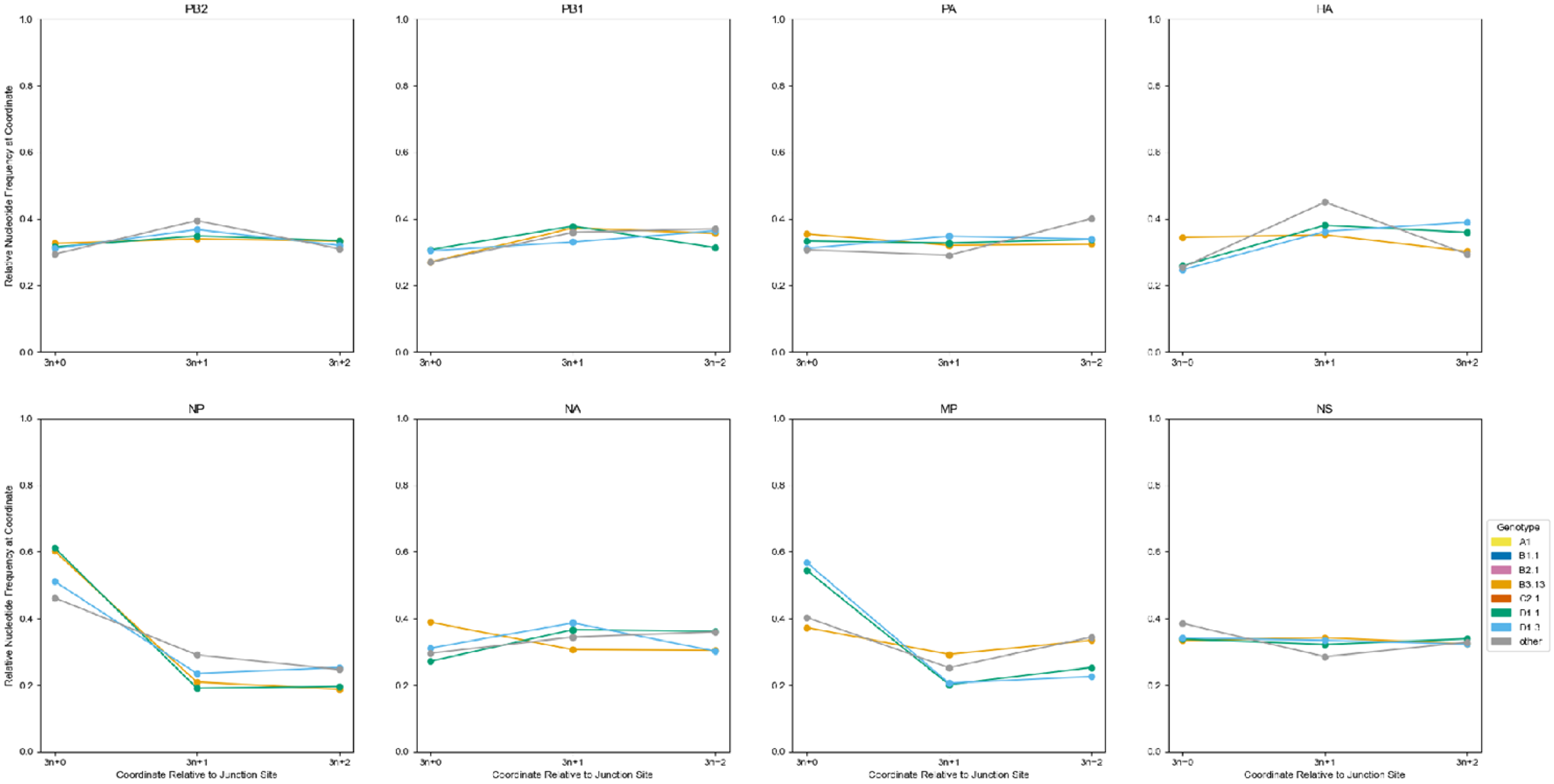


**Supplementary Figure 16**): Open reading frame (ORF) maintenance is illustrated for each genotype within each segment. Deletions of exact multiples of 3 (“3n+0”) are considered in-frame deletions. Each recombination event is weighted by the number of reads mapping to that event.

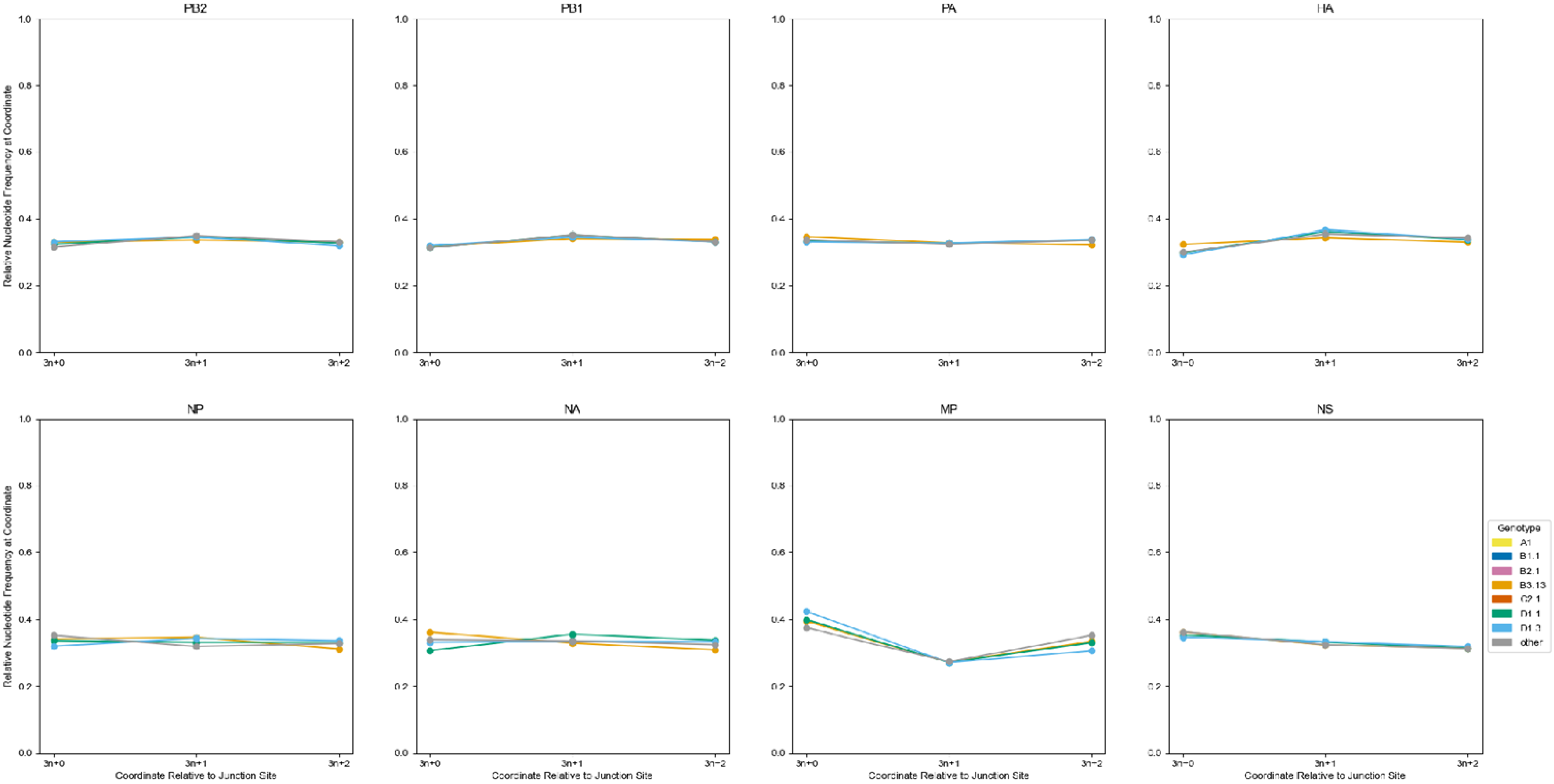


**Supplementary Figure 17**): Open reading frame (ORF) maintenance is illustrated for each genotype within each segment. Deletions of exact multiples of 3 (“3n+0”) are considered in-frame deletions. Each recombination event is unweighted and counted only once per sample in which it is present.

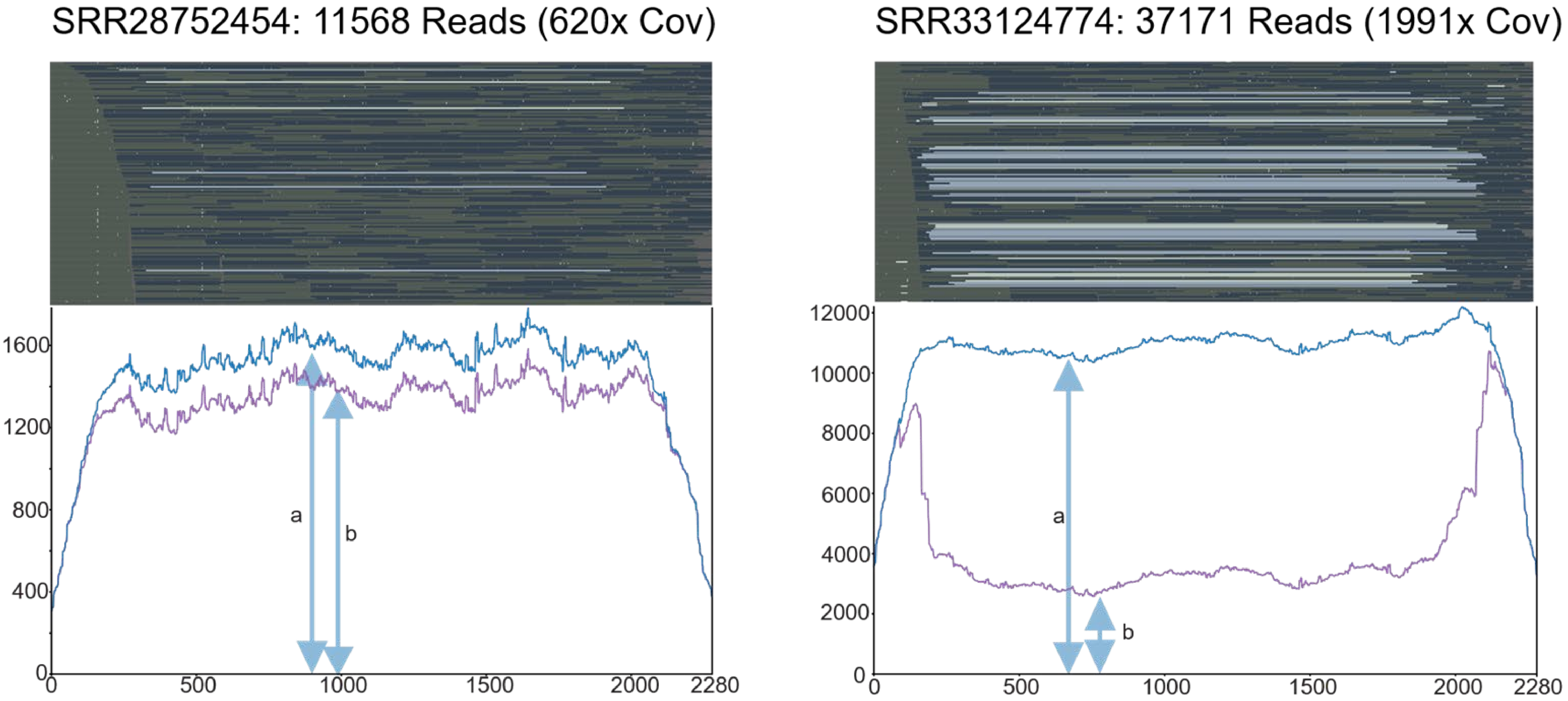


**Supplementary Figure 18**): ‘Defectiveness’ due to DelVGs is calculated by comparing read depth in the presence or absence of internal deletions. Read coverage over PB1 without gaps (blue) or with gaps (purple) is plotted for each sample. The ratio of coverage with gaps to coverage without gaps provides an estimate of ‘defectiveness’: $=(b-a)/a$.

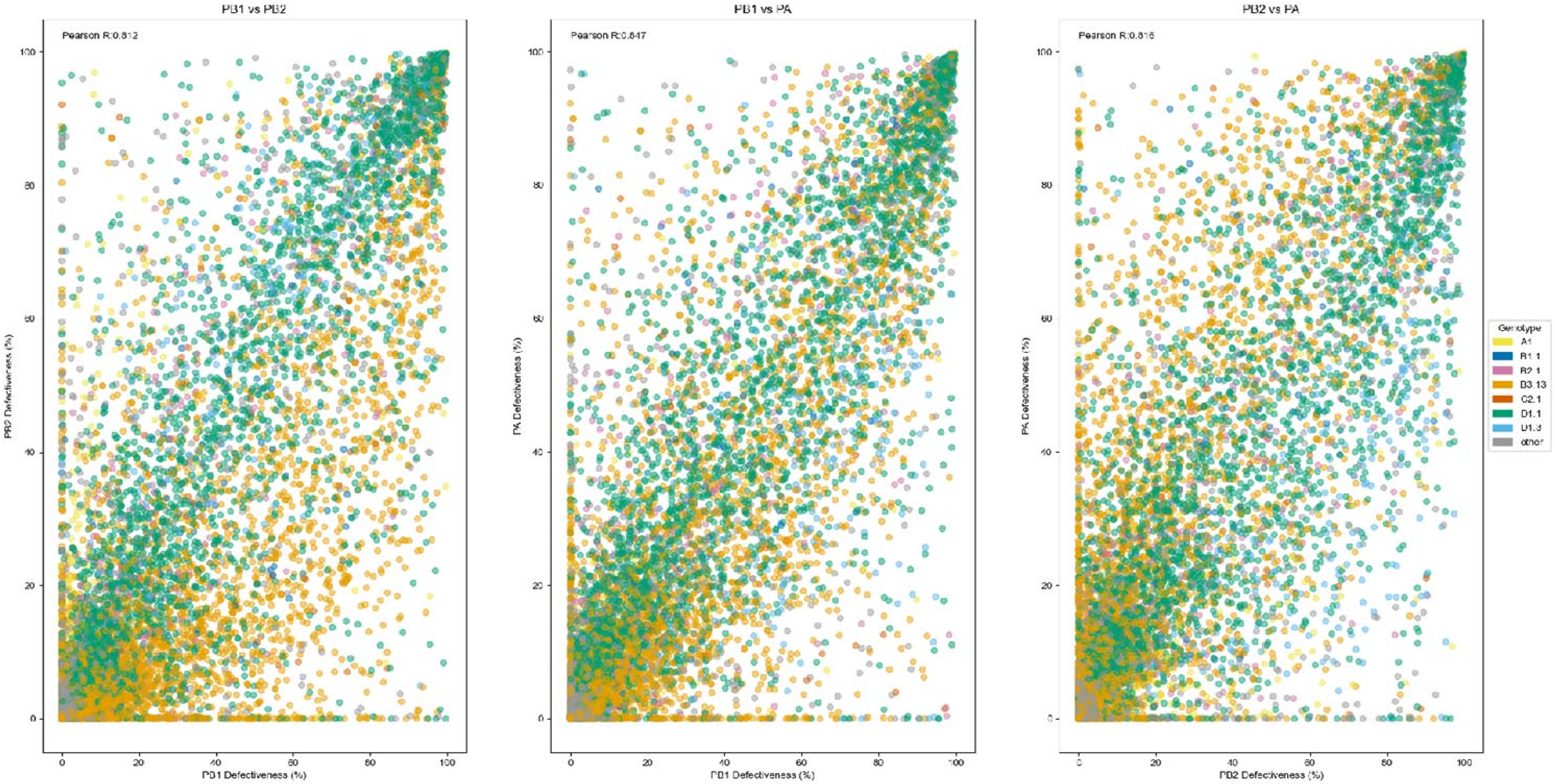


**Supplementary Figure 19**): Defectiveness is correlated between polymerase segments of the same sample. Defectiveness of either PB1, PB2, or PA are scatter-plotted. Point color denotes genotype. Raw, unadjusted, DVG abundances are shown here.

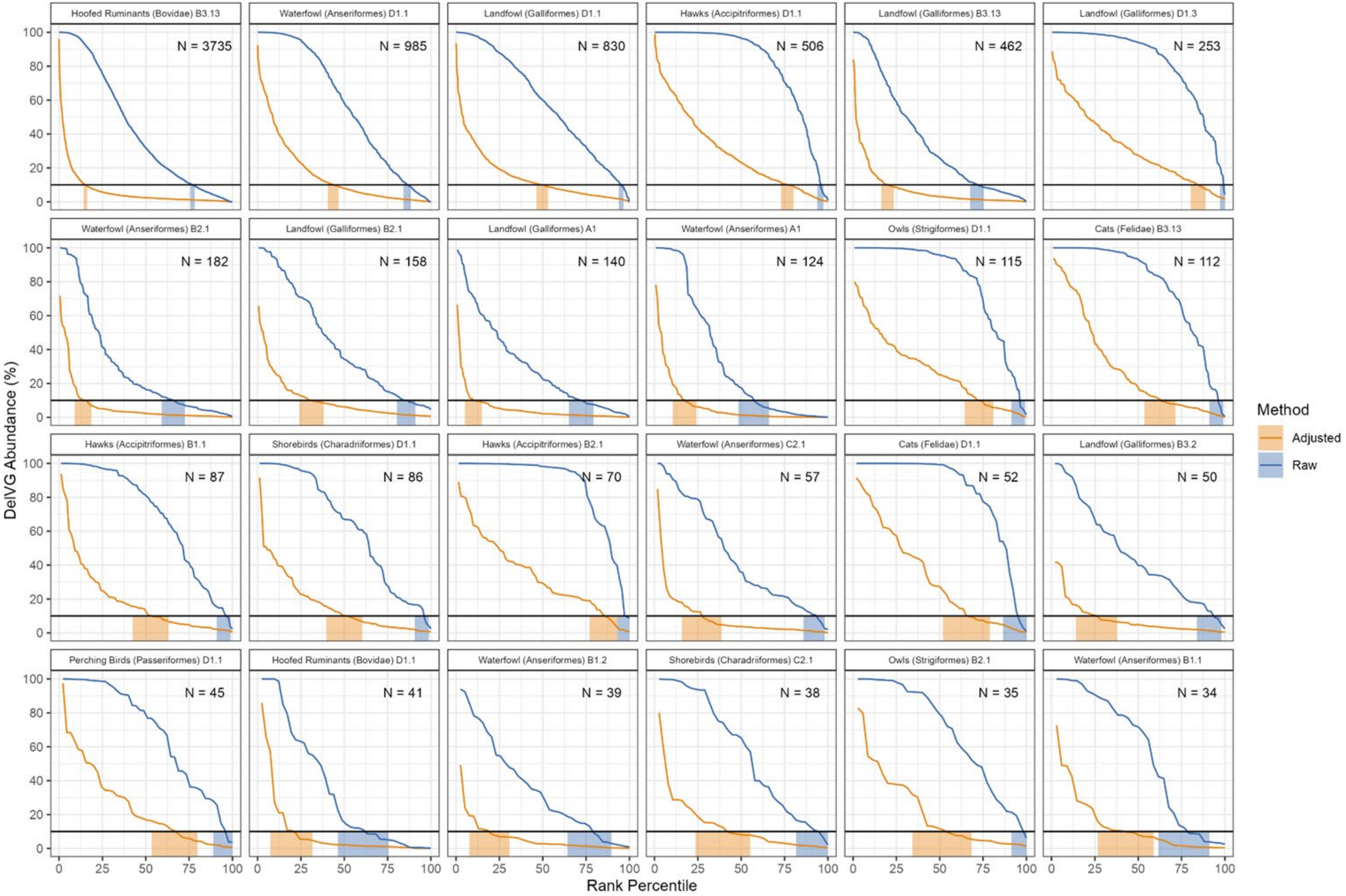


**Supplementary Figure 20**) Variation in DelVG abundance distributions between host/virus groups with >30 samples. As in main text figure 3 the proportion of samples with >10% DelVG abundance is shown by a coloured window on the x-axis representing a 95% confidence interval. The number of samples belonging to each host/virus group is shown in the upper right corner of each facet.

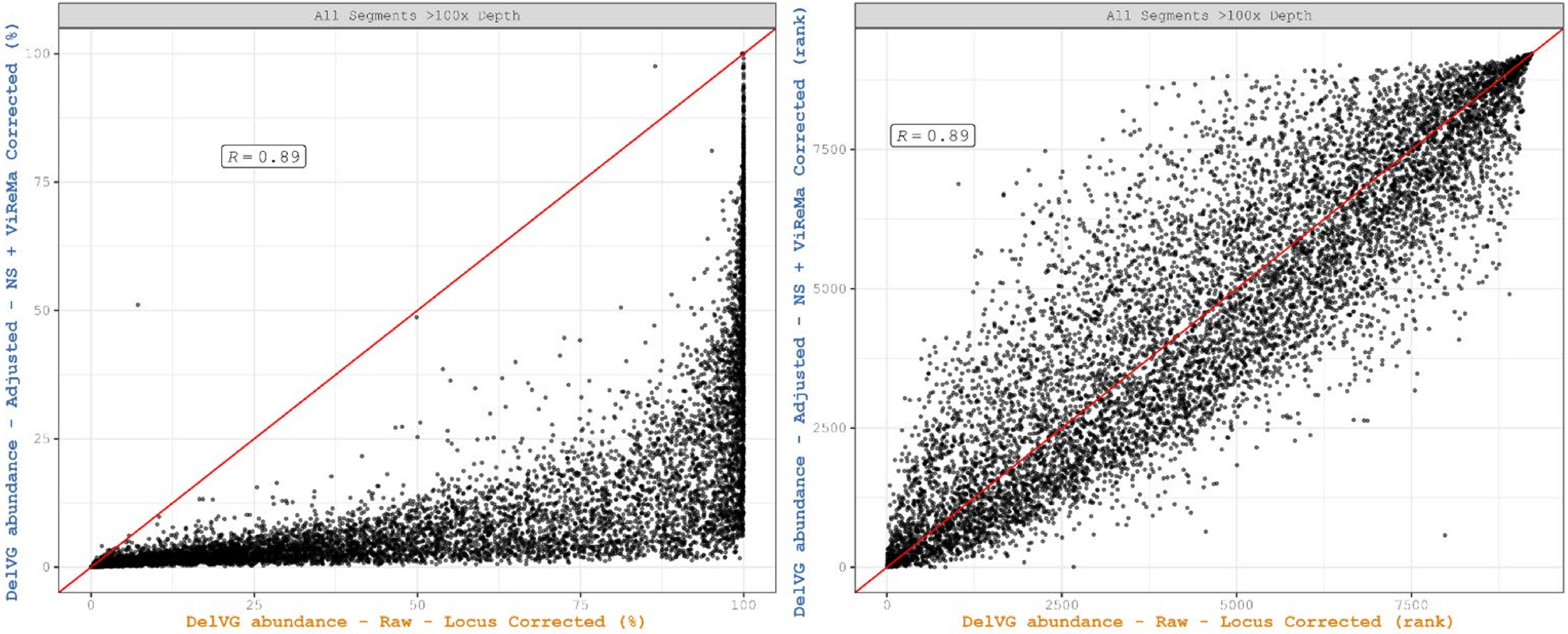


**Supplementary Figure 21**) DelVG abundances estimation by both ‘raw’ and ‘adjusted’ methods are in strong agreement. A sample with a high raw DelVG abundance is likely to have a high adjusted abundance and vice versa for low values. Spearman’s rho rank correlation coefficient is given for each panel. Test statistics are calculated using **`stat_cor`** in R package ggpubr.

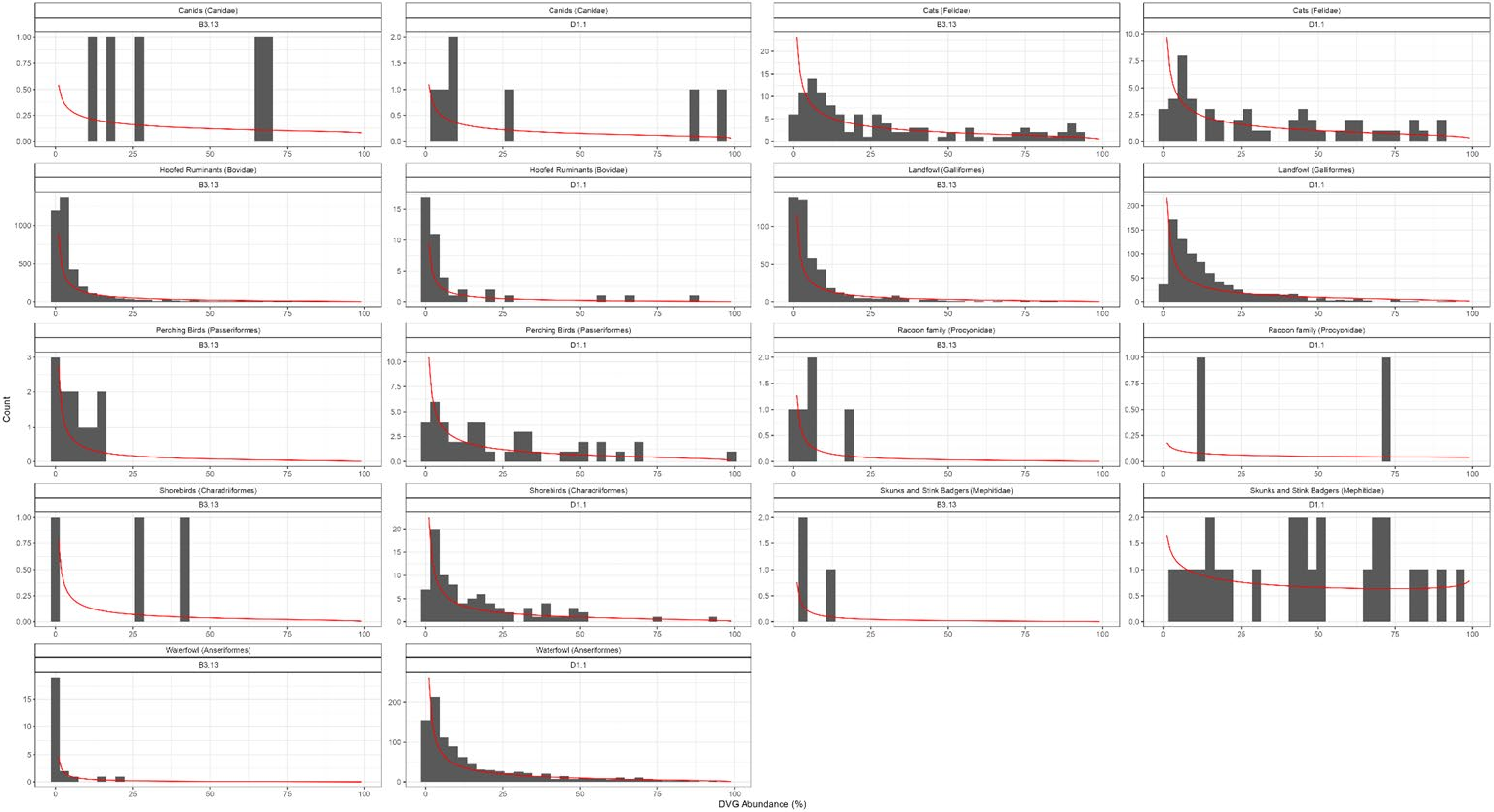


**Supplementary Figure 22**) Histograms of observed DelVG abundance distributions for each host/virus group in **Fig. 4** are shown alongside model fitted beta distributions (red lines - Adjusted DelVG abundance). For details on model see Supplementary Stats.

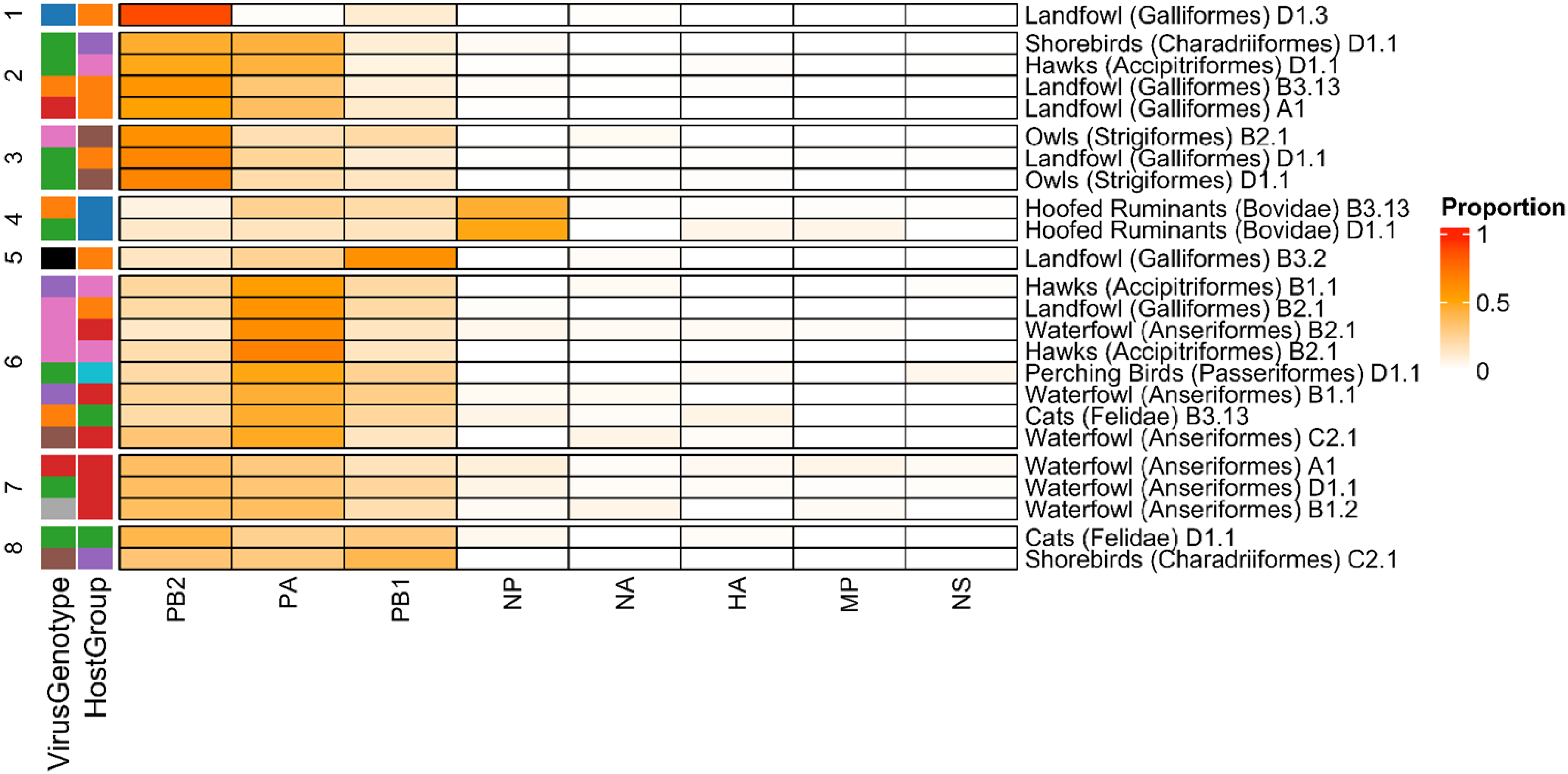


**Supplementary Figure 23**) Heatmap of the proportion of samples within each host/virus group (rows) by their most defective segment (columns). Host/virus groups are split into numbered clusters with similar DelVG signatures using hierarchical clustering implemented in R with ComplexHeatmap::Heatmap. Coloured markers on the far left show virus genotype and host group allowing host or virus groupings within clusters to be visually discerned e.g. cluster 7 contains only waterfowl groups while cluster 4 includes two Bovidae groups.

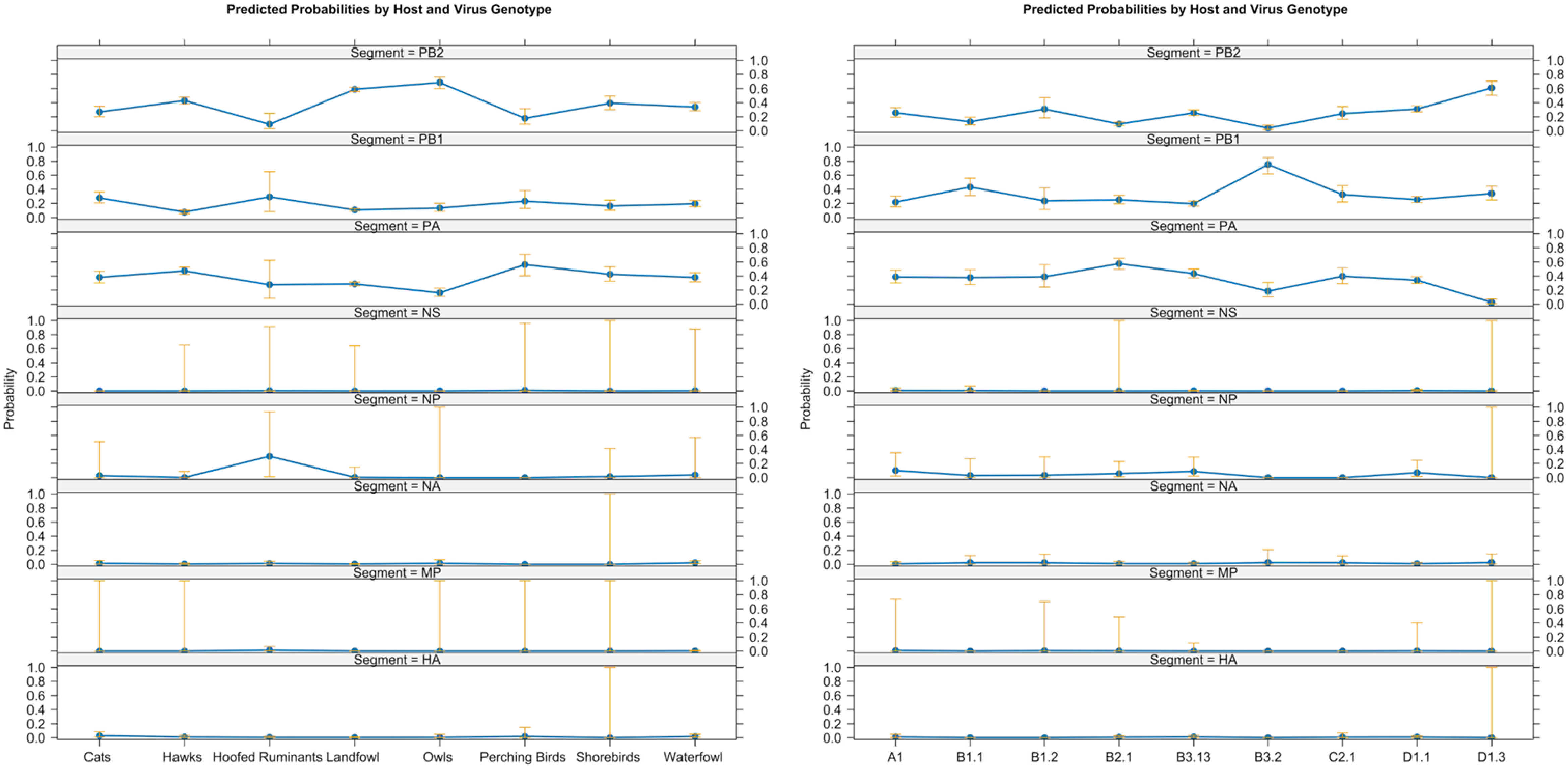


**Supplementary Figure 24**) Fitted probabilities and 95% confidence intervals for the probability of each segment being the most defective by host group (left) and viral genotype (right). In each column all 8 blue points will sum to one. See Supplementary Stats for details.

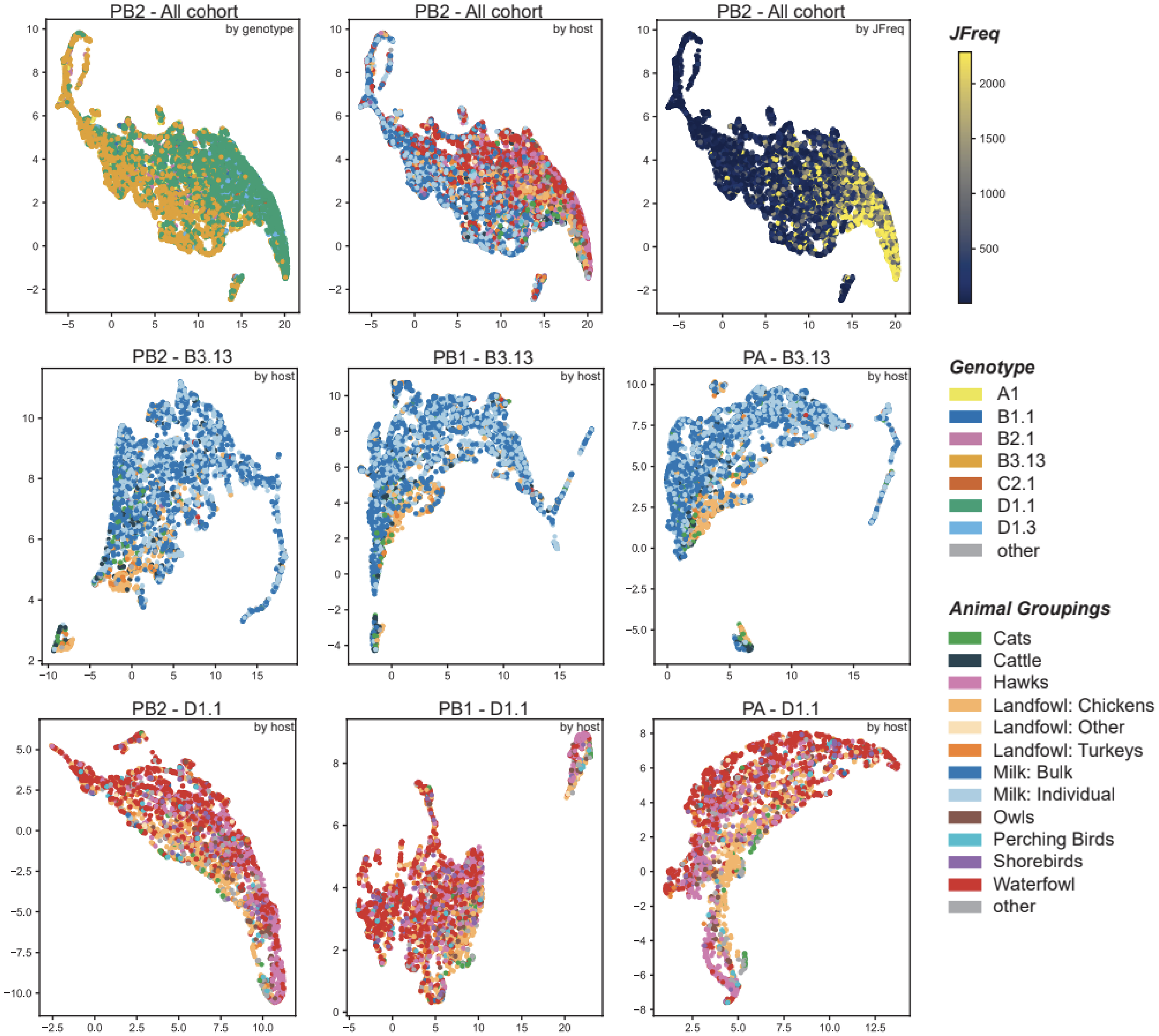


**Supplementary Figure 25):** UMAP plots of DelVG frequencies across H5N1 samples. **Top row**: DelVG profiles of PB2 segment from all 11092 samples from the cohort were clustered together. Points are either coloured by genotype, by host or by total JFreq (colour keys on right). **Middle row**: Only samples identified by GenoFlu as B3.13 were clustered for each of the polymerase segments (PB2, PB1 and PA). Each point is coloured by host origin (predominantly cattle/milk and chickens. **Bottom row**: Only samples identified by GenoFlu as D1.1 were clustered for each of the polymerase segments (PB2, PB1 and PA). Each point is coloured by host origin (predominantly waterfowl and landfowl.

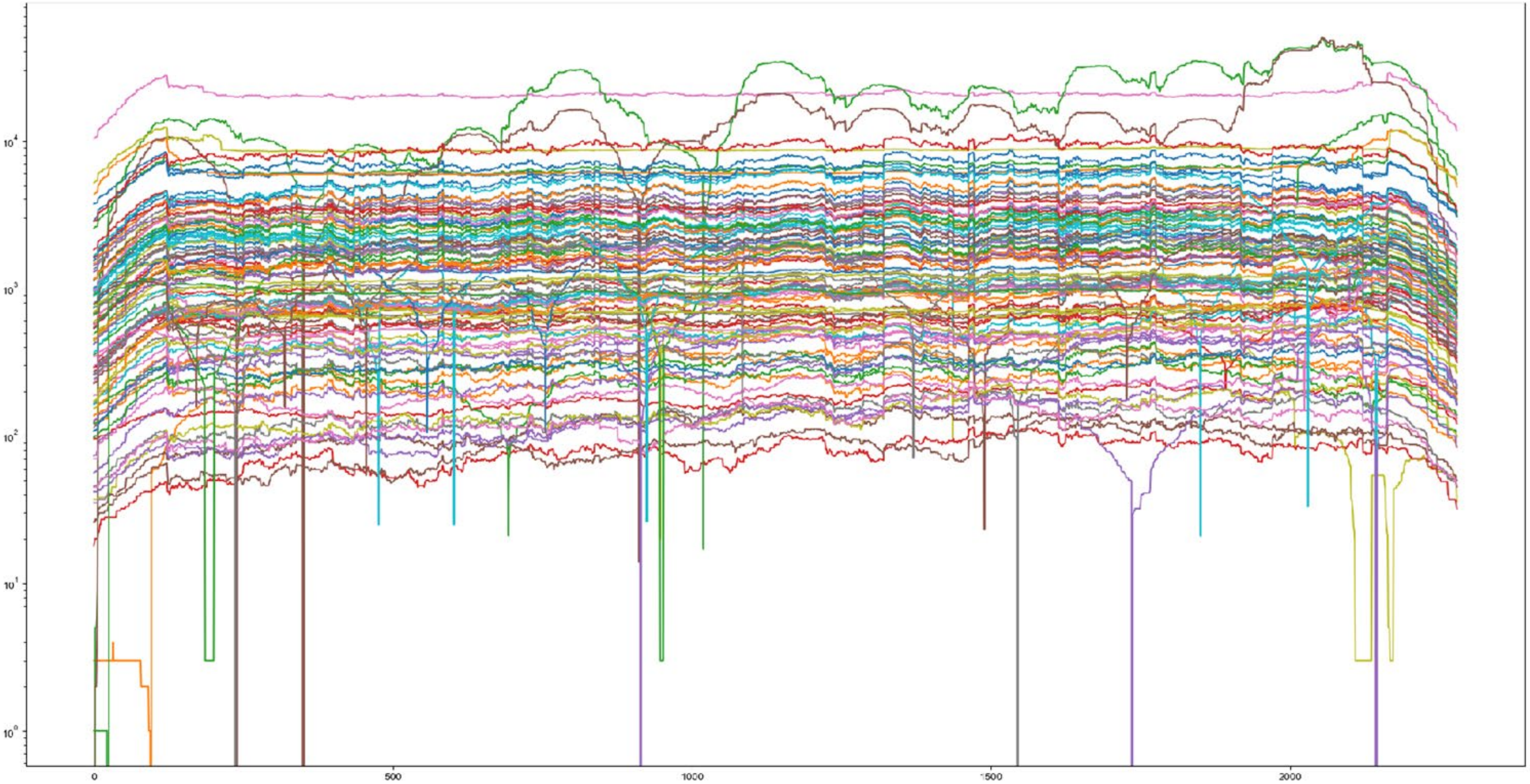


**Supplementary Figure 26)**: Read coverage over Segment PB1 after mapping with ViReMa for a random selection of 100 samples from the whole cohort. Each color denotes an individual sample.

| ***ViReMa Result*** | ***Junction Seqs*** | ***Recombinant Seq*** | ***Sample*** |
|---|---|---|---|
| **74^1218:7** | TGAAAT\|CAGAGC<br>ACAAAT\|CAGCGT | TGAAATCAGAGC | SRR30811295 (B3.13) |
| **73^1217:6** | TGAAA\|TCA**A**AGC<br>GCAAA\|TCAGCGT | TGAAATCAGAGC | SRR32654200 (D1.3) |
| **75^1219:5** | TGAAATC\|AGAGC<br>ACA**N**ATC\|AGCGT | TGAAATCAGAGC | SRR31605160 (B3.13) |
| | | **70-77^1214-1221:1143** | |

**Supplementary Figure 27**): Illustrative example of how single nucleotide variations between different samples can impact annotation of ViReMa-detected recombination events despite generating the same resultant recombinant sequence due to the presence of microhomology and thus ambiguity at the junction site.

### **Supplementary Statistics for** ‘Naturally occurring defective viral genomes of H5N1 avian influenza are highly diverse and encode signatures of host origins’

#### Model 1: Beta regression, Adjusted (NS-adjusted)

This model fits DelVG abundance as a function of virus genotype, host group and their interaction using a beta regression implemented by R package betareg with a logit link function. Only the mean and not the precision value are allowed to vary among groups. Coefficients and contrasts from this model are shown in main text figure 5. Reference levels are virus = B3.13 & host = Canids (Canidae).

Note that contrasts are given on the response scale calculated using R package emmeans.

##### Analysis of Deviance Table (Type II tests)

| | Df | Chisq | Pr(>Chisq) |
| --- | --- | --- | --- |
| **VirusGenotype** | 1 | 119 | 1.01E-27 |
| **HostGroup** | 8 | 425 | 8.18E-87 |
| **VirusGenotype:HostGroup** | 8 | 46.8 | 1.67E-07 |

##### Model Coefficients: mean (mu)

| | Estimate | Std. Error | z value | Pr(>\|z\|) |
| --- | --- | --- | --- | --- |
| **(Intercept)** | -0.514 | 0.35 | -1.47 | 0.143 |
| **VirusGenotypeD1.1** | -0.287 | 0.464 | -0.62 | 0.536 |
| **HostGroupCats (Felidae)** | -0.594 | 0.359 | -1.65 | 0.0981 |
| **HostGroupHoofed Ruminants (Bovidae)** | -1.84 | 0.351 | -5.25 | 1.51E-07 |
| **HostGroupLandfowl (Galliformes)** | -1.74 | 0.353 | -4.94 | 7.87E-07 |

| | | | | |
|---|---|---|---|---|
| **HostGroupPerching Birds (Passeriformes)** | -1.68 | 0.453 | -3.7 | 0.000215 |
| **HostGroupRacoon family (Procyonidae)** | -1.67 | 0.552 | -3.03 | 0.00245 |
| **HostGroupShorebirds (Charadriiformes)** | -1.07 | 0.622 | -1.72 | 0.085 |
| **HostGroupSkunks and Stink Badgers (Mephitidae)** | -1.7 | 0.654 | -2.59 | 0.00952 |
| **HostGroupWaterfowl (Anseriformes)** | -2.34 | 0.405 | -5.76 | 8.31E-09 |
| **VirusGenotypeD1.1:HostGroupCats (Felidae)** | 0.414 | 0.484 | 0.854 | 0.393 |
| **VirusGenotypeD1.1:HostGroupHoofed Ruminants (Bovidae)** | 0.2 | 0.488 | 0.41 | 0.682 |
| **VirusGenotypeD1.1:HostGroupLandfowl (Galliformes)** | 0.867 | 0.467 | 1.86 | 0.0635 |
| **VirusGenotypeD1.1:HostGroupPerching Birds (Passeriformes)** | 1.19 | 0.561 | 2.12 | 0.034 |
| **VirusGenotypeD1.1:HostGroupRacoon family (Procyonidae)** | 2.08 | 0.836 | 2.49 | 0.0127 |
| **VirusGenotypeD1.1:HostGroupShorebirds (Charadriiformes)** | 0.231 | 0.699 | 0.33 | 0.741 |
| **VirusGenotypeD1.1:HostGroupSkunks and Stink Badgers (Mephitidae)** | 2.3 | 0.737 | 3.12 | 0.0018 |
| **VirusGenotypeD1.1:HostGroupWaterfowl (Anseriformes)** | 1.32 | 0.507 | 2.6 | 0.00941 |

#### Model Coefficients: precision (phi)

| | Estimate | Std. Error | z value | $Pr(>\lvert z \rvert)$ |
|---|---|---|---|---|
| **(phi)** | 5.67 | 0.111 | 51.3 | 0 |

#### Diagnostic plots

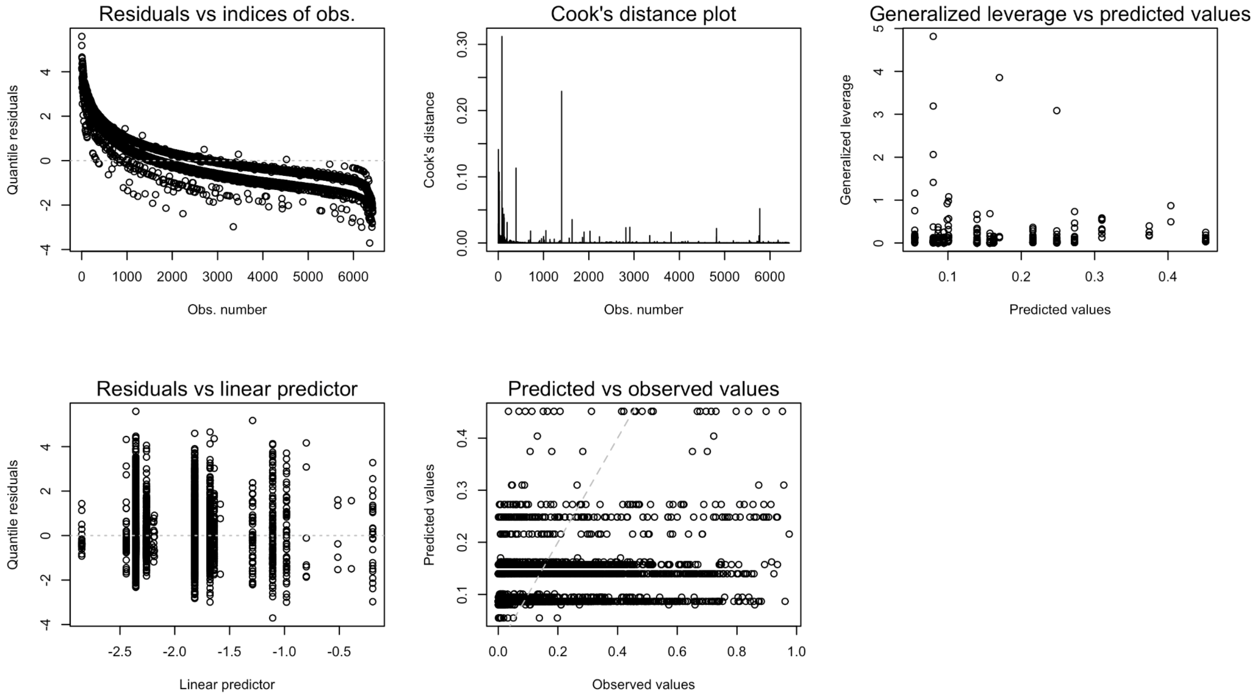


### Contrast table: Virus

| contrast | HostGroup | estimate | SE | df | z.ratio | p.value | p.value.fdr | ND1.1 | NB3.13 |
|---|---|---|---|---|---|---|---|---|---|
| **B3.13 - D1.1** | Canids (Canidae) | 0.0645 | 0.105 | Inf | 0.616 | 0.538 | 0.624 | 7 | 5 |
| **B3.13 - D1.1** | Cats (Felidae) | -0.0243 | 0.027 | Inf | -0.901 | 0.368 | 0.552 | 52 | 112 |
| **B3.13 - D1.1** | Hoofed Ruminants (Bovidae) | 0.00665 | 0.0113 | Inf | 0.59 | 0.555 | 0.624 | 41 | 3730 |
| **B3.13 - D1.1** | Landfowl (Galliformes) | -0.0626 | 0.00564 | Inf | -11.1 | 1.29E-28 | 1.16E-27 | 830 | 462 |
| **B3.13 - D1.1** | Perching Birds (Passeriformes) | -0.115 | 0.0338 | Inf | -3.41 | 0.000649 | 0.00146 | 45 | 11 |
| **B3.13 - D1.1** | Racoon family (Procyonidae) | -0.303 | 0.138 | Inf | -2.2 | 0.028 | 0.0504 | 2 | 5 |
| **B3.13 - D1.1** | Shorebirds (Charadriiformes) | 0.00784 | 0.0737 | Inf | 0.106 | 0.915 | 0.915 | 86 | 3 |
| **B3.13 - D1.1** | Skunks and Stink Badgers (Mephitidae) | -0.352 | 0.0623 | Inf | -5.66 | 1.52E-08 | 4.56E-08 | 25 | 3 |
| **B3.13 - D1.1** | Waterfowl (Anseriformes) | -0.0849 | 0.0111 | Inf | -7.65 | 2.05E-14 | 9.24E-14 | 985 | 24 |

### Contrast table: Host

| A | B | VirusGenotype | estimate | SE | df | z.ratio | p.value | p.value.fdr |
|---|---|---|---|---|---|---|---|---|
| **Canids (Canidae)** | Cats (Felidae) | B3.13 | 0.126 | 0.0834 | Inf | 1.51 | 0.131 | 0.196 |
| **Canids (Canidae)** | Hoofed Ruminants (Bovidae) | B3.13 | 0.288 | 0.0821 | Inf | 3.51 | 0.000454 | 0.00148 |
| **Canids (Canidae)** | Landfowl (Galliformes) | B3.13 | 0.28 | 0.0821 | Inf | 3.41 | 0.000661 | 0.0019 |
| **Canids (Canidae)** | Perching Birds (Passeriformes) | B3.13 | 0.274 | 0.0861 | Inf | 3.18 | 0.00146 | 0.00391 |
| **Canids (Canidae)** | Racoon family (Procyonidae) | B3.13 | 0.273 | 0.0907 | Inf | 3.01 | 0.00259 | 0.00658 |
| **Canids (Canidae)** | Shorebirds (Charadriiformes) | B3.13 | 0.204 | 0.11 | Inf | 1.86 | 0.0622 | 0.107 |
| **Canids (Canidae)** | Skunks and Stink Badgers (Mephitidae) | B3.13 | 0.275 | 0.0957 | Inf | 2.88 | 0.00399 | 0.00928 |
| **Canids (Canidae)** | Waterfowl (Anseriformes) | B3.13 | 0.32 | 0.0827 | Inf | 3.86 | 0.000112 | 0.000423 |
| **Cats (Felidae)** | Hoofed Ruminants (Bovidae) | B3.13 | 0.162 | 0.0148 | Inf | 10.9 | 6.91E-28 | 4.97E-26 |
| **Cats (Felidae)** | Landfowl (Galliformes) | B3.13 | 0.154 | 0.0152 | Inf | 10.1 | 5.28E-24 | 1.27E-22 |
| **Cats (Felidae)** | Perching Birds (Passeriformes) | B3.13 | 0.148 | 0.0299 | Inf | 4.95 | 7.61E-07 | 3.65E-06 |
| **Cats (Felidae)** | Racoon family (Procyonidae) | B3.13 | 0.147 | 0.0415 | Inf | 3.55 | 0.00038 | 0.0013 |
| **Cats (Felidae)** | Shorebirds (Charadriiformes) | B3.13 | 0.0782 | 0.074 | Inf | 1.06 | 0.291 | 0.395 |
| **Cats (Felidae)** | Skunks and Stink Badgers (Mephitidae) | B3.13 | 0.149 | 0.0514 | Inf | 2.91 | 0.00364 | 0.00873 |
| **Cats (Felidae)** | Waterfowl (Anseriformes) | B3.13 | 0.194 | 0.0181 | Inf | 10.7 | 1.04E-26 | 3.76E-25 |
| **Hoofed Ruminants (Bovidae)** | Landfowl (Galliformes) | B3.13 | -0.00803 | 0.00403 | Inf | -1.99 | 0.0463 | 0.0855 |
| **Hoofed Ruminants (Bovidae)** | Perching Birds (Passeriformes) | B3.13 | -0.0139 | 0.0261 | Inf | -0.533 | 0.594 | 0.69 |
| **Hoofed Ruminants (Bovidae)** | Racoon family (Procyonidae) | B3.13 | -0.0144 | 0.0388 | Inf | -0.371 | 0.71 | 0.803 |

| | | | | | | | | |
|---|---|---|---|---|---|---|---|---|
| **Hoofed Ruminants (Bovidae)** | Shorebirds (Charadriiformes) | B3.13 | -0.0835 | 0.0726 | Inf | -1.15 | 0.25 | 0.345 |
| **Hoofed Ruminants (Bovidae)** | Skunks and Stink Badgers (Mephitidae) | B3.13 | -0.0123 | 0.0492 | Inf | -0.25 | 0.802 | 0.875 |
| **Hoofed Ruminants (Bovidae)** | Waterfowl (Anseriformes) | B3.13 | 0.0319 | 0.0106 | Inf | 3.01 | 0.00265 | 0.00658 |
| **Landfowl (Galliformes)** | Perching Birds (Passeriformes) | B3.13 | -0.00585 | 0.0263 | Inf | -0.223 | 0.824 | 0.885 |
| **Landfowl (Galliformes)** | Racoon family (Procyonidae) | B3.13 | -0.00637 | 0.0389 | Inf | -0.164 | 0.87 | 0.921 |
| **Landfowl (Galliformes)** | Shorebirds (Charadriiformes) | B3.13 | -0.0755 | 0.0726 | Inf | -1.04 | 0.299 | 0.398 |
| **Landfowl (Galliformes)** | Skunks and Stink Badgers (Mephitidae) | B3.13 | -0.0043 | 0.0494 | Inf | -0.087 | 0.931 | 0.971 |
| **Landfowl (Galliformes)** | Waterfowl (Anseriformes) | B3.13 | 0.0399 | 0.0112 | Inf | 3.56 | 0.000369 | 0.0013 |
| **Perching Birds (Passeriformes)** | Racoon family (Procyonidae) | B3.13 | -0.000522 | 0.0467 | Inf | -0.0112 | 0.991 | 0.991 |
| **Perching Birds (Passeriformes)** | Shorebirds (Charadriiformes) | B3.13 | -0.0697 | 0.0771 | Inf | -0.904 | 0.366 | 0.471 |
| **Perching Birds (Passeriformes)** | Skunks and Stink Badgers (Mephitidae) | B3.13 | 0.00156 | 0.0557 | Inf | 0.0279 | 0.978 | 0.991 |
| **Perching Birds (Passeriformes)** | Waterfowl (Anseriformes) | B3.13 | 0.0457 | 0.0281 | Inf | 1.63 | 0.103 | 0.162 |
| **Racoon family (Procyonidae)** | Shorebirds (Charadriiformes) | B3.13 | -0.0691 | 0.0822 | Inf | -0.841 | 0.401 | 0.497 |
| **Racoon family (Procyonidae)** | Skunks and Stink Badgers (Mephitidae) | B3.13 | 0.00208 | 0.0626 | Inf | 0.0332 | 0.974 | 0.991 |
| **Racoon family (Procyonidae)** | Waterfowl (Anseriformes) | B3.13 | 0.0463 | 0.0402 | Inf | 1.15 | 0.249 | 0.345 |
| **Shorebirds (Charadriiformes)** | Skunks and Stink Badgers (Mephitidae) | B3.13 | 0.0712 | 0.0877 | Inf | 0.812 | 0.417 | 0.508 |
| **Shorebirds (Charadriiformes)** | Waterfowl (Anseriformes) | B3.13 | 0.115 | 0.0733 | Inf | 1.57 | 0.115 | 0.177 |
| **Skunks and Stink Badgers (Mephitidae)** | Waterfowl (Anseriformes) | B3.13 | 0.0442 | 0.0503 | Inf | 0.878 | 0.38 | 0.48 |
| **Canids (Canidae)** | Cats (Felidae) | D1.1 | 0.0372 | 0.0688 | Inf | 0.54 | 0.589 | 0.69 |
| **Canids (Canidae)** | Hoofed Ruminants (Bovidae) | D1.1 | 0.23 | 0.066 | Inf | 3.48 | 0.000494 | 0.00148 |

| | | | | | | | | |
|---|---|---|---|---|---|---|---|---|
| **Canids (Canidae)** | Landfowl (Galliformes) | D1.1 | 0.153 | 0.0651 | Inf | 2.34 | 0.0192 | 0.0395 |
| **Canids (Canidae)** | Perching Birds (Passeriformes) | D1.1 | 0.0941 | 0.0685 | Inf | 1.37 | 0.17 | 0.244 |
| **Canids (Canidae)** | Racoon family (Procyonidae) | D1.1 | -0.094 | 0.147 | Inf | -0.638 | 0.524 | 0.628 |
| **Canids (Canidae)** | Shorebirds (Charadriiformes) | D1.1 | 0.148 | 0.0663 | Inf | 2.22 | 0.0262 | 0.0523 |
| **Canids (Canidae)** | Skunks and Stink Badgers (Mephitidae) | D1.1 | -0.142 | 0.0754 | Inf | -1.88 | 0.0604 | 0.107 |
| **Canids (Canidae)** | Waterfowl (Anseriformes) | D1.1 | 0.17 | 0.0651 | Inf | 2.61 | 0.00895 | 0.0195 |
| **Cats (Felidae)** | Hoofed Ruminants (Bovidae) | D1.1 | 0.193 | 0.0252 | Inf | 7.64 | 2.14E-14 | 2.2E-13 |
| **Cats (Felidae)** | Landfowl (Galliformes) | D1.1 | 0.115 | 0.023 | Inf | 5.02 | 5.08E-07 | 2.61E-06 |
| **Cats (Felidae)** | Perching Birds (Passeriformes) | D1.1 | 0.0569 | 0.0312 | Inf | 1.82 | 0.0687 | 0.113 |
| **Cats (Felidae)** | Racoon family (Procyonidae) | D1.1 | -0.131 | 0.134 | Inf | -0.978 | 0.328 | 0.43 |
| **Cats (Felidae)** | Shorebirds (Charadriiformes) | D1.1 | 0.11 | 0.0261 | Inf | 4.22 | 2.44E-05 | 0.000103 |
| **Cats (Felidae)** | Skunks and Stink Badgers (Mephitidae) | D1.1 | -0.179 | 0.0443 | Inf | -4.03 | 5.53E-05 | 0.000221 |
| **Cats (Felidae)** | Waterfowl (Anseriformes) | D1.1 | 0.133 | 0.0229 | Inf | 5.82 | 5.95E-09 | 4.28E-08 |
| **Hoofed Ruminants (Bovidae)** | Landfowl (Galliformes) | D1.1 | -0.0773 | 0.0119 | Inf | -6.47 | 9.56E-11 | 7.65E-10 |
| **Hoofed Ruminants (Bovidae)** | Perching Birds (Passeriformes) | D1.1 | -0.136 | 0.0243 | Inf | -5.59 | 2.3E-08 | 1.51E-07 |
| **Hoofed Ruminants (Bovidae)** | Racoon family (Procyonidae) | D1.1 | -0.324 | 0.133 | Inf | -2.44 | 0.0147 | 0.0311 |
| **Hoofed Ruminants (Bovidae)** | Shorebirds (Charadriiformes) | D1.1 | -0.0824 | 0.0173 | Inf | -4.77 | 1.85E-06 | 8.32E-06 |
| **Hoofed Ruminants (Bovidae)** | Skunks and Stink Badgers (Mephitidae) | D1.1 | -0.371 | 0.0398 | Inf | -9.34 | 9.47E-21 | 1.7E-19 |

| | | | | | | | | |
|---|---|---|---|---|---|---|---|---|
| **Hoofed Ruminants (Bovidae)** | Waterfowl (Anseriformes) | D1.1 | -0.0597 | 0.0117 | Inf | -5.08 | 3.71E-07 | 2.05E-06 |
| **Landfowl (Galliformes)** | Perching Birds (Passeriformes) | D1.1 | -0.0585 | 0.022 | Inf | -2.66 | 0.00774 | 0.0174 |
| **Landfowl (Galliformes)** | Racoon family (Procyonidae) | D1.1 | -0.247 | 0.132 | Inf | -1.86 | 0.0624 | 0.107 |
| **Landfowl (Galliformes)** | Shorebirds (Charadriiformes) | D1.1 | -0.00506 | 0.0138 | Inf | -0.367 | 0.714 | 0.803 |
| **Landfowl (Galliformes)** | Skunks and Stink Badgers (Mephitidae) | D1.1 | -0.294 | 0.0384 | Inf | -7.66 | 1.8E-14 | 2.16E-13 |
| **Landfowl (Galliformes)** | Waterfowl (Anseriformes) | D1.1 | 0.0176 | 0.00543 | Inf | 3.25 | 0.00116 | 0.00321 |
| **Perching Birds (Passeriformes)** | Racoon family (Procyonidae) | D1.1 | -0.188 | 0.134 | Inf | -1.4 | 0.16 | 0.236 |
| **Perching Birds (Passeriformes)** | Shorebirds (Charadriiformes) | D1.1 | 0.0534 | 0.0253 | Inf | 2.12 | 0.0344 | 0.0669 |
| **Perching Birds (Passeriformes)** | Skunks and Stink Badgers (Mephitidae) | D1.1 | -0.236 | 0.0438 | Inf | -5.38 | 7.61E-08 | 4.56E-07 |
| **Perching Birds (Passeriformes)** | Waterfowl (Anseriformes) | D1.1 | 0.0761 | 0.0219 | Inf | 3.48 | 0.000494 | 0.00148 |
| **Racoon family (Procyonidae)** | Shorebirds (Charadriiformes) | D1.1 | 0.242 | 0.133 | Inf | 1.82 | 0.0692 | 0.113 |
| **Racoon family (Procyonidae)** | Skunks and Stink Badgers (Mephitidae) | D1.1 | -0.0476 | 0.138 | Inf | -0.346 | 0.73 | 0.808 |
| **Racoon family (Procyonidae)** | Waterfowl (Anseriformes) | D1.1 | 0.264 | 0.132 | Inf | 2 | 0.0458 | 0.0855 |
| **Shorebirds (Charadriiformes)** | Skunks and Stink Badgers (Mephitidae) | D1.1 | -0.289 | 0.0404 | Inf | -7.16 | 7.87E-13 | 7.08E-12 |
| **Shorebirds (Charadriiformes)** | Waterfowl (Anseriformes) | D1.1 | 0.0227 | 0.0136 | Inf | 1.67 | 0.0952 | 0.152 |
| **Skunks and Stink Badgers (Mephitidae)** | Waterfowl (Anseriformes) | D1.1 | 0.312 | 0.0383 | Inf | 8.14 | 4.04E-16 | 5.82E-15 |

### Model 2: Beta regression, Raw (locus-adjusted)

This model is the same as model 1 with the independent variable now being raw rather than adjusted DVG abundance values. 2 of 6,425 data points are removed for having Raw DVG abundance values of 0 or 1 as these cannot be modelled by a beta distribution.

### Analysis of Deviance Table (Type II tests)

| | Df | Chisq | Pr(>Chisq) |
|---|---|---|---|
| **VirusGenotype** | 1 | 85.8 | 2E-20 |
| **HostGroup** | 8 | 263 | 2.49E-52 |
| **VirusGenotype:HostGroup** | 8 | 43.1 | 8.25E-07 |

### Model Coefficients: mean (mu)

| | Estimate | Std. Error | z value | Pr(>\|z\|) |
|---|---|---|---|---|
| **(Intercept)** | 2 | 0.495 | 4.03 | 5.47E-05 |
| **VirusGenotypeD1.1** | -0.192 | 0.652 | -0.295 | 0.768 |
| **HostGroupCats (Felidae)** | -0.767 | 0.507 | -1.51 | 0.131 |
| **HostGroupHoofed Ruminants (Bovidae)** | -2.07 | 0.496 | -4.18 | 2.86E-05 |
| **HostGroupLandfowl (Galliformes)** | -2.25 | 0.499 | -4.51 | 6.47E-06 |
| **HostGroupPerching Birds (Passeriformes)** | -1.96 | 0.624 | -3.14 | 0.00172 |
| **HostGroupRacoon family (Procyonidae)** | -2.19 | 0.749 | -2.92 | 0.00351 |
| **HostGroupShorebirds (Charadriiformes)** | -1.36 | 0.868 | -1.57 | 0.116 |
| **HostGroupSkunks and Stink Badgers (Mephitidae)** | -2.27 | 0.877 | -2.59 | 0.00951 |
| **HostGroupWaterfowl (Anseriformes)** | -3.05 | 0.553 | -5.52 | 3.38E-08 |
| **VirusGenotypeD1.1:HostGroupCats (Felidae)** | 0.504 | 0.681 | 0.741 | 0.459 |
| **VirusGenotypeD1.1:HostGroupHoofed Ruminants (Bovidae)** | -0.0488 | 0.681 | -0.0716 | 0.943 |
| **VirusGenotypeD1.1:HostGroupLandfowl (Galliformes)** | 0.81 | 0.656 | 1.23 | 0.217 |
| **VirusGenotypeD1.1:HostGroupPerching Birds (Passeriformes)** | 0.941 | 0.776 | 1.21 | 0.225 |
| **VirusGenotypeD1.1:HostGroupRacoon family (Procyonidae)** | 2.47 | 1.16 | 2.13 | 0.033 |
| **VirusGenotypeD1.1:HostGroupShorebirds (Charadriiformes)** | 0.212 | 0.975 | 0.218 | 0.828 |

| | | | | |
|---|---|---|---|---|
| **VirusGenotypeD1.1:HostGroupSkunks and Stink Badgers (Mephitidae)** | 2.42 | 1 | 2.42 | 0.0156 |
| **VirusGenotypeD1.1:HostGroupWaterfowl (Anseriformes)** | 1.69 | 0.698 | 2.42 | 0.0155 |

### Model Coefficients: precision (phi)

| | Estimate | Std. Error | z value | Pr(>\|z\|) |
|---|---|---|---|---|
| **(phi)** | 1.08 | 0.0152 | 70.9 | 0 |

### Diagnostic plots

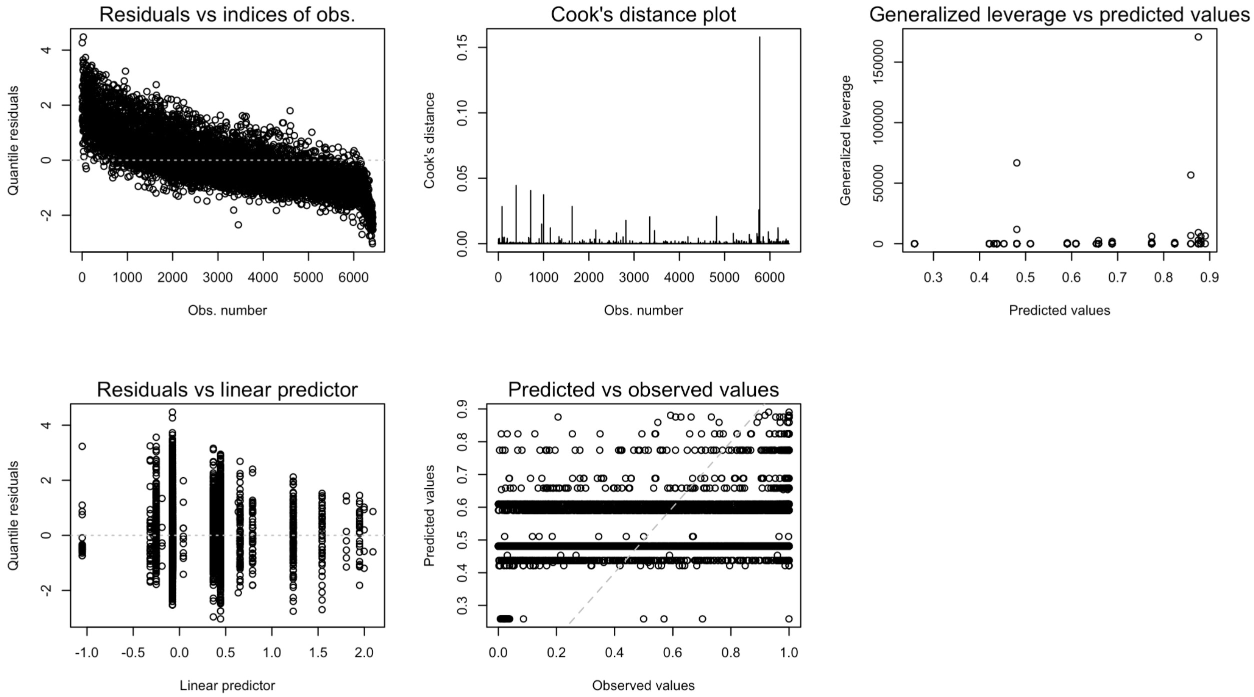

### Model 3: Multinomial (nnet), Most Defective Segment

This multinomial model fits the most deleted segment as a product of Virus Genotype and host group (‘HostFig’). The model is specified in R as:

```
nnet::multinom(data=PolMod.df.2,
    formula=Segment~HostFig+VirusGenotype)
```

#### Analysis of Deviance Table (Type II tests)

| | LR Chisq | Df | Pr(>Chisq) |
|---|---|---|---|
| **HostFig** | 1450 | 49 | 1.91E-272 |
| **VirusGenotype** | 498 | 56 | 3.18E-72 |

#### Model Coefficients

Log odds and standard errors for each segment being the most deleted relative to HA (reference level) are given in the below table.
Reference levels are Cats (Host) and A1 (VirusGenotype).

| Log Odds | MP | NA | NP | NS | PA | PB1 | PB2 |
|---|---|---|---|---|---|---|---|
| **(Intercept)** | -5.39 | -1.65 | 0.321 | -12.6 | 2.15 | 1.75 | 1.74 |
| **HostFigHawks** | -13.9 | -0.233 | -1.55 | 11.3 | 1.23 | -0.27 | 1.48 |
| **HostFigHoofed Ruminants** | 8.87 | 1.62 | 4.12 | 13.9 | 1.45 | 1.82 | 0.706 |
| **HostFigLandfowl** | 5.56 | 0.885 | 0.295 | 12.4 | 1.76 | 1.09 | 2.83 |
| **HostFigOwls** | -3.17 | 1.67 | -7.56 | -3.61 | 0.776 | 0.921 | 2.58 |
| **HostFigPerching Birds** | -1.12 | -8.64 | -10.3 | 13.3 | 0.806 | 0.242 | 0.00703 |
| **HostFigShorebirds** | -2.6 | -4.16 | 7.73 | -2.78 | 8.43 | 7.79 | 8.7 |
| **HostFigWaterfowl** | 5.85 | 0.974 | 0.771 | 12.2 | 0.488 | 0.132 | 0.725 |
| **VirusGenotypeB1.1** | -4.65 | 13.1 | 10.5 | 11.5 | 11.7 | 12.4 | 11 |
| **VirusGenotypeB1.2** | 11.8 | 13.6 | 11.1 | -6.51 | 12.2 | 12.3 | 12.4 |
| **VirusGenotypeB2.1** | -0.681 | 0.92 | -0.105 | -9.72 | 0.846 | 0.593 | -0.531 |
| **VirusGenotypeB3.13** | -3.08 | 0.338 | -0.219 | -1.29 | 0.035 | -0.188 | -0.0824 |
| **VirusGenotypeB3.2** | -6.91 | 11.5 | -5.05 | -4.99 | 9.29 | 11.3 | 8.1 |
| **VirusGenotypeC2.1** | -11.3 | 1.78 | -17 | -13.5 | 0.433 | 0.807 | 0.362 |

| | | | | | | | |
|---|---|---|---|---|---|---|---|
| **VirusGenotypeD1.1** | -1.09 | 0.554 | -0.0968 | -0.0881 | 0.133 | 0.41 | 0.455 |
| **VirusGenotypeD1.3** | -5.27 | 6.76 | -3.44 | -5.28 | 2.49 | 5.72 | 6.14 |

| Std Errors | MP | NA | NP | NS | PA | PB1 | PB2 |
|---|---|---|---|---|---|---|---|
| **(Intercept)** | 16.3 | 1.34 | 0.908 | 0.722 | 0.771 | 0.789 | 0.773 |
| **HostFigHawks** | 0.00045 | 1.26 | 1.06 | 0.784 | 0.694 | 0.713 | 0.697 |
| **HostFigHoofed Ruminants** | 16.3 | 0.877 | 0.575 | 0.912 | 0.467 | 0.48 | 0.479 |
| **HostFigLandfowl** | 16.3 | 1.03 | 0.728 | 0.58 | 0.578 | 0.591 | 0.583 |
| **HostFigOwls** | 118 | 1.61 | 39.3 | 8.19E-06 | 1.18 | 1.18 | 1.17 |
| **HostFigPerching Birds** | 47.6 | 0.015 | 0.00619 | 1.08 | 1.18 | 1.2 | 1.2 |
| **HostFigShorebirds** | 0.0109 | 1.14 | 32 | 1.84E-05 | 31.9 | 31.9 | 31.9 |
| **HostFigWaterfowl** | 16.3 | 1.07 | 0.73 | 0.441 | 0.613 | 0.624 | 0.617 |
| **VirusGenotypeB1.1** | 7.29E-07 | 0.833 | 0.917 | 1.03 | 0.353 | 0.385 | 0.373 |
| **VirusGenotypeB1.2** | 0.941 | 0.88 | 0.911 | 1.28E-07 | 0.396 | 0.465 | 0.396 |
| **VirusGenotypeB2.1** | 0.979 | 1.07 | 0.806 | 72.6 | 0.69 | 0.708 | 0.696 |
| **VirusGenotypeB3.13** | 1.12 | 1.22 | 0.84 | 1.3 | 0.746 | 0.764 | 0.744 |
| **VirusGenotypeB3.2** | 9.52E-08 | 0.979 | 2.41E-06 | 2.96E-06 | 0.415 | 0.396 | 0.448 |
| **VirusGenotypeC2.1** | 0.001 | 1.45 | 8.19E-06 | 6.13E-05 | 1.15 | 1.16 | 1.15 |
| **VirusGenotypeD1.1** | 0.735 | 0.914 | 0.63 | 0.828 | 0.552 | 0.568 | 0.551 |
| **VirusGenotypeD1.3** | 0.603 | 14.1 | 59.7 | 0.408 | 14.1 | 14.1 | 14.1 |

### Model 4: Multinomial (VGAM), Breakpoint Motifs

This multinomial model fits base identity (A/C/G/U) as a product of position relative to breakpoint (pos), as well as ‘site’ (5’ vs 3’ junction), segment (PA, PB1 & PB2), Virus Genotype (D1.1, D1.3 & B3.13) and host group (‘group’). Each variable has both a unique effect (impact on overall base composition) and an interaction with pos (impact on motif). The model is specified in R as:

```
VGAM::vglm(base ~ pos+
                    pos:site+
                    pos:Segment+
                    pos:VirusGenotype+
                    pos:group+
```

```
                    Segment+
                    site+
                    VirusGenotype+
                    group,
             family=multinomial(refLevel="A"),
             weights = count,
             data = motif_long)
```

#### Analysis of Deviance Table (Type II tests)

| | Df | Chisq | Pr(>Chisq) | Reference level |
|---|---|---|---|---|
| **pos** | 57 | 304280.435 | 0 | -1 (1 base upstream of the break in the positive sense antigenome) |
| **Segment** | 6 | 183775.193 | 0 | PA |
| **site** | 3 | 122330.326 | 0 | 3p (3 prime site in positive sense antigenome) |
| **VirusGenotype** | 6 | 1899.56828 | 0 | B3.13 |
| **group** | 33 | 5795.45079 | 0 | Cats |
| **pos:site** | 57 | 48981.7179 | 0 | |
| **pos:Segment** | 114 | 79898.0314 | 0 | |
| **pos:VirusGenotype** | 114 | 5621.44852 | 0 | |
| **pos:group** | 627 | 141657.101 | 0 | |

#### Model Coefficients

Full model coefficients table available in SupplementaryData_H5N1_DelVGs.xlsx
All coefficients give the log-odds of C, G & U relative to A (the reference level).
Reference levels for each individual effect are given in the table above.

### Model 5A-D: Binomial, Breakpoint Motifs

Figure 3C shows results from binomial models for the probability of observing each RNA base as explained by position (interacting with 5’ vs 3’, Polymerase Segment, Virus Genotype and host group) and independent effects of 5’ vs 3’, Polymerase Segment, Virus Genotype and host group. Models are fitted in R as:

```
mod_A <- glm(cbind(count, total_events - count) ~
                    pos+
```

```
              pos:site+
              pos:Segment+
              pos:VirusGenotype+
              pos:group+
              Segment+
              site+
              VirusGenotype+
              group,
       family = binomial,
       data = motif_long%>%subset(base=="A"))
```

#### Analysis of Deviance Tables (Type II tests)

| Model 5A Base: A | LR Chisq | Df | Pr(>Chisq) |
| --- | --- | --- | --- |
| pos | 48407.44429 | 19 | 0 |
| Segment | 44506.93239 | 2 | 0 |
| site | 106181.5206 | 1 | 0 |
| VirusGenotype | 62.88665381 | 2 | 2.21E-14 |
| group | 3258.076681 | 11 | 0 |
| pos:site | 16450.2109 | 19 | 0 |
| pos:Segment | 20522.04432 | 38 | 0 |
| pos:VirusGenotype | 1944.062692 | 38 | 0 |
| pos:group | 47808.49428 | 209 | 0 |

| Model 5B Base: C | LR Chisq | Df | Pr(>Chisq) |
| --- | --- | --- | --- |
| pos | 149269.3686 | 19 | 0 |
| Segment | 50982.95226 | 2 | 0 |
| site | 199.0675635 | 1 | 3.34E-45 |
| VirusGenotype | 234.8407375 | 2 | 1.01E-51 |
| group | 1007.35968 | 11 | 5.00E-209 |
| pos:site | 7779.59295 | 19 | 0 |
| pos:Segment | 26827.51958 | 38 | 0 |
| pos:VirusGenotype | 1226.724742 | 38 | 1.01E-232 |
| pos:group | 32335.41397 | 209 | 0 |

| Model 5C Base: G | LR Chisq | Df | Pr(>Chisq) |
| --- | --- | --- | --- |

| | | | |
|---|---|---|---|
| pos | 48384.99455 | 19 | 0 |
| Segment | 55116.21475 | 2 | 0 |
| site | 17277.52506 | 1 | 0.00E+00 |
| VirusGenotype | 888.2289857 | 2 | 1.33E-193 |
| group | 4795.502836 | 11 | 0.00E+00 |
| pos:site | 21330.22077 | 19 | 0 |
| pos:Segment | 37834.78345 | 38 | 0 |
| pos:VirusGenotype | 1776.517795 | 38 | 0.00E+00 |
| pos:group | 95524.34872 | 209 | 0 |

| Model 5D Base: T/U | LR Chisq | Df | Pr(>Chisq) |
|---|---|---|---|
| pos | 185428.4586 | 19 | 0 |
| Segment | 93120.7728 | 2 | 0 |
| site | 51674.3783 | 1 | 0.00E+00 |
| VirusGenotype | 1247.174838 | 2 | 1.51E-271 |
| group | 351.3856619 | 11 | 1.23E-68 |
| pos:site | 19457.29842 | 19 | 0 |
| pos:Segment | 20161.53011 | 38 | 0 |
| pos:VirusGenotype | 2555.608963 | 38 | 0.00E+00 |
| pos:group | 30557.30417 | 209 | 0 |

### Diagnostic Plots: 5A

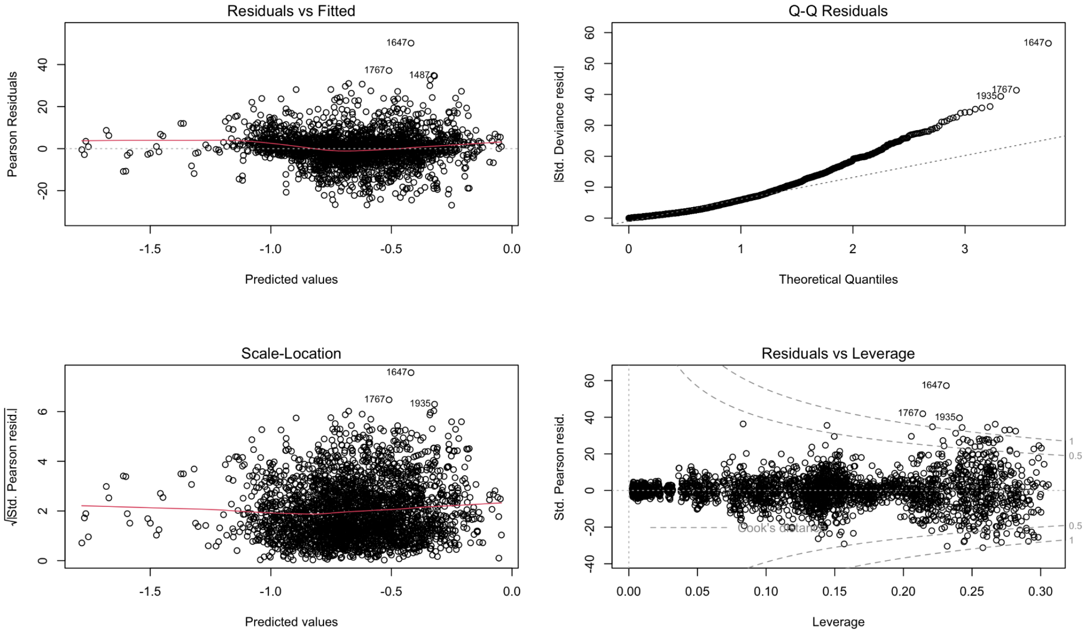

### Diagnostic Plots: 5B

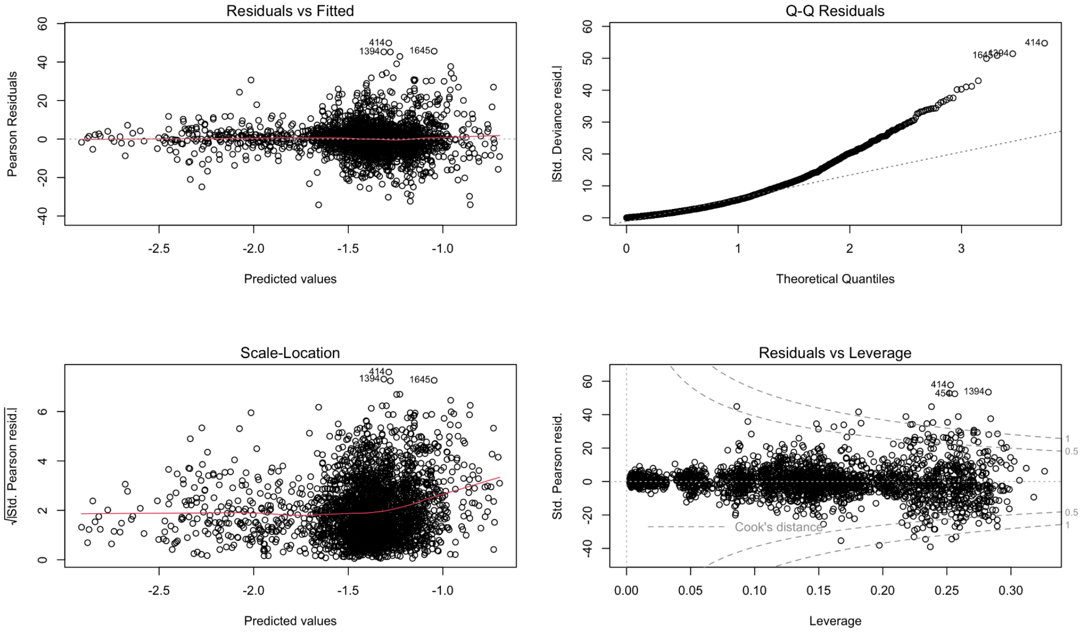


### Diagnostic Plots: 5C

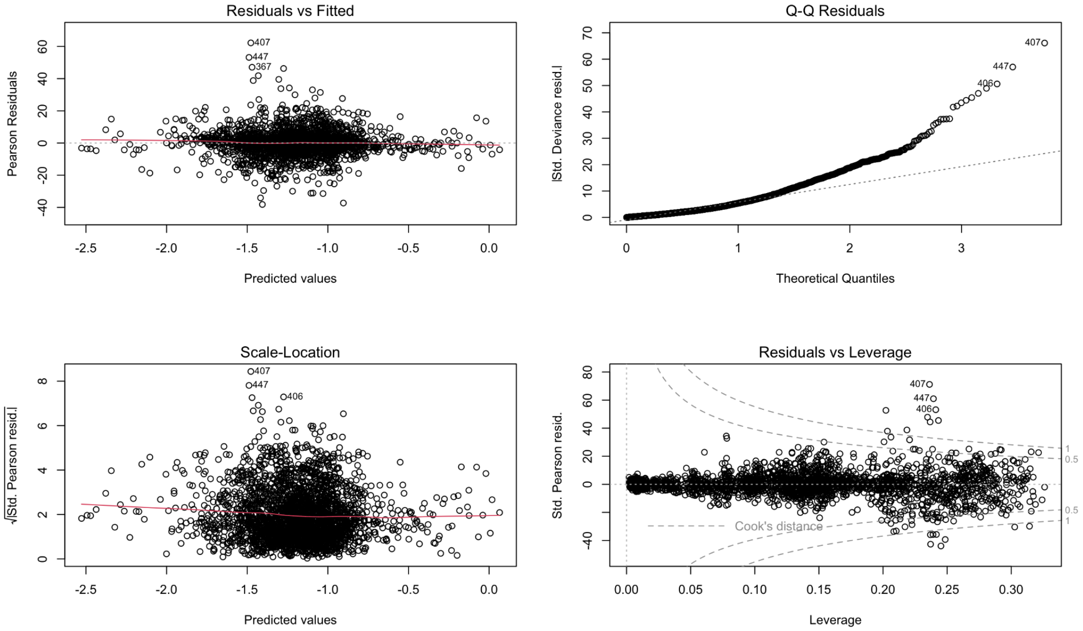

### Diagnostic Plots: 5D

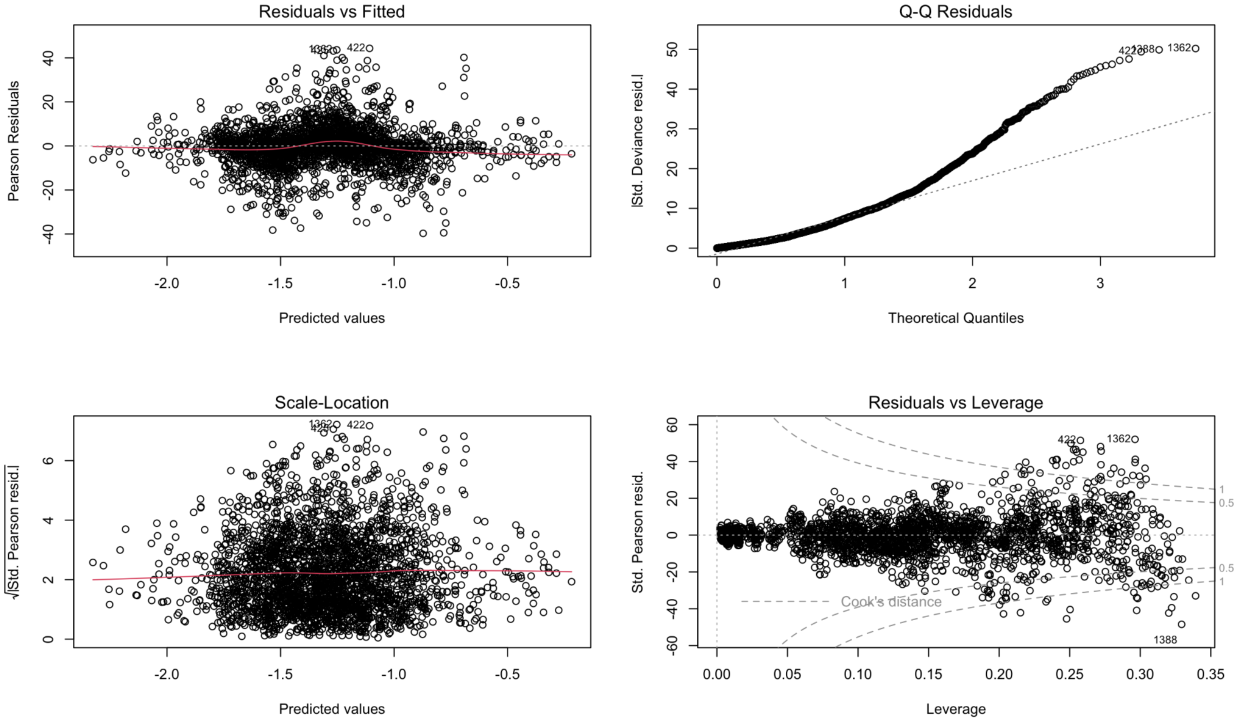
